# Tree planting loses much of its climate investment advantage over solar power in drylands

**DOI:** 10.64898/2026.12.29.777315

**Authors:** Hagar H. Hassan, Ahmed Hassona Hassan

## Abstract

Dryland countries face competing demands for ecosystem restoration and clean electricity. We compared the climate mitigation that equal investment could achieve over 30 years in 38 countries with land suited to rain-fed planting. On establishment and upkeep costs alone, trees outperform solar power in 35 or 36 countries, depending on growth estimates. Planting failure, stand losses, darker land surfaces, land opportunity costs and field-calibrated growth reduce this to 13 or 15, or 9 or 11 with official grid factors. Planting leads in 21 or 22 when land costs are excluded, and the ranking depends on whether solar power would have been built anyway. Median expected mitigation is similar for both options. Two countries favour planting under solar-favourable assumptions; none consistently favours solar under planting-favourable ones. Modelled country portfolios combining solar, wind and restoration deliver 16% more mitigation than historical public funding shares, supporting locally tailored investment over universal prescriptions.

## Main

Tree planting has become a preferred climate pledge in dry countries. The Great Green Wall aims to restore 100 million hectares across the Sahel,^1^ the Middle East Green Initiative 200 million hectares,^2^ and Pakistan has pledged ten billion trees.^3^ Forests are often presented as a large and cheap climate solution,^4,5^ and restoration maps include much of this land,^6^ although one such estimate was judged about five times too large^7^ and later ones are far lower.^8^ Yet forests are darker than the open land they replace. In drylands, about 70% of the carbon that new forests could store by 2100 may be needed just to balance this darkening,^9^ and in several dry biomes most of the land where trees could be restored would warm the climate on net.^10^ Green walls have a record of low tree establishment,^11^ and planting in open ecosystems can harm species and people there.^12,13^

The same countries have excellent sun, and solar costs have fallen fast.^14^ Per hectare, solar fields are reported to mitigate tens to a hundred times more than dryland forests.^15–17^ Costs and carbon of tree planting have been mapped across low- and middle-income countries,^18–20^ and restoration in the Sahel may return more than it costs when its other benefits are priced.^21^ A ministry or development bank needs a different comparison: what the same money achieves for the climate in either option, in a given country, once costs outside usual carbon accounting are counted. Older models of climate policy found forest carbon far cheaper than renewable power,^22^ but at old solar prices and without failure or darkening.^23^ Our search of two databases and the web (Supplementary Note 5) found no comparison for the same money in drylands.

Here we give each of 42 dryland countries the same USD 1 billion and ask what it achieves over 30 years when spent on solar power or on rain-fed planting of drylands (Fig. 1a). Both options pay for all that they need over that time, and the rules were written before these results were computed (Methods). We report four results: how the lead of planting changes as its costs are counted; what field sites, satellites and real projects say about growth and delivery; how far the answer depends on who pays, on what would have happened anyway and on time; and what plans by country would add. An online tool lets readers change the assumptions (Supplementary Figs. 5 and 6).

**Figure 1:**
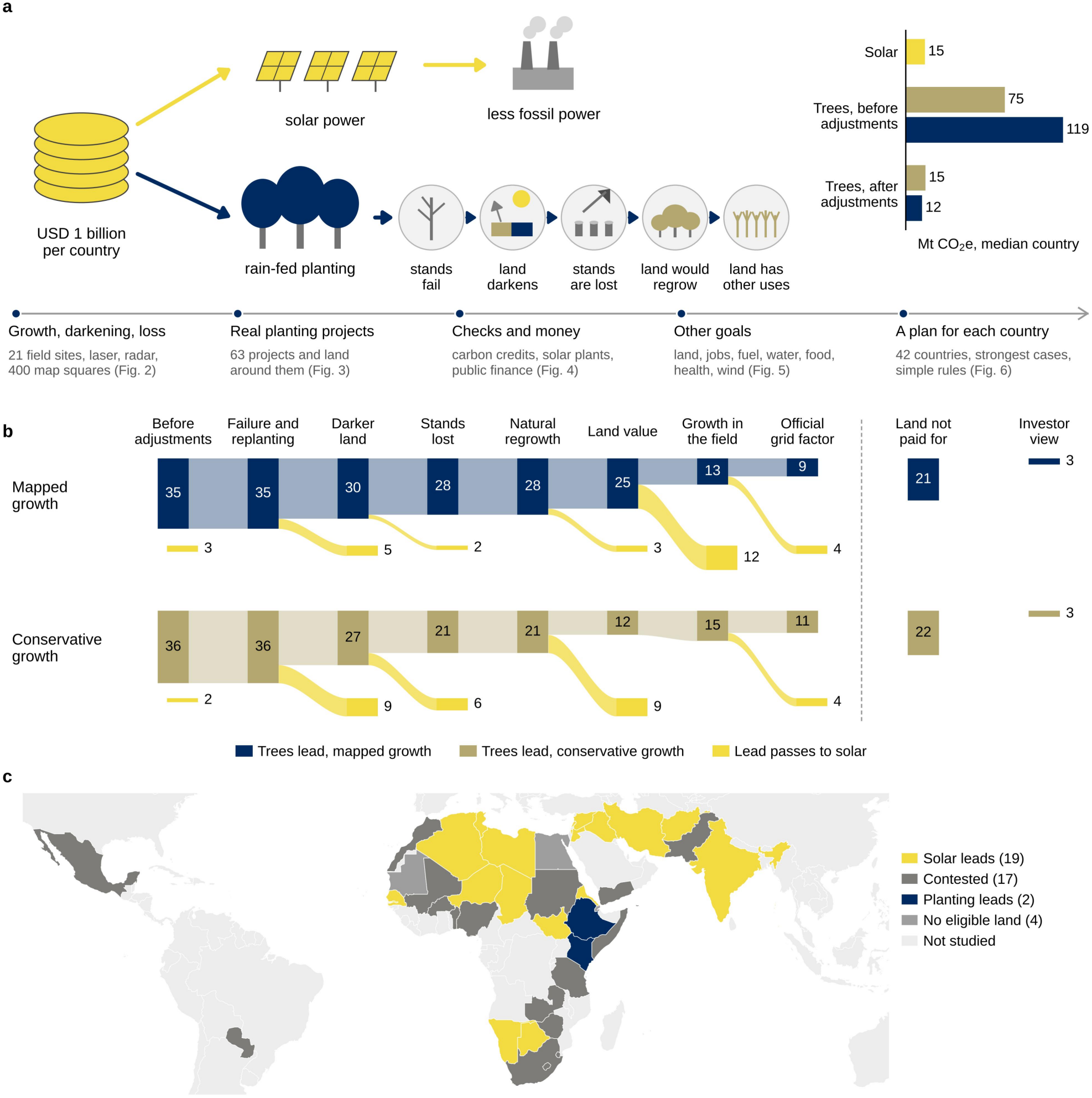
The lead of planting over solar shrinks as costs are counted. **a**, The comparison: USD 1 billion per country over 30 years, spent on solar power or on rain-fed planting, and the adjustments to planting that are made in turn. Bars, expected net climate benefit in the median of 38 countries, in CO_2_ equivalent (CO_2_e), which includes the warming by darker land; solar and trees after adjustments, reference case; blue, mapped growth; olive, conservative growth. The line at the bottom shows the steps of the study and where to find them. **b**, Number of the 38 countries in which planting leads (blue or olive) as adjustments are made from left to right, starting from establishment and upkeep costs alone; solar bears its own costs in every column. Yellow, net number of countries in which the lead passes to solar at each step. Growth in the field is the reference case; official grid factor, the same with the factors used by development banks and the United Nations. Right of the dashed line, two other views of cost: land not paid for by either option, and an investor who counts the income from electricity and timber at a discount rate of 5%. **c**, Countries grouped by the share of 144 combinations of choices in which one option leads: at least 90% for solar or for planting, contested otherwise. Country outlines are from Natural Earth and imply no judgement on the status of any territory.

## Results

### Counted in full, planting leads in a minority of countries

Of the 42 countries, 38 have dryland that is wet enough (at least 400 mm of rain a year), open, unprotected and naturally able to carry forest. The other four (Egypt, Mauritania, Djibouti and Cabo Verde) have none. Solar pays throughout for its plants, new inverters, taking down, the land under the panels and the darkening that panels cause, and its benefit falls as grids become cleaner. On establishment and upkeep costs alone, a dollar of planting stores more carbon than a dollar of solar avoids in 35 of these countries with mapped growth curves^18^ and in 36 with a more conservative set of curves fitted to plantation records^24,25^ (Fig. 1b). In the median country, USD 1 billion of planting would then store 119 or 75 Mt CO_2_, against 15 Mt avoided by solar.

No single cost overturns this. Applied alone, each leaves planting ahead in at least 27 countries. Added one after another, failed plantings, which are planted again, change little (35 or 36 countries); darker land leaves 30 (mapped) or 27 (conservative) and the loss of stands 28 or 21. Regrowth without planting changes nothing more, because it is rare: a median 1.1% of the open, plantable land would gain trees in 30 years. Counting the value of the land, meaning the income given up by not using it otherwise, leaves 25 or 12. When growth is adjusted to what planted stands in warm drylands have recorded, which lowers the mapped curves and slightly raises the conservative ones, planting leads in 13 or 15 countries. This is our reference case.

How much fossil power a solar plant replaces is the largest open question for power. The reference case uses the average emissions of each national grid. Development banks and the carbon market of the United Nations use official factors for wind and solar instead,^26,27^ which are higher in 27 of the 38 countries (median 1.2 times). With these, planting leads in 9 or 11 countries. We give both throughout.

Which costs matter most? Averaged over every order in which they can be added, darker land takes 9 or 14 countries from the lead of planting and the value of land 7 or 10. Growth in the field takes 7 with mapped growth and adds 2 with conservative growth. Cleaner grids and the making of solar plants give back 4 or 6 (Extended Data Fig. 1a).

These counts ask in how many of 1,000 random draws planting does more, a rule that we had fixed in advance. The typical draw gives planting 8 Mt CO_2_ e in the median country and solar 14 Mt. A few draws with strong growth give planting far more, so its expected value is 12 or 15 Mt, about the 15 Mt of solar, and by expected value planting leads in 16 or 22 countries (14 or 16 with official factors). A funder who weighs outcomes by their size would see the two options as close to even. Few countries are clear: planting leads in at least 90% of the draws in 5 or 1 countries and solar in 7 or 3.

Across 144 combinations of growth evidence, albedo, land value, power replaced and climate measure, planting leads in 1 to 24 countries (Extended Data Fig. 2). Solar leads in at least 90% of the combinations in 19 countries, which hold 61% of the people (24% without India); planting does so in Ethiopia and Kenya, and 17 countries remain contested (Fig. 1c).

### Field evidence and real projects decide how many countries remain

The kind of evidence that growth is held to explains 53% of the variation in the count over the 144 combinations, more than any other choice (Extended Data Fig. 2b). We therefore collected measurements of planted, rain-fed stands in warm drylands: plots of the largest plantation database, published studies, and ten trials of a series run in the 1980s and 1990s.^28^ Twenty-one sites in 13 countries qualify, nine of them in Africa. The median site held 0.70 times the biomass of the mapped curve (90% interval 0.42 to 0.92) and 1.08 times that of the conservative curve (0.64 to 1.34) (Fig. 2a). Research trials, mostly of local acacias, held about a third of what ordinary stands did relative to the same curves (0.31 times, 0.16 to 0.56).

**Figure 2:**
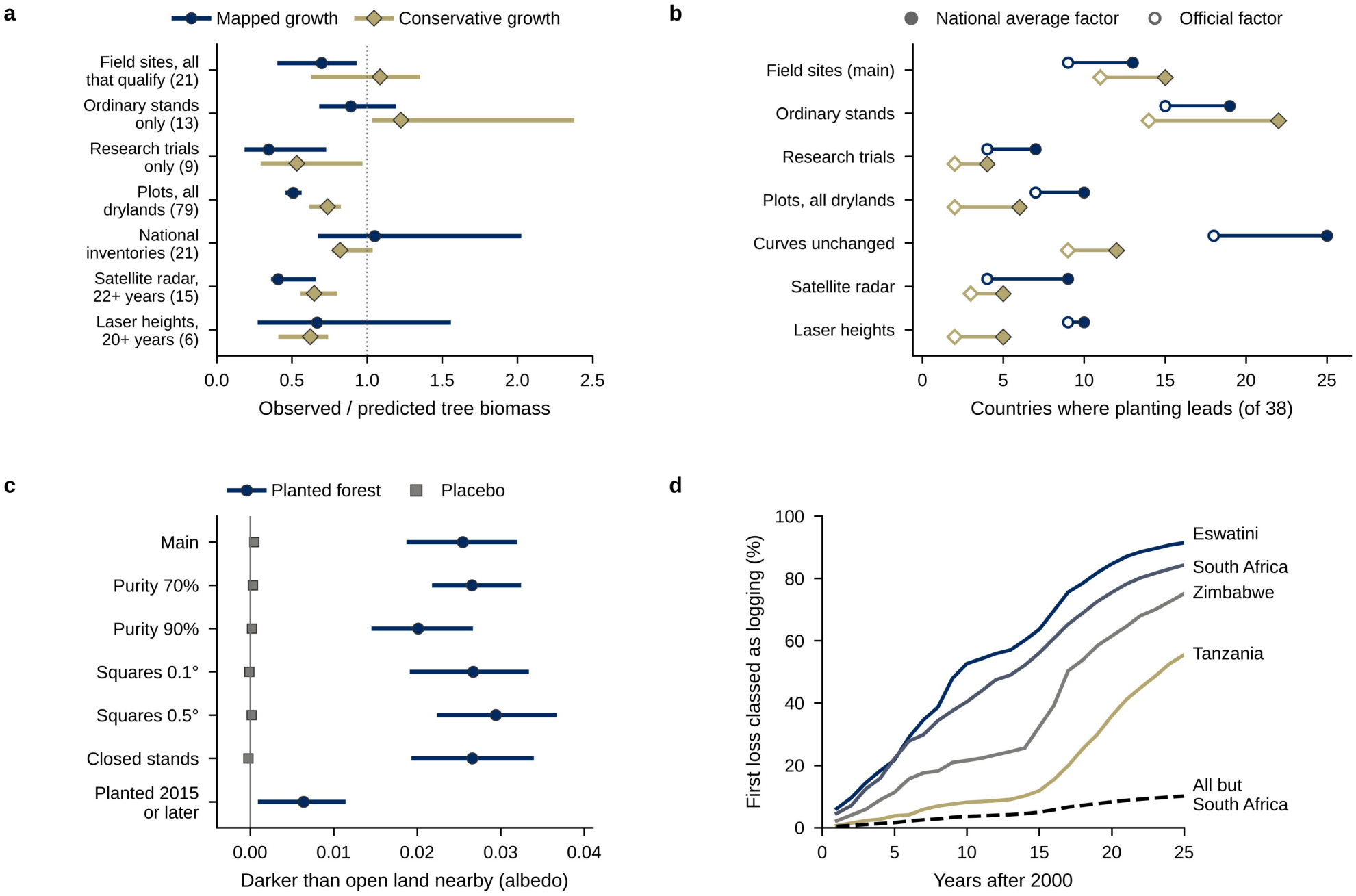
What is known about growth, darkening and loss. **a**, Observed tree biomass divided by the biomass predicted by the two sets of growth curves; points, medians; bars, 90% intervals from resampling sites, studies or countries; their number in brackets (one site has no value on the map of mapped growth); satellite radar and laser heights, stands at least 22 and 20 years old. One site near Lucknow holds both a trial and ordinary stands. **b**, Number of countries where planting leads under seven kinds of growth evidence, with the national average grid factor (filled) or the official factor (open); colours as in **a**. **c**, Difference in reflected sunlight between open land and planted forest within the same map squares, for the main case and five checks, and, at the bottom, for land without trees in 2000 that was planted in 2015 or later; bars, 90% intervals; squares, open land compared with open land. **d**, Share of planted forest standing in 2000 whose first loss was classed as logging; dashed line, all countries with data except South Africa.

The count follows the evidence (Fig. 2b). Ordinary stands alone leave planting ahead in 19 or 22 countries, research trials alone in 7 or 4, and satellite biomass of stands at least 22 years old in 9 or 5. Laser heights of planted stands at least 20 years old in six of our countries give 0.67 times the mapped curve (0.29 to 1.54) and 0.62 times the conservative one (0.42 to 0.73); planting would then lead in 10 or 5 countries. Across all sources, planting leads in 2 to 25 of 38 countries.

Darkening could be measured directly. In 400 map squares across 15 countries, 20 years of satellite records^29^ show that planted forest reflects less sunlight than open land nearby by 0.025 (0.019 to 0.032) (Fig. 2c); open land compared with open land gave no difference. The penalty for our land is equivalent to a median 138 t CO_2_ per hectare, between published estimates of about 120 t^10^ and 185 t.^9^ Carbon markets rarely count it.^30^ Stands are also cut. In satellite-derived first-loss and logging estimates,^31,32^ 75 to 91% of the planted forest standing in 2000 was logged within 25 years in Eswatini, South Africa and Zimbabwe, but only 10% across all countries with data once South Africa is left out (Fig. 2d).

Real projects were tested in the same way. We compared land inside the boundaries of 63 registered projects^33^ in 19 countries, started between 2001 and 2015, with similar land 2 to 30 km away that also had no trees before the start. By 2020, trees of 5 m covered 5 percentage points more of the land inside (median project, 90% interval 3 to 6) (Fig. 3a). This gain is uncertain: in the 22 projects that match their surroundings best it is 2 points (0.4 to 5), and where trees were already rising inside the later boundary before the start it is 26 points, against 0.6 where they were not (Fig. 3b). Carbon fell far short of the curves. The median project gained 13 or 17% of the expected carbon per hectare by laser (10 projects) and about 1% by satellite (60 projects); plots known to be planted gained more.^34,35^ This shows neither what was planted nor what was spent, so it is no proof of a poor financial result, and we do not use it in the reference case. If all land inside the boundaries had been paid for, a share as low as the laser suggests would leave planting ahead in 3 to 7 countries (Fig. 3c).

**Figure 3:**
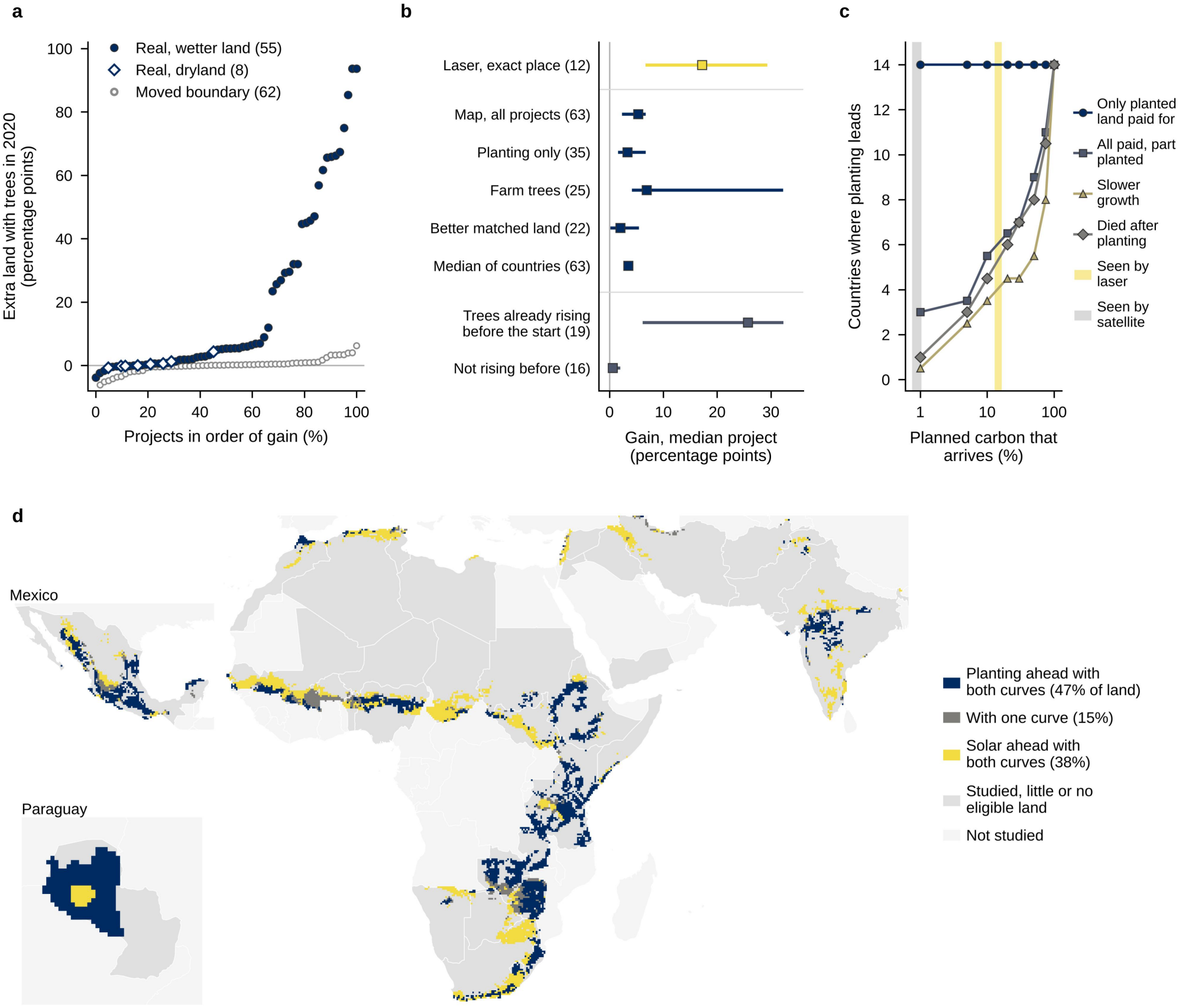
What real projects show, and where planting leads inside countries. **a**, Difference between land inside project boundaries and similar land nearby in the share that has trees of at least 5 m in 2020, among land without trees before the start; open circles, the same for boundaries moved by 12 km. **b**, The same for the median project under several checks, with the number of projects in brackets; bars, 90% intervals from resampling projects. Laser, footprints of 2019 and 2020 placed by their own position. Better matched land, no property differs by more than 0.5 standard deviations after weighting. Trees already rising, tree cover of 3 m inside had gained more than 1 point on its surroundings by the last map before the start. **c**, Number of the 38 countries in which planting leads if only part of the planned carbon arrives, in four simplified accounting cases, mean of both curves, with the cost of land counted; at 100% all four equal the reference case; bands, medians seen in **b**’s projects by laser (10 projects) and satellite (60). **d**, Option that does more per dollar on most of the eligible, forest-capable dryland in each square of 0.25°, from cells of 1 km; numbers, share of this land. Country outlines are from Natural Earth and imply no judgement on the status of any territory.

The answer also changes inside countries. On a 1 km grid, planting is ahead with both curves on 47% of the forest-capable land and with neither on 38% (Fig. 3d); the map is a screen and no advice for a site. Parts of the model could be compared with outside data. Twenty-four registered planting projects in five of our countries^36^ had been credited with a median of 7.2 t CO_2_ per hectare a year (middle half 4.1 to 10.5) by 2025; our model gives 7.9 t with mapped and 6.8 t with conservative growth for the same countries, before darkening and regrowth (Fig. 4a), although credits are not measured biomass and many have overstated real reductions.^37^ National solar output per unit of installed power is a median 0.93 times what we assume (24 countries; Fig. 4b). Of seven quantities with a published counterpart, six agree with ours and the carbon delivered inside projects differs (Extended Data Fig. 3 and Supplementary Table 17).

**Figure 4:**
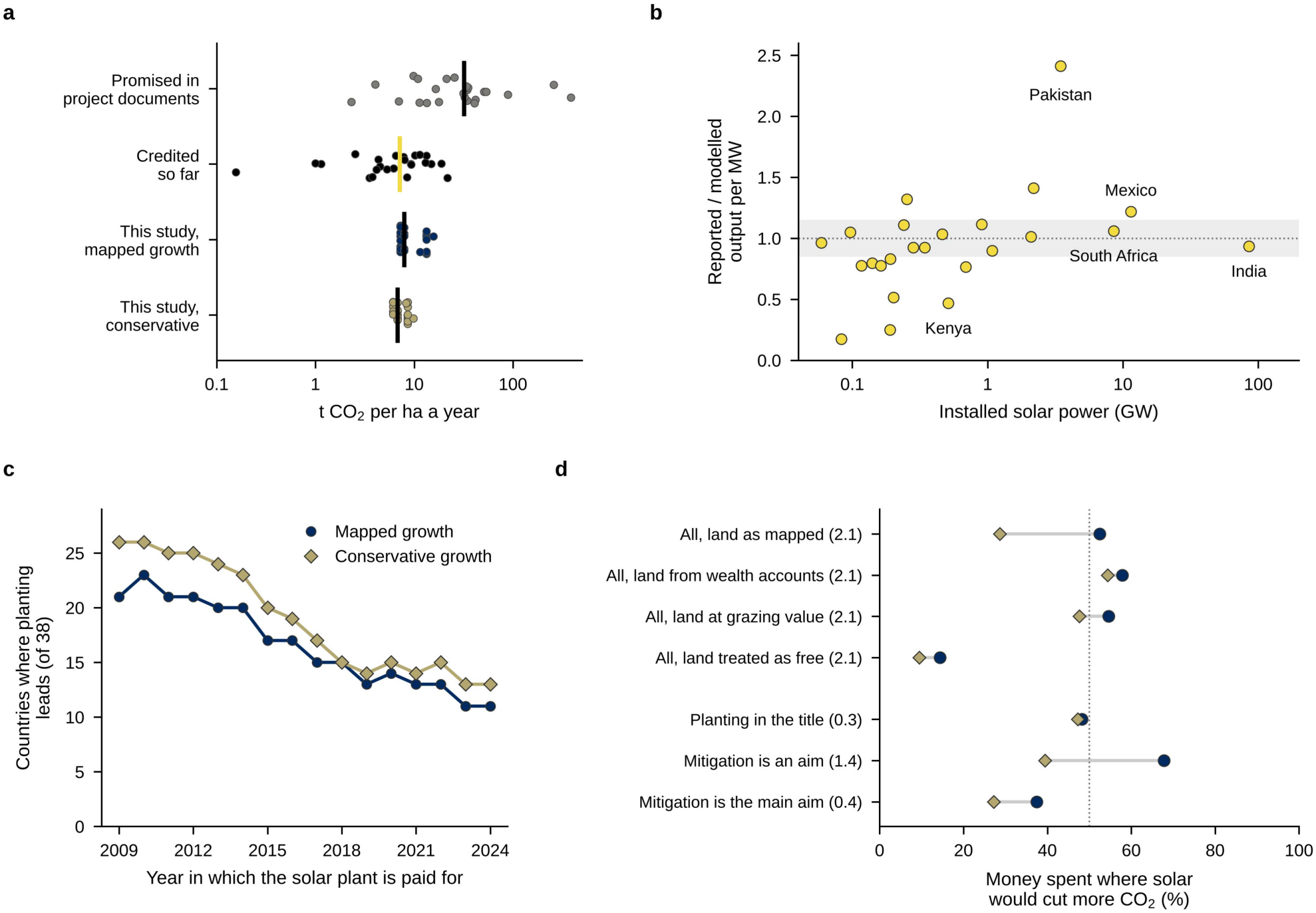
Checks against real projects, power plants and money. **a**, Carbon per hectare a year promised in the documents of 24 registered planting projects, credited so far, and expected by this study for the same countries as a mean over 30 years, after failure and loss and before darkening; points, projects; lines, medians. **b**, Reported solar output per unit of installed power divided by the output in our model, for 24 countries with at least 50 MW; grey band, the range that we had set as agreement for the median. **c**, Countries where planting leads when solar has the cost and the grid of the year shown, in the rougher count that covers all years. **d**, Share of planting and forestry money, 2009 to 2024, that went to countries where solar would have cut more emissions at the conditions of the year of commitment, for all money under four values of land and, with mapped land values, by purpose; amounts in USD billion; blue, mapped; olive, conservative growth; dotted line, half.

### Who pays, what is additional and time decide the rest

Land given up is a loss to society, but often not an expense of the programme. A donor who does not bear it would see planting lead in 21 or 22 countries (Fig. 1b), which hold 88 or 89% of the people. An investor who counts the income from electricity and timber, at a discount rate of 5%, would see it lead in 3. Discounting costs alone moves the count towards planting, because solar pays most of its costs at the start: planting leads in 14 or 18 countries at 5% and in 17 or 19 at 10%, or in 23 or 29 by expected value (Extended Data Fig. 1b).

All these counts assume that neither the trees nor the power plants would exist without the money. For power this is doubtful: at least 52% of the carbon credits for wind farms in India went to projects that would very likely have been built anyway.^38^ If only 48% of the solar power were additional and all of the planting, planting would lead in 20 or 23 countries (16 or 20 with official factors); if both were additional to the same degree, nothing would change. In the median country where solar leads, it keeps its lead as long as 10% (mapped) or 34% (conservative) of it is additional (Extended Data Fig. 1c). Public money can also draw in private money, about USD 0.37 per public dollar in low-income countries;^39^ counted in full, this would lower the count of planting to 10 or 7. We found no comparable estimate of additionality for dryland planting.

Time matters as well. By what one payment has stored or avoided at a given date, planting leads in 9 or 7 countries in 2030, 12 or 15 in 2050 and 16 or 9 in 2100, when the growth curves differ most (Extended Data Fig. 1d). Measured by how long CO_2_ is kept out of the air over 100 years, it leads in 16 or 11. With solar plants 25% dearer for grid works the count stays at 13 or 15, and with wind where it does better than solar it is 12 or 14.

We then built the strongest case for each side from the ends of measured or published ranges (Methods). In the case built for trees, planting leads in 31 or 38 countries; in the case built for power, in 2 (Extended Data Fig. 1b). These bounds are far apart, which is the main limit of this study. In the reference case, planting leads in countries with 25 or 27% of the people and 50 or 56% of the eligible land.

Past public money can be read against this. Between 2009 and 2024, governments and development banks committed USD 24.4 billion to solar power and USD 2.1 billion to planting and forestry in the 38 countries.^40,41^ Solar was then far more expensive. In a rougher count with the published solar cost^42,43^ and the grid of each year, planting would have led in 21 or 26 countries at the prices of 2009, which fits the older models,^22^ and in 11 or 13 at those of 2024 (Fig. 4c). With mapped land values, 52 or 29% of the planting and forestry money went to countries where solar would have cut more emissions at the time, and 14 or 9% if land is treated as free (Fig. 4d). These shares are model comparisons, not waste.

### Plans that hold both options do better than rules that pick one

Mitigation per dollar is one goal among several (Fig. 5). USD 1 billion supports a median 84,000 job-years in planting (90% interval 46,000 to 138,000) and 9,000 in solar (4,000 to 16,000), the latter based on a survey of plants in India.^44^ Where the net benefit is clear, a million tonnes takes a median 116 ha of solar fields or 18,000 or 24,000 ha of planted forest, and planting covers land on which about 80,000 people live. They are associated with potential plantation investment areas; this is no estimate of displacement. Half of the cost of planting is the value of land given up and 16% is wages (Extended Data Fig. 4a). Solar could save fuel worth a median 1.8% of the fuel import bill each year, and wind does better than solar in eight of the 38 countries. Where rain is too scarce, trees on treated water would, in our model, warm the climate on balance in 23 of 25 countries; in Egypt the same water could grow some 160,000 t of wheat a year.

**Figure 5:**
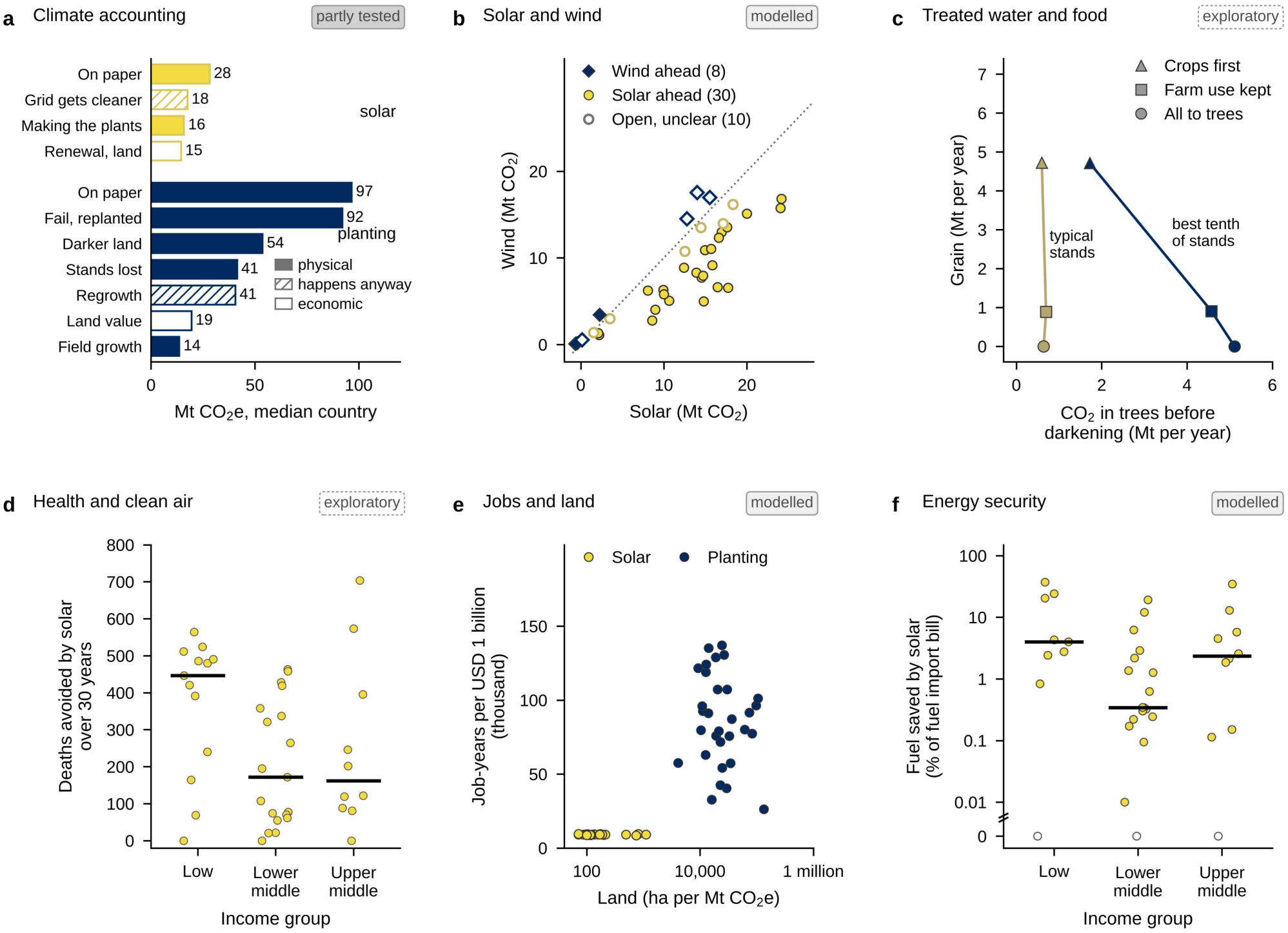
What the same money means for other goals. Results of USD 1 billion per country over 30 years unless stated. Labels: partly tested, main parts were compared with outside data; modelled, published inputs, result not tested; exploratory, a test failed or inputs lie outside the data. **a**, Greenhouse gas and climate accounting of solar and planting as costs are added from top to bottom, median of 38 countries (planting, mean of both curves); filled, physical effects; hatched, what would happen without the project; open, income given up. **b**, CO_2_ avoided by solar and by wind in 38 countries with data for both; open, neither leads in at least 90% of draws; dotted line, equal. **c**, Grain grown and gross carbon gain of trees from 30% of the treated wastewater of 37 countries under three rules of use, before darkening and other costs. **d**, Deaths from air pollution avoided by solar, from published deaths per unit of fossil power,^45^ by income group; transferred rates, no prediction. **e**, Land per million tonnes of CO_2_e and job-years; countries where planting has no clear net benefit have no value for planting. **f**, Fuel saved each year by solar as a share of the fuel import bill; open, no saving. Points, countries; black lines, medians.

Countries fall into four cases by rules set in advance (Fig. 6a and Extended Data Fig. 5). Two, Ethiopia and Paraguay, keep planting ahead even in the case built for power, although for Paraguay fewer than half of the 144 combinations agree. No country keeps power ahead in the case built for trees. In four (Morocco, Burkina Faso, Yemen and Benin) the two growth curves disagree, so growth should be measured first. Nine lean to restoration, among them Kenya, Tanzania, Sudan and Mexico, and 23 lean to power; in eight of these, such as India, Pakistan and South Africa, who pays for land decides.

**Figure 6:**
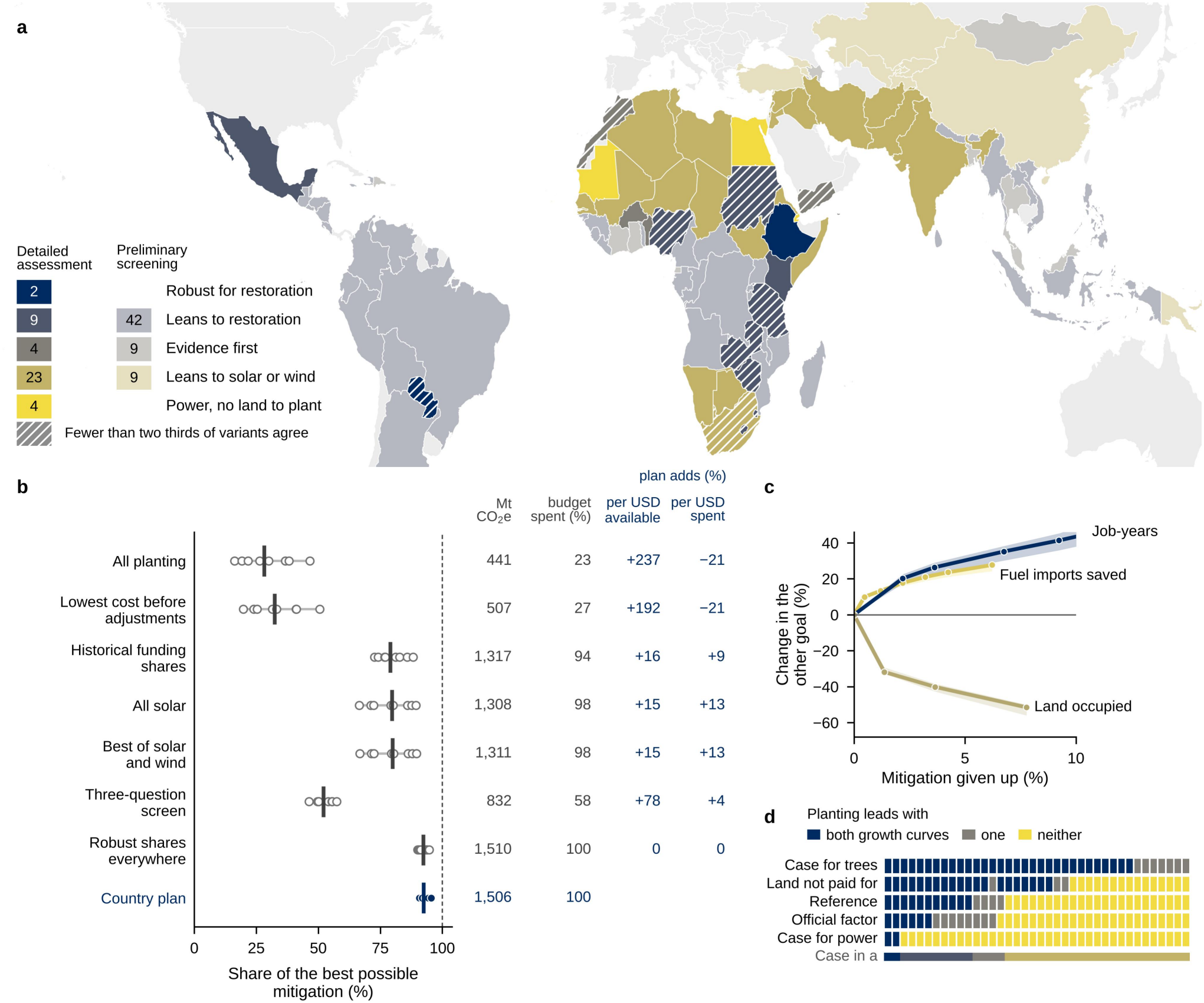
Country cases, plans and their trade-offs. **a**, Case of each of the 42 countries assessed in detail and, in paler colours, of 60 others by a preliminary screening with rougher inputs. Robust for restoration, planting leads with both growth curves and both grid factors in the reference case and with both curves in the case built for power; leans, the option that leads in the reference case; evidence first, the two growth curves disagree. Hatched, fewer than two thirds of the 144 combinations agree; no hatching does not mean strong agreement (90%). **b**, Mitigation by eight ways to spend 1% of GDP in 38 countries, as a share of the best plan with hindsight; points, eight versions of the evidence; black lines, medians. Every project is fixed without the version in which it is scored. Numbers, medians: mitigation over 30 years, share of the budget that is spent, and additional modelled mitigation by the country plan, per dollar available and per dollar spent. Lowest cost before adjustments, the option ranked first on establishment and upkeep costs alone; historical funding shares, official flows to tree projects and solar, 2009 to 2024; robust shares, money split in every country to limit the largest loss. **c**, Change in fuel imports saved, job-years and land occupied among plans that aim to keep a set share of the best mitigation, with projects fixed as in **b**; each goal is sought on its own; lines, medians; bands, ranges over the eight versions. **d**, Countries (columns, ordered by case) and five tests (rows): the case built for trees, land not paid for, the reference case, official grid factors and the case built for power. Blue, planting leads with both growth curves; grey, with one; yellow, with neither; the strip below gives the case in **a**. Country outlines are from Natural Earth and imply no judgement on the status of any territory.

To test plans by country, we gave each country 1% of its gross domestic product (GDP), USD 88 billion in all, fixed every project on seven of eight versions of the evidence and scored it on the eighth. The plan uses the best trees or the best power if one of them leads in all seven, and otherwise splits the money to limit the largest loss (Extended Data Figs. 6 and 7). It reaches a median 92% of the mitigation of the best plan with hindsight (Fig. 6b). For the same budget this is 16% (5 to 27%) more than historical funding shares and 15% (4 to 38%) more than the best mix of solar and wind; per dollar spent, the plan adds 9% and 13%. Splitting the money to limit losses in every country does as well (1,510 against 1,506 Mt CO_2_e). The gain thus comes from holding both options and spreading risk country by country, not from our exact rule. This tests a way of choosing inside our model, not what real programmes would deliver.

Other goals have a price (Fig. 6c and Supplementary Table 14). With 90% of the mitigation as the aim, the plans could occupy 52% less land at a loss of 8% of the mitigation, support 35% more job-years at a loss of 7%, or save 18% more fuel at a loss of 2%, though not all at once. Fixed shares are a blunt tool: keeping a quarter of the money for trees would lower mitigation by 12% and raise job-years by 12%, and keeping half by 34% and 18%, because good land runs out.

Where should evidence come first? With all inputs drawn together, measuring tree growth is worth most in 25 of the 38 countries, and in seven no single measurement would change the choice (Supplementary Table 19); Fig. 6d sets the five main tests side by side for every country. Knowing every input would add a median 1.4 Mt CO_2_e per USD billion, little beside the 18 Mt that the median country loses by choosing the wrong option. The first money would achieve most on the best land of Tanzania, Burkina Faso and Ethiopia, and a fund of USD 10 billion placed by mitigation per dollar would reach a median 274 Mt; keeping half of it for low-income countries would cost a median 8% (Supplementary Fig. 8). A preliminary screen of three questions for 95 countries, whose rougher inputs missed the agreement that we had required, is given in Extended Data Fig. 8.

## Discussion

Held to the same accounting, the ranking of trees and solar appears to depend less on the technologies than on which costs are counted, which growth is believed, who pays for land, what would have happened anyway and how outcomes are weighed. This may help to reconcile work on tree potential, which counts gross uptake,^5,6^ with work on solar fields, which compares hectares.^15–17^ Our basic numbers are close to theirs (Supplementary Table 15); the ranking changes because all of this is counted for the same money.

For a ministry or development bank, five steps follow (Extended Data Fig. 5a). First, name the aim: cutting emissions, food, shade, nature or access to power. Second, keep only what can work, given rain, land and its users, water and the grid. Third, compare the net benefit per dollar, with and without the cost of land and with both grid factors. Fourth, measure what could change the answer before paying, which is tree growth in most countries. Fifth, pay by results and revise. In northern India, decades of planting had not, on average, increased canopy cover,^46^ and in Senegal only one of 36 planted parcels had greened more than expected.^47^ This suggests paying for trees that stand, not for hectares planned, and asking of every power project what would have been built anyway.^38^

Our measure is climate mitigation per dollar only. Both options are held to the same comparative life-cycle greenhouse gas and climate accounting, which is no full environmental assessment. Restoration in the Sahel can be worthwhile for the food, fodder, wood and soil that it provides,^21^ and the 1.5 °C goal may be out of reach without land.^48^ A programme can be good development and still be a costly way to cut emissions. Programmes that do not pay for land are not cheaper; they move the cost to those who use it now and may have little say.^13^

Several limits matter. First, the result is not robust to every reasonable choice. No country favours power in the case built for trees, only two favour restoration in the case built for power, and by expected value or with discounted costs planting leads in about half of the countries or more. Shares of draws describe our ranges and are no probabilities of real outcomes. Second, the comparison per dollar and the plans are results of a model at country scale; we found too few completed projects with both spending and measured results to compare options per dollar (Supplementary Note 3). Third, the fall in displaced emissions is assumed, and it did not predict the changes of single countries over time (Methods): if grids are clean by 2050, planting leads in 18 or 22 countries; if they stay as they are, in 10 or 9. Fourth, we do not count that new forests can weaken wind power,^49^ effects of forests on clouds^50^ or on air chemistry.^51^ Land values are modelled, tenure is not considered, and regrowth maps miss scattered trees, which are common in drylands.^52^ Biodiversity enters only through the choice of land. The analysis does not question protecting existing forests.

Whether trees or solar are the better climate investment appears to have no single answer. What our results suggest is narrower. The large lead of planting in gross carbon does not survive full accounting, so planting dry land for carbon needs evidence, country by country, that stands survive and grow well enough, on land that is not needed more for something else, to do more per dollar than clean power would do on that grid. Equally, a claim that power is the better buy needs evidence that the plants are additional. These conditions act together, which may be why plans that hold both options did as well in our tests as any rule that picks one.

## Methods

Ranges marked † are our own choices, made because no better source was found. All are listed in Supplementary Table 1 and varied over their range in every draw. The rules of the main tests, with question, reading and stopping rule, were written and fixed with a cryptographic hash before their results were computed. They were not registered with a third party; they are archived with the data, together with a log of every deviation and addition (Supplementary Note 1). Further results behind the main text are in Supplementary Note 3. The effect of each cost alone, the shares of the variation, the screening test and the 12% discount rate had no rule set in advance.

### Countries, money and draws

We study the 42 low- and middle-income countries with a national aridity index below 0.65.^53^ In the country comparison each receives USD 1 billion for 30 years. Costs are not discounted in the reference case; 5% and 10% a year are tested. All uncertain inputs are drawn 1,000 times; amounts of CO_2_ are means over the draws unless medians are named, an option leads if it does better in more than half of the draws, and the share of draws is given for every country in Extended Data Fig. 9a. This rule was fixed in advance; the count by expected value is given beside it for every case (Supplementary Table 18). Plans are chosen on the even draws and scored on the odd ones. In the Methods and the Supplementary Information, "reference case" means both options under equal accounting with the national average grid factor (13 or 15 countries), from which the sensitivity tests, the 144 combinations and the country plans start. Results by country are in Supplementary Table 4.

### Reference accounting

Its rules were written and hashed before these results were computed (stage 16), but after the counts of earlier, simpler accounting were known; later changes and additions are logged. Both options pay for all that they need over 30 years. Solar pays USD 30,000 to 60,000 per MW† for one set of new inverters; 0 to USD 105,000 per MW for taking the plant down, net of scrap, where the upper end is the dearest and the lower end below the mean of 24 plans in the United States;^54^ and the mapped land value for 1.8 to 2.9 ha under each MW. Its panels lower the reflected sunlight by 0.016 (standard deviation 0.009), as measured around 116 solar farms.^55^ The emissions of inverters, upkeep and dismantling are already part of published life-cycle values^56^ and are not added again. For planting, whole stands that fail are planted once more in year 3 at full cost, and 10 to 20% of seedlings are replaced†. Stands are lost at the larger of the climate-driven rate and the rate observed nearby, so that the same loss is not counted twice. Wind plants last 25 years, lose 0.5% of output a year and use 1 ha per MW. Without the costs that solar bears, planting would lead in 11 or 14 countries; with the stronger darkening by panels that we had assumed before, in 14 or 16; without planting again, in 13 or 15; and if 17% of plantings failed, as among all seeded sites,^57^ in 12 or 15. Neither timber nor electricity is credited as income in the reference case. The donor view leaves out the value of land for both options. The investor view keeps it, credits electricity at USD 30 to 70 per MWh† and timber at USD 25 per m^3^†, and discounts at 5%. A plant has no value left after 30 years, whereas a stand may keep its carbon; the comparison in 2050 and 2100 shows what this means. Its derivation, and the earlier accounting that it replaces, are in Supplementary Note 6.

### Official grid factors

Beside the national average, every count is repeated with an official factor for wind and solar: the standardized baseline of the United Nations carbon market where one exists (16 countries, in the Southern African and West African power pools, Kenya, Sudan and India),^27^ and elsewhere the default factor of the development banks for intermittent power.^26^ Official factors fall to nearly zero by 2060 or 2070 like the national averages. They are higher than the national average in 27 of the 38 countries (median 1.2 times; Kenya, 0.41 against 0.10 t CO_2_ per MWh). Kept constant for 30 years, they leave planting ahead in 6 or 4 countries, and the national averages kept constant in 10 or 9. With the default of the banks everywhere, the count is 11. No factor was tuned.

### Additionality and private money

The share of each option that would not have happened without the money was set to 25, 48, 50, 75 and 100%, in all pairs. The only measured anchor is wind power in India;^38^ we found none for dryland planting, so these are tests and no part of the reference case. With 75% of the solar power additional, planting leads in 15 or 17 countries, and with 25% in 23 or 27. Private money drawn in by public money was set to USD 0.37 per public dollar in low-income countries and 1.06 elsewhere.^39^

### Contribution of each factor

Eight factors were switched on in every possible order: failure with planting again, darkening by forest, loss of stands, regrowth without planting, the value of land, growth in the field, cleaner grids with the making of solar plants, and the other costs of solar. The contribution of a factor is the mean change in the count when it is added (its Shapley value). The count starts at 33 or 34 countries with neither option adjusted.

### Value of evidence

In 300 joint draws per country, with the cost of finance drawn between 0 and 10% and the rule for loss drawn as well, we computed how much more mitigation a funder would expect who learned one group of inputs (tree growth, value of land, power replaced, cost of finance, or darkening and loss) before choosing between planting and solar. In these draws planting has the higher expected value in 20 of the 38 countries.

### Later dates

One payment in 2026 was followed to 2030, 2050 and 2100, without a second solar plant and with stands kept but no longer paid for after 30 years. A programme that spends the same USD 1 billion until 2100, with solar rebuilt every 30 years and upkeep and land of trees paid throughout, gives 10 or 8, 13 or 18 and 17 or 11 countries at the three dates. Counting CO_2_ kept out of the air until the date gives 17 or 15 in 2100 for one payment and 18 or 17 for the programme. With official grid factors, one payment gives 6 or 4, 9 or 12 and 15 or 4.

### Eligible land

Land was counted on a 1 km grid from a 100 m land-cover map for 2019.^58^ It is eligible if it is dryland (aridity index of 0.65 or less)^53^ with at least 400 mm of rain a year, has shrub or herbaceous cover, no legal protection^59^ and signs of human use (human footprint of 4 or more^60^), and lies outside cropland, settlements, wetlands, existing forest, and desert and mountain grassland biomes.^61^ Planting and assisted forest regeneration are offered only where the land can naturally carry forest^62^ (11 million ha after all exclusions), woodland and savanna recovery^63^ on other eligible land. We used the map of forest potential before its authors removed land where darkening outweighs carbon, so that this effect is counted once. At most 30% of eligible land can be used†. In the plans, land is divided into zones of similar cost, carbon, albedo and risk, and the best zones are used first; the country comparison uses the mean of all eligible land. The limit of 400 mm is an assumption that two tests did not support, but the count hardly depends on it: tested before solar bore its own costs, with 10 or 11 countries at 400 mm, limits from 250 to 600 mm gave 10 to 12 countries with mapped and 10 to 13 with conservative growth (Supplementary Note 3). Without the aridity limit, 32% of the forest-capable land would lie outside drylands.

### Tree growth

The mapped curves are published Chapman and Richards curves for plantations and natural regrowth.^18,64^ The conservative curves were fitted to 4,653 plantation records,^24,25^ with the final size of a stand predicted from aridity and species group. Both include roots (factor 1.25). For the main evidence we collected planted stands that were not irrigated after the first two years, with an aridity index of 0.2 to 0.65 and within 35° of the equator: plots aged 15 to 40 years from the plantation records, and stands aged about 5 to 40 years from published studies and from the reports of the arid zone trials,^28^ found with at most 12 further searches. Each value is above-ground dry mass per hectare with dead trees counted as zero and all seed sources of a trial averaged; numbers in the main sample were read twice from the source. Stands whose source does not mention irrigation were kept as rain-fed. The curves were evaluated at the place, age and tree group of each stand. The median ratio of all stands within 20 km is one site; the median over sites multiplies each curve, upwards or downwards, and sites are resampled once per draw. Thirteen of the 21 sites hold only stands that are independent of both sets of curves, seven hold only stands from the records to which the conservative curves were fitted, and one near Lucknow holds both, so that 14 sites enter the independent test and eight the test with records alone. Stands with an index below 0.2 (0.16 times the mapped curve, five sites) and irrigated stands are reported apart. When any one country is left out of the sample, the counts stay at 10 to 13 with mapped and 13 to 16 with conservative growth; with only the 14 sites that are independent of both sets of curves they are 10 and 9. The other samples are all dryland plots (79 studies) and satellite biomass: for the latter we used planted pixels^65^ that had tree cover in 2000 and no loss until 2022,^31^ and biomass for 2022.^66^ For the inventories, growing stock of planted forest^67^ was converted to biomass and compared at an assumed age of 15 years. The field sites are listed in Supplementary Table 6.

### Laser heights

We read 0.7 billion footprints of canopy height from the space laser GEDI in 2019 and 2020^68^ and kept those on squares of planted forest^65^ without loss,^31^ on dry land and away from edges. Planting years are mapped,^69^ but on our land only in South Africa, so the comparison across countries uses stands that already had tree cover in 2000 and sets them against the curves at 20 years, which can only make the ratio too high. Six countries have at least 100 footprints in 10 squares of 0.5°: Algeria, Morocco, Paraguay, South Africa, Tanzania and Tunisia. Height was turned into biomass by three routes, a published equation^70^ and field plots from Togo^71^ and Australia;^72^ the main value uses the median ratio, and the routes alone give 0.49 to 0.96 times the mapped and 0.42 to 0.88 times the conservative curve. In South Africa, with known planting years, the ratios are 0.93 and 0.84. By the rule set in advance, growth counts as supported if the laser median lies inside the 90% interval of the field sites. This holds for mapped growth; for conservative growth it lies just below the interval, though within a factor of two.

### Costs of planting

Whole plantings fail with a probability drawn from 262 seeded sites with an aridity index of 0.2 to 0.65,^57^ where failure means that no seeded species was alive at the last visit. Of the 45 failures (17%), 43 belong to one project in the United States that holds 189 of the sites, so sites are not independent. Each of the 43 projects therefore counts once, with the share of its sites that failed, which gives a mean of 5% (1 to 12%) with a flat prior. These sites were seeded and not planted; deaths within a stand, which can reach about half of the seedlings,^73^ are already part of the measured mass. With all sites taken as independent (14 to 21%) planting leads in 12 or 15 countries, and with the 20 to 50% that we had assumed before, from reported seedling survival,^73^ in 10 or 13. The low rate may flatter planting: we found fewer than the ten evaluated planting programmes in dry lands that we had required to replace it. Stands are lost at the larger of two rates: 0.46% a year from climate-driven disturbance^74^ and the rate of forest loss observed nearby between 2000 and 2022 (median 0.14% a year), because the observed rate may already hold climate-driven loss. With their sum instead, planting leads in 11 or 14 countries; with the observed rate alone, in 14 or 18, and if whole plantings also never fail, in 15 or 19. Planting costs and the income given up from other land uses are mapped.^18^ The mapped planting cost is a median 1.49 times (1.37 to 1.65) that of a cost model built on 239 projects,^75^ read by income per head, and within a factor of two in 34 of 36 countries; at the published level planting leads in 13 or 15 countries. An earlier map covers the tropics.^76^ The mapped income is the value of the best alternative use, mostly crops, spread over all land, and is a median 5.6 times the income from grazing animals per hectare of pasture; the lower land value is 30% of grazing output per hectare; with land at this value planting leads in 12 of 30, against 7 or 9 with the map. Upkeep is USD 30 to 150 per ha a year†. A programme pays its workers from the same money.

### Real planting projects

Boundaries come from a public database.^33^ We took tree-planting projects in low- and middle-income countries that began between 2001 and 2015, cover 10 to 100,000 ha and are not on mangroves, peat, grassland or cropland, and left out those whose boundary is more than twice the eligible area in the project database,^36^ where that is stated. Of 75 projects, three that plant jatropha, bamboo or coffee were kept apart, and 63 of the other 72 had enough open land. We drew up to 2,000 points inside each boundary and 6,000 points at 2 to 30 km outside all boundaries, and kept those without trees of 3 m at the last map before the start.^77^ The effect on tree cover, height and biomass in 2020 was estimated for each project with a doubly robust estimator: boosted trees predict the chance of lying inside a boundary (capped at 0.95) and the outcome without the project, from land cover before the start, trees nearby, aridity, rain, forest potential and location, each fitted on other blocks of 0.1° than those it is applied to. The same steps for boundaries moved by 12 km gave a median of 0.1 points (−0.1 to 0.3), inside the limit of 2 points set in advance. Nearest neighbour matching gave 4.9 instead of 5.3 points. Height was turned into biomass by the three routes used for laser heights.

### Tests of the project comparison

The rules of these tests were written after the result above was known, following an outside review of a draft. Balance: after weighting, the largest standardised difference between inside and around was a median 0.68, and above 0.25 in 58 projects; 18 projects had more than 20% of their points at the cap, and the median project had an effective 52 comparison points. The outcome model corrects part of this imbalance, and we cannot show how much. Without points whose chance lies above 0.9 the gain is 4.2 points (1.7 to 7.2); with tree cover before the start balanced to 0.25 (11 projects) it is 1.2 (−0.1 to 7.0); the median of country medians is 3.5; without any one country the gain stays at 3.1 to 5.7. Planting alone (35 projects) gives 3.3 (1.8 to 6.4) and farm groves, agroforestry, fruit, nut and rubber trees (25) 6.9 (4.4 to 32); three projects of assisted regeneration are listed apart. Before the start: on land without trees of 3 m in 2000, land inside had gained a median 0.5 points (0.0 to 2.5) on its surroundings by the last map before the start in the 42 projects that can be tested. This meets the limit of 1 point that we had set, but the mean is 5.8 points; the split shown in Fig. 3b was made after this was seen.

### Laser heights in projects

Footprints of 2019 and 2020^68^ count as inside if their centre lies at least 15 m within the boundary and as around if it lies at least 15 m outside every boundary, with land class read at the footprint; 12 projects have 30 footprints on each side (903 inside, 2,344 around), one of them dry. The sign agreed with the map in 9 of 12. Inside, the source holds fewer footprints per point than around (0.049 against 0.067), so its filter for uncertain or bare footprints may favour one side. An earlier draft tied footprints to points up to 160 m away and is superseded.

### Carbon that arrives

The delivered share is the extra biomass inside a boundary divided by what each curve gives at the same place and age, with the field factor, planting failure and the sum of both loss rates. For planting and farm tree projects its median is 13% (2 to 23) of mapped and 17% (3 to 39) of conservative growth by laser and 0.8% (0.3 to 3.0) and 1.0% (0.8 to 3.1) by satellite; in the six projects for which the database holds the area used to count credits, the satellite medians are 8 and 5%. The count was repeated draw by draw with this share under four readings: only planted land is paid for (nothing changes per dollar); all land is paid for and part is planted (carbon, darkening and fertiliser fall, cost does not); trees grow more slowly (carbon falls, darkening falls only once the canopy stays open, cost and fertiliser do not); stands die after planting (carbon and darkening fall, cost and fertiliser do not). The measured share is carbon beyond similar land, so it is applied to planned carbon beyond regrowth; all four readings then equal the reference case at 100%. At the laser medians planting leads in 13 or 15, 7 or 5, 5 or 3 and 6 or 5 countries; at the satellite medians in 13 or 15, 3, 1 or 0 and 1. What a project must reach in each country is in Supplementary Table 12, and what one fund reports about delivery in Supplementary Table 13.

### Strongest cases and country cases

Both were fixed in the same rules (stage 16). The case built for trees takes growth at the 95th percentile of the field evidence, land at half of its mapped value, 1% failure, the observed loss alone, soil carbon of 0.2 t C per ha a year, wood products where harvest does better than keeping the stand, darkening by forest times 0.76, the national average grid factor with clean grids by 2045 or 2050, solar plants 25% dearer and costs discounted at 10%. The case built for power takes growth at the 5th percentile, land at 1.7 times its mapped value, 17% failure, the sum of both loss terms, darkening times 1.28, the higher of the two grid factors with clean grids by 2080 or 2090, solar plants 15% cheaper and no discounting. Every value lies inside a published or measured range; the cases are designed and are no probabilities. A third case moves inputs against both options (growth times 0.7, more deaths of trees, 17% failure, solar output times 0.95, solar plants and planting 25% dearer, 10% discount) and leaves planting ahead in 10 or 6 countries. Robust restoration: planting leads with both curves and both grid factors in the reference case and with both curves in the case built for power. Robust power: the reverse, in the case built for trees. Evidence first: the two growth curves disagree with the national average factor. All other countries are conditional and lean to the option that leads in the reference case. Agreement over the 144 combinations is called strong from 90%, moderate from two thirds and weak below. Power is the better of solar and wind, named by the share of draws in which solar does better: solar from 90%, solar compared with wind from 50%, wind compared with solar from 10%, and wind below. Wind output is a national average with one correction factor, so site records come first. The least growth, delivery and grid emissions, the highest land value and the largest failure at which the answer changes were found by halving steps, one input at a time.

### Trees on treated or desalinated water

For dry land (less than 400 mm of rain) in the 27 countries where the data allow it, planting with treated wastewater or desalinated water was counted like rain-fed planting: carbon at year 30, failure, loss, darkening per hectare, fertiliser, and the cost and energy of water. Land is valued at USD 20 to 60 per ha a year†. Darkening follows the line that we measured in 400 squares, with the brightness and sunlight of the brighter half of each country’s land; brightness is held at the largest value in those squares (0.21), and with the full brightness of deserts the result is lower still (Extended Data Fig. 10e). The share of irrigation with the best median is used. Lebanon and Cabo Verde are left out because their map square is mostly sea. An earlier version gave 2.2 Mt for Egypt with a rougher penalty for darkening and is superseded. The wheat that the same water could grow uses the yield and water use of wheat in Egypt at an irrigation efficiency of 60%. Shade, cooling and other benefits of city trees were not valued.

### Test of the plans against simple policies

All policies use the options, limits and budgets of the main plans, without trees on treated water, and are chosen on seven versions of the evidence and the even draws, then scored on the eighth version and the odd draws. The plan puts all money into the best trees (planting and assisted regrowth) or the best power (solar and wind) if this kind leads in all seven versions, and uses robust shares elsewhere. The rule set in advance was that the plan counts as better than a policy only if it does better in at least seven of eight versions with and without India. In the first form of this test only the kind of option was fixed, and zones of land and technologies could adapt to the eighth version, for all policies alike. In the second form, added after review with its own rules (stage 13), the share of every single project is the one with the highest mean value over the seven versions, within limits that hold in all of them; it is cut in proportion where a limit is broken in the eighth. The text and Fig. 6b use this stricter form. In both forms the plan did better in all eight versions than every policy except robust shares in every country, which are 0.1% apart in the second form. Historical funding shares cover tree projects and solar only, because we have no record of wind money; if they may use the best option of each kind, the plan is still 13% ahead (5 to 29%). In the first form the gain over historical shares is 19% (8 to 29%), or 12% per dollar spent. Policies leave money unspent where it would save less than 1 t per USD 500: historical shares place 94%, all planting 23% and the plan nearly all. The versions share grids, costs and land, so their agreement overstates how well the plan would do in a new case.

### Other goals and borrowing

For each country we searched for the most job-years, the largest saving of fuel imports or the least land used among all plans that keep at least 70 to 100% of the value of the best plan, with every project fixed on seven versions of the evidence and scored on the eighth; plans chosen inside each version are in Supplementary Table 11. Job-years come from the sources below; wind has 0.19 times the job-years of solar per dollar, and assisted regrowth has the job-years per hectare of planting times a ratio from an earlier version (median 0.7), which is the weakest number here. Land left alone is reported as land, not as biodiversity. The best plan was also found again with one more condition at a time: less eligible land, or a least share of the money that is spent for power or for trees. No combined score was built. Cropland is not eligible, which protects crops but not grazing, groundwater or river flow. For loans, the first outlay is borrowed and paid back in equal payments over 20 years, running costs are paid as they come, and total payments are USD 1 billion. At 5, 10 and 15% planting leads in 14 or 16, 18 or 19, and 19 or 21 countries. If solar borrows at 12% and planting at 2%, it leads in 19 or 22; in the opposite case in 12 or 15.

### Three questions

A decision tree of depth 3 was fitted to the leading option of the wider count (mapped growth) from six quantities that can be looked up: mapped plantation carbon, darkening, grid emissions, land value, planting cost and the share of dry land. With 14 world regions left out in turn, its balanced accuracy is 0.80 (0.85 with two questions, which would do better; limit 0.8 set in advance); fitted to all countries it is 0.91. The cut points in Extended Data Fig. 8b are rounded. The screen that may decline to answer adds a logistic regression on plantation carbon and grid emissions, fitted in the same way. It answers only if the chance that trees lead is below 0.2 or above 0.8 and both models agree. We had set that it is useful if it answers in at least 60% of the countries and is right in at least 95% of these; it reached 54% and 98%, so the first limit was not met. Among its answers the two growth curves disagree in 14% of the countries, among the others in 18%. Wrong choices would cost 0.2% of the mitigation where it answers and 20% elsewhere, or 9% and 33% with conservative growth. The labels come from our model, so this tests the short cut and not nature.

### Land inside countries

Each 1 km cell of eligible, forest-capable land received its own carbon, planting cost, land value, darkening and risk of loss, with all other inputs as in the reference case. The map uses the mean of 1,000 draws of growth, cost and land value per cell in the averages, and every fourth draw (250) for the chance that an option leads. Averaged over cells, it names the leading option of the reference case in all 38 countries with both curves; this checks that the sum of the parts is consistent and is no independent validation. The 47, 15 and 38% are shares of 36.8 million ha of forest-capable land, before the limit of 30% on the land that can be used, which leaves the 11 million ha of the plans.

### Online tool

The tool is a single web page that runs the country comparison in the reader’s browser with 1,200 draws and sends no data. It covers 102 countries: the 38 of the reference case; 60 more of the wider comparison, with rougher inputs; and Egypt, Mauritania, Djibouti and Cabo Verde, for which it compares solar, wind and trees on treated water, because we found no eligible land that can carry forest there. In these four, USD 1 billion of solar would avoid a mean of 14 to 18 Mt CO_2_. Readers can change the growth evidence, the value of land, the emissions of the power replaced, the year of a clean grid, the share of plantings that fail, the part of the planned carbon that arrives, the reason why less arrives, and the cost of solar. It shows results with and without the cost of land and a plan for each country, with the share of the 144 combinations that agree and the place of wind; for the 60 further countries the plan is shorter. By the rule set in advance, the tool had to name the leading option of the reference case in at least 36 of 38 countries; it does so in all 38 with both curves, with and without the cost of land, after planting carbon was tuned by one factor per country and curve (0.9 to 1.1), and in the 60 further countries with mapped growth. It gives country averages for screening, counts only CO_2_ and the effect of darker land, and is no advice for a site (Supplementary Figs. 5 and 6 and Supplementary Note 3).

### Regrowth without planting

The carbon of natural regrowth^18,64^ is deducted for the share of land that would gain trees anyway. An earlier version assumed 0 to 50%. We now measured it at 20,000 random points per country on plantable land, whatever its cover today, and kept those that were unprotected and had no tree of 3 m or more, crop, water or building in 2000 (4,300 points or more in every country). The share with trees of 5 m (with and without planted forest^65^) or 3 m in 2020, on 30 m maps of tree height,^77^ was brought from 20 to 30 years. Uncertainty comes from resampling squares of 0.5°, and all regrowth is deducted as if it had begun in the first year, which favours solar.

The maps show 96% of forest planted between 2001 and 2010 and not lost, so closed stands are seen, but scattered trees may not be. In Tanzanian village land, 0.8% (0.2 to 2.0%) turned from open land to forest in 34 years;^78^ our maps give 0.7% (0.4 to 1.1%) in 30 years for the country’s dry land. The rule set in advance was that the measured share replaces the assumption whichever way the count moves; it raised the conservative count from 6 to 11 and left the mapped count at 10 when it was introduced. Satellite records of woody cover in general, which includes shrubs, show larger gains.^79^

### Other values of land

Pasture and cropland wealth for 2018 to 2020^80^ was turned into a yearly rent with an annuity of 4% over 100 years and divided by the area of pasture and cropland.^81^ The map agrees with pasture rent in the median (0.58 times, 29 countries, inside the limit of 0.5 to 2 set in advance), but the rank correlation is only 0.12. Published rents, mostly for cropland, lie in the same range: medians of about USD 20 to 43 per ha in Malawi and Zambia.^82^ With pasture rent, planting leads in 11 or 10 of 29 countries, against 10 or 11 of the same countries with the map. The map stays in the main case as the only source by place.

### Albedo

We compared snow-free albedo at 500 m^29^ between pixels that are at least 80% planted forest^65^ and pixels that are at least 80% shrub or grass, within squares of 0.25° that hold at least five of each. Months are weighted by sunlight. A line for the difference against the albedo of open land was fitted without one country and tested on it (median error 0.009). The surface change was converted to forcing with monthly sunlight and an atmospheric transmittance of 0.85, and to CO_2_ with 1.7 × 10^−15^ W m^−2^ per kg and an airborne share of 0.5, varied by 0.7 to 1.3†. New forests need case by case assessment.^83^ There is no agreed standard for this conversion, and results scale with the airborne share that is chosen;^84^ the range that we use corresponds to shares of 0.38 to 0.71. The 100-year measure avoids this choice, because it follows albedo as a forcing over time. The airborne share after 100 years is the convention of the published maps;^10^ in the impulse response that we use^85^ it is 0.52 for a pulse over 100 years and a mean of 0.67 for steady uptake over 30 years, so our penalty is about 20% above a 30-year value, which is slightly unfavourable to trees. The whole conversion was repeated in separate code from basic physics; the result was a median 0.97 times the penalty that we use (0.89 to 1.04 across countries). Solar fields darken land as well, by the measured value given above.

### Cutting and loss

First loss from 2001 to 2025^31^ on planted land^65^ was assigned to a cause with a 1 km map of drivers.^32^ The map of drivers is 87% accurate for Africa and counts plantation harvest as logging.^32^ Loss maps record one loss per pixel, miss thinning and coppicing, and do not observe the cause directly. In the timber case, stands are cut at 15 years, 40% of the wood becomes sawnwood and 20% panels†, the rest fuel, and wood sells for USD 25 per m^3^†.

### Climate limits

For 12 species planted in dry countries, we took the 2.5th to 97.5th percentile of yearly rain and of the temperature of the hottest and coldest months at recorded sites, one record per 0.5° square.^86^ Changes from 1995 to 2014 to 2051 to 2070 come from eight CMIP6 models^87^ under SSP2-4.5 and SSP5-8.5 and were added to present climate.^88^ In an earlier version, removing the land that leaves the limits changed the number of countries where planting leads by two at most. We tried to test the limits against the growth of stands planted outside them, but only eight sites lie on the hot or dry side, fewer than the 15 that we had required. A changing climate adds exposure: about 11% of the land that suits planting today (4 to 21% across eight climate models) would lie outside the limits of its best suited species by 2051 to 2070 under moderate warming, which is exposure and not predicted failure (Extended Data Fig. 9b).

### Solar, wind and displaced power

Solar costs USD 0.50 to 0.93 million per MW†^42^ plus upkeep, loses 0.5% of output a year and carries life-cycle emissions of 20 to 45 g CO_2_ per kWh†. Wind carries 3 to 45 g, most likely 11 g†; it loses 0.5% of output a year and lasts 25 years. Solar output per MW comes from monthly sunlight of NASA POWER, and wind output from a published reanalysis model.^89,90^ Reported wind output in 14 of our countries with at least 50 MW was a median 1.34 times (1.11 to 1.74) the output of our model, outside the limit of 0.85 to 1.15 that we had set, so modelled output was raised by this factor throughout. Corrections by region (medians of 1.38 to 1.41 in the three regions with at least two countries), by country, at either end of this interval or none at all leave the count with wind at 12 or 14 or within one country of it. Displaced emissions start at the average intensity of the national grid^91^ and fall linearly to nearly zero by 2060 or 2070, with equal weight; clean grids by 2045 or 2050, by 2080 or 2090, and a grid frozen at today’s intensity are tested. For nine countries with clean grids or large trade, a share of output up to the present volume of net trade displaces power abroad at assumed intensities of 0.10 to 0.72 t CO_2_ per MWh†. In 71 low- and middle-income countries since 2000, power emissions fell by 1.5 times the average intensity as solar and wind grew (90% interval 0.8 to 2.5, and 1.3 to 1.8 whichever country is left out; three-year changes, with changes in demand, hydropower and nuclear power held constant), so the average may understate the value of solar; for the dryland countries alone the data are too few to tell (Extended Data Fig. 10d). A second test, whether the assumed fall predicts the change in each country over time, was not passed: the slope is 0.59 (0.22 to 0.81) and the error is no smaller than without solar and wind; without the most extreme 2% of changes it is 0.74 and the error is slightly smaller.

### Literature search

The rules were set in advance (stage 15). Fourteen questions were searched in SciSpace, PubMed and the web in December 2026, with extra searches for 2024 to 2026 and for direct comparisons. Between two databases, the overlap suggests that 57% of the papers on planting and climate were found; for direct comparisons of trees with solar, wind or fossil fuel substitution, the last searches brought only old studies on wood fuel. Papers may therefore be missing on the wider topic. Quantities with a published counterpart were compared by a fixed rule: agree, inside the published range or within a factor of 1.5; in part, within 3. The comparison is in Supplementary Note 2, related work in Supplementary Note 4 and the search records in Supplementary Data 2.

### Climate measures

The main measure is the carbon avoided or still stored at year 30. The second follows every yearly flow of CO_2_ for 100 years with a published impulse response^85^ and compares the burden removed from the atmosphere, with albedo as a forcing while the canopy stands.

### Plans and budgets

Options are solar, wind, planting, assisted regeneration (forest, woodland and savanna) and trees on treated or desalinated water; farmer-managed regeneration on cropland is added as a test. The main budget is 1% of GDP at market exchange rates,^92^ in total USD 88 billion, of which India holds 42%, because the costs are in market dollars; GDP at purchasing power (USD 280 billion) is an alternative. The main plans charge a budget for all resources, including land that is given up; a second set leaves out the land, as a financial budget would; all solar then loses 17 to 41% and robust shares 2 to 6%. Programme solar and wind may supply up to 30% of electricity demand projected to year 10† from each country’s growth between 2010 and 2023, bounded to 1 to 8% a year†, less their present output; solar beyond this, up to 60%, costs 1.5 times as much per MW†, as an allowance for storage and grid works. Trees use at most 10 to 50% of treated wastewater†,^93^ and all limits hold with 97.5% probability each. Carbon dearer than USD 500 per tonne is not bought†. Robust shares are those that minimise the largest relative loss over the versions of the evidence, found by linear programming.^94^ We had set in advance that shares hold if they lose at most 10% in the worst version with at most four countries above 20%. They lose at most 9%, but up to 14 countries exceed 20%, so by this rule they weaken. For the fund in Extended Data Fig. 7b, the value of money in each country was computed at six budgets from 0.03 to 10 times the main one, and each further dollar was placed where it achieves most. For Supplementary Fig. 8, the best plan of each country was computed at 25 budgets from USD 10 million to USD 300 billion; money was placed on seven versions of the evidence and scored on the eighth. Plans, options and the use of further money by country are in Supplementary Tables 9, 10 and 16 and Supplementary Data 1.

### Value of measuring growth

In each country, all money goes to solar or to planting. The choice is made on the average of the eight versions of the evidence, or after learning which growth evidence and curve hold. The difference is the expected gain, with budgets of 1% of GDP. This calculation had no rule set in advance.

### Income

Electricity is valued at USD 30 to 70 per MWh† and timber at USD 25 per m^3^ or at the unit value of traded industrial roundwood and wood fuel^67^ (median of the last five years with data) less USD 20 to 40 per m^3^ for cutting and transport†. In the second case each programme can sell at most 20% of the present national use of each†, and the rest earns nothing; 10% and 50% change the count by one country at most. Income is discounted at 5% a year. Income is reported as a share of cost and as the subsidy that remains per tonne of CO_2_; it does not change the ranking of mitigation per dollar invested. An earlier rule, by which an option whose income exceeds its cost leads, was withdrawn. If only wood is credited, at the prices of traded timber, planting leads per dollar in 24 or 30 countries. At a discount rate of 12%, an average cost of capital used for Africa,^95^ it leads in 19 or 20 countries, because its upkeep and land costs come later.

### Soil carbon

Planted stands gain 0.1 to 0.5 t C per ha a year in soil for 30 years†. A global synthesis reports gains of 3.3 t C per ha in the top 30 cm when grassland becomes forest and 6.1 t when cropland does,^96^ or 0.11 to 0.20 t a year over 30 years, so our range is generous to trees.

### Checks against projects, plants and money

Promised removals, area, start and total credits of planting projects come from a published database of 139 projects;^36^ credits were divided by the eligible area and the years since the start. Solar output^91^ was divided by the mean of installed power at the start and end of each year,^97^ for years with at least 50 MW and growth below 50%. Public money comes from activity records of the OECD Creditor Reporting System.^40^ Solar covers its three purpose codes and any title that names solar power; planting covers forestry development (code 31220) and any title that names tree planting, reforestation, plantation forestry or the Great Green Wall in five languages, without crop trees such as oil palm, rubber or fruit. Solar money per country agrees in rank with an independent record of multilateral finance^41^ (correlation 0.83). For each year, solar costs follow the published world average installed cost of utility-scale plants,^42,43^ brought to 2024 dollars with the United States GDP deflator, and grids start from their intensity in that year.^91^ Tests use African costs at 1.58 times and Indian costs at 0.76 times the world average,^42^ planting costs 30% lower and higher, and land valued from the wealth accounts, at grazing value or as free. Aims are the climate markers that donors report, whose accuracy has been questioned.^98,99^ They describe what a project intends and not how much of its budget serves that aim; the source has no marker for biodiversity. Money is read as if it bought the average solar plant or planting of our model, with planting costs constant. If mitigation had been the only aim and the money free to move, giving it to the better option in each country could have added 45 or 46% more mitigation. Almost all of this would come from moving solar money to trees in countries where planting led at the time; moving planting money alone adds 3 or 1%. These are modelled possibilities, not observed losses, and forestry money has other aims too. Of USD 7.1 billion of planting and forestry money in the 95 countries since 2009, 24% went where solar would have done more at the time, and 15% if land is free. What was validated, and with what result, is in Supplementary Table 5; the public money is in Supplementary Table 8.

### Second calculation

The reference case was computed a second time with separate, shorter code written from a description of the rules and a table of inputs per country. It gives 12 or 15 countries with the national average factor and 9 or 10 with the official factor, against 13 or 15 and 9 or 11; at most 1 country differs in a count, within the limit of two that we had set, and the share of draws differs by a median 0.01 and at most 0.07. It was written by the same team after the main result was known, and one rule of the description, how the two loss rates combine, was made clear after a first comparison. It therefore tests the calculation, not the inputs, and is no blind replication.

### All low- and middle-income countries

For the 132 economies that the World Bank classes as low or middle income, land was mapped with the same exclusions but without the aridity limit. Growth was adjusted by climate: the field sites for drylands, and planted, rain-fed plots aged 15 to 40 years from the plantation records^24,25^ for wetter land within 35° of the equator (median ratio 1.08 to the mapped and 1.20 to the conservative curve) and for land beyond 35° (1.00 and 0.95). Land value, planting cost, mapped growth, loss, sunlight and grid emissions come from the same sources as in the reference case. Conservative growth, the albedo penalty, the carbon of regrowth, wages and solar output per MW were scaled with simple fits to the 38 countries. Each country has 10,000 draws. We had set in advance that the wider result would be reported as a finding only if it named the same leading option as the reference case in at least 34 of the 38 countries for each set of curves. It did not (33 of 37 with mapped and 29 with conservative growth), so the wider count, the screen fitted to it and the paler countries in Fig. 6a are a preliminary screening and no finding. With the exact inputs of the reference case the same formula agrees in 37 and 38 of 38 countries, so the gap comes from the scaled inputs. Regrowth was measured at random points in the same way (median 2.0%). The machine learning test used logistic regression and boosted trees with 14 world regions left out in turn, and a balanced accuracy of 0.8 as the limit for passing; results for all inputs and models are in the data package. All countries are listed in Supplementary Table 7.

### Shares of the variation and the screening test

The 144 combinations cross two kinds of growth evidence (field sites and satellite), two curves, three albedo levels, two land values, three descriptions of the power replaced (national average, adjusted for trade, official factor) and two climate measures. The share of each choice is its main effect on the variance of the count: 53% for the growth evidence, 8% for the curve, 15% for albedo and 7% for the power replaced. The screening threshold was fitted without one country at a time and tested on it. Counts for every test are in Supplementary Table 3.

### People and work

People on eligible land were counted from a 1 km population map;^100^ the median changes little at 5 or 10 km. Income rank uses a map of GDP per head at 0.5°.^101^ A map of household living conditions in Africa from satellite images^102^ covers 20 of our countries; it puts 17 of them on the same side of their national average (rank correlation 0.78). Solar takes 3.45 job-years per MW to build, from a survey of plants in India,^44^ and up to 0.5 jobs per MW in operation, so 3.45 to 18 job-years per MW over 30 years†, without a regional multiplier; earlier factors from a global model^103^ were several times higher. Wind keeps its ratio to solar. Planting takes 30 to 120 person-days per ha to establish^104,105^† and 1 to 5 days a year afterwards†.

### Wider goals

Fuel savings, food from treated wastewater,^93^ desalinated irrigation^106,107^ and health were analysed as secondary questions and do not enter the main comparison. Deaths avoided are the power that solar displaces, times the fossil share of generation in 2021 to 2024,^91^ times published deaths per unit of fossil power;^45^ our own exposure model gave 2.6 times more, failed its test and is not used. The displaced power shrinks as grids get cleaner, but changes in population and in the control of air pollution are not included. If only the growth in response to water is compared with the use of the same electricity on the grid, before darkening, desalinated irrigation pays in carbon only for stands at the 69th to 77th percentile of predicted growth or above (Extended Data Fig. 10b; Supplementary Figs 1 to 4). Plants under solar panels lose biomass in less arid regions, though not measurably in the driest ones;^108^ this was not valued. The life-cycle accounting of solar, wind and trees covers greenhouse gases and darkening only, not minerals, toxicity, water for manufacturing or waste. Supplementary Table 2 lists all 21 perspectives that were examined, with the strength of the evidence for each.

### Pledges

Pledged areas were taken from the Bonn Challenge records and a published inventory,^109^ and joined to the country groups without change. Eighteen of the 38 countries have pledged to restore 111 million hectares, a third of it in countries where solar leads in at least 90% of the combinations (Extended Data Fig. 7c). The pledges also serve biodiversity, farming and livelihoods, so this is no call to give the land or its funding to solar power.

### Software

Python 3.13 with NumPy, pandas, SciPy,^94^ scikit-learn^110^ and Matplotlib.

## Data availability

All inputs are public and cited; their licences are listed in the data package. Country outlines are from Natural Earth. Protected areas come from the World Database on Protected Areas, whose terms do not allow the data to be passed on; readers can obtain them from protectedplanet.net. The inputs or their sources, every result table, the test rules with their hashes and the source data of each figure panel are provided with the submission and will be deposited on Zenodo/GitHub upon acceptance.

## Code availability

The analysis code, dependency versions and a run order, is provided with the submission and will be deposited on Zenodo and GitHub upon acceptance. The online tool runs in a browser without a connection and is part of the same package.

## Acknowledgements

We thank the many groups that produce and openly share the data on which this study rests: the Global Aridity Index, the Copernicus Global Land Cover layers, the Global Plantation Forest Carbon database, the maps of forest management, forest loss and its drivers, the GEDI canopy heights and the ESA Climate Change Initiative biomass maps, the surface albedo records, WorldPop, the World Database on Protected Areas, Ember and Our World in Data, the International Renewable Energy Agency, NASA POWER, Renewables.ninja, the World Bank, the Food and Agriculture Organization, the UNFCCC secretariat, and the registries and authors who published project boundaries, carbon credits, field trials and climate finance records.

## Author contributions

**Hagar H. Hassan**: Conceptualization, Methodology, Formal analysis, Investigation, Data curation, Visualization, Software, Writing (original draft), Writing (review & editing). **Ahmed Hassona Hassan**: Conceptualization, Methodology, Data curation, Visualization, Supervision, Writing (review & editing).

## Use of large language models

During the preparation of this work, the authors used Large Language Models (LLMs) to improve grammar, language readability, and editing of the text, as well as assisting with spreadsheet formatting. After using these tools/services, the authors reviewed and edited the content as needed and take full responsibility for the content of the published article.

## Extended Data

**Extended Data Figure 1:**
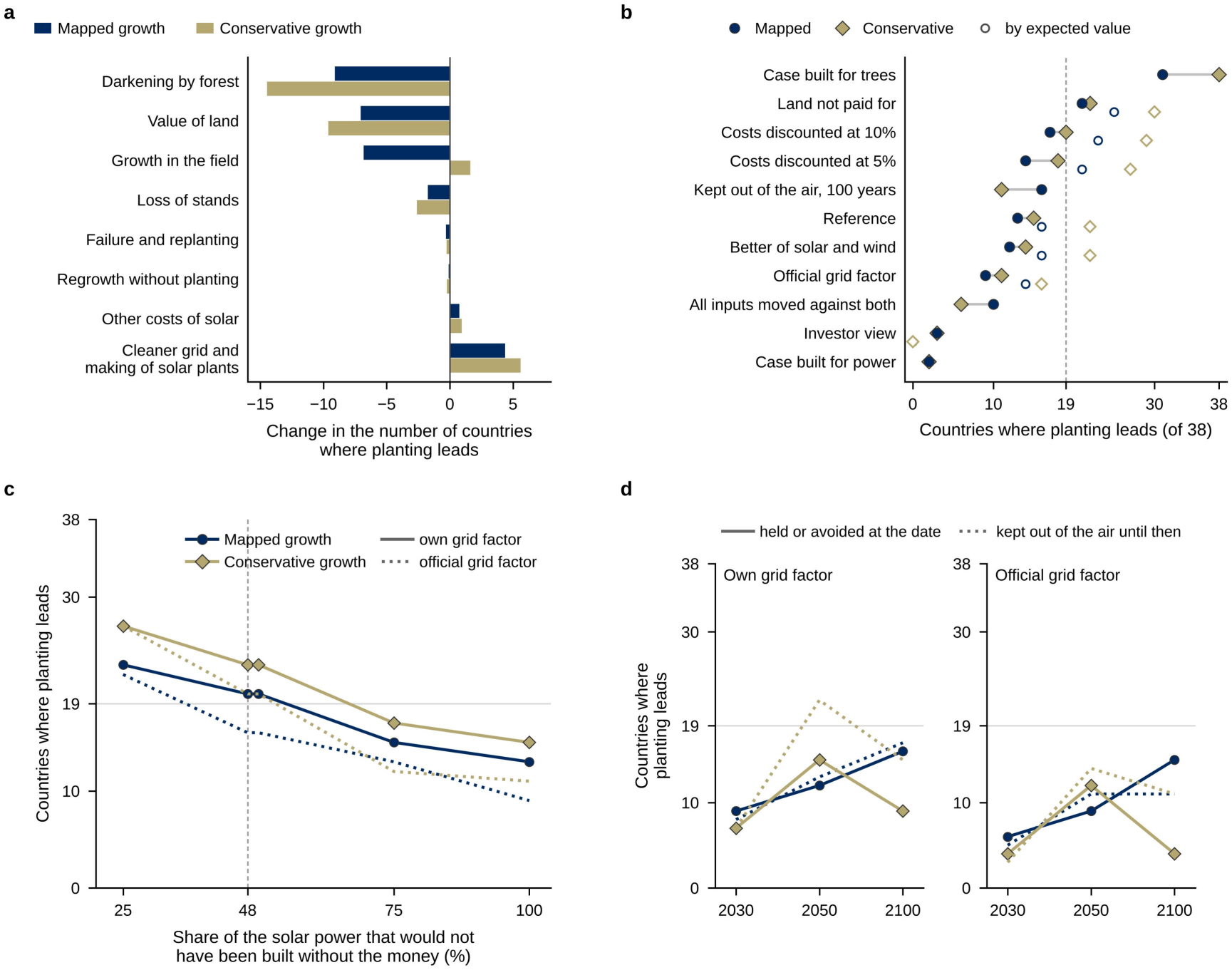
What moves the count. **a**, Contribution of each factor to the number of the 38 countries in which planting leads, as its mean effect over every order in which the eight factors can be added; the count starts at 33 or 34 with neither option adjusted and ends at the reference case. **b**, Number of countries where planting leads in the strongest case for each side, in three views of cost, with discounted costs, by CO_2_ kept out of the air over 100 years, with wind and when inputs are moved against both options; filled, share of draws above one half, the rule fixed in advance; open, by expected value, where computed; dashed line, half of the countries. **c**, The same number when only part of the solar power is additional and all of the planting; dashed line, 48%, from wind farms in India.^38^ **d**, One payment followed to 2030, 2050 and 2100, by carbon held or avoided at the date and by CO_2_ kept out of the air until then.

**Extended Data Figure 2:**
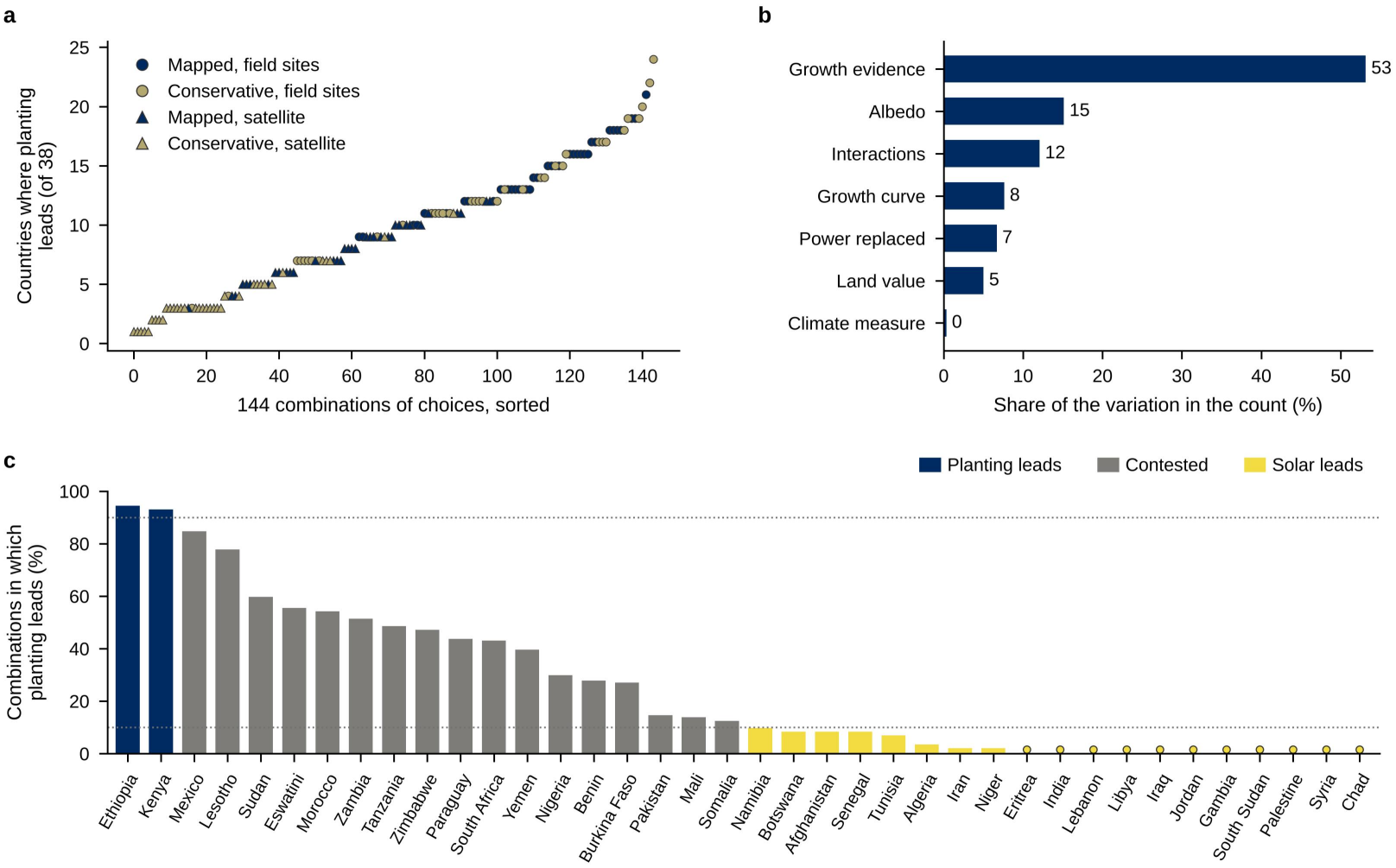
How far the count depends on our choices. **a**, Number of countries where planting leads under each of 144 combinations of choices. **b**, Share of the variation in this number explained by each choice alone; interactions, the remainder. **c**, Share of combinations in which planting leads, by country; dotted lines, 10% and 90%.

**Extended Data Figure 3:**
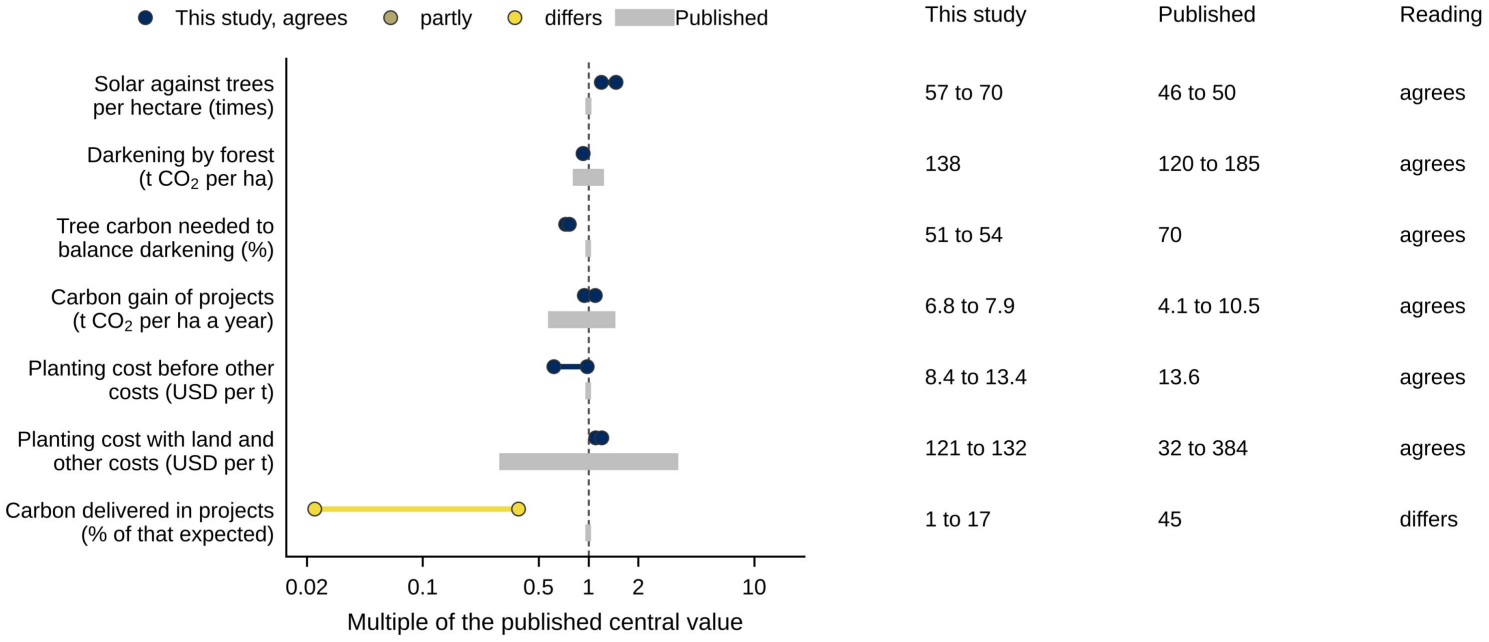
Model estimates beside published evidence. Values of this study (points and lines, range over the two growth curves, two instruments or the middle half of countries) and published ranges (grey), as multiples of the published central value; numbers in the units at the left. Agrees, inside the published range or within a factor of 1.5; partly, within a factor of 3. Sources and remarks are in Supplementary Table 17. They include differences in what was compared.

**Extended Data Figure 4:**
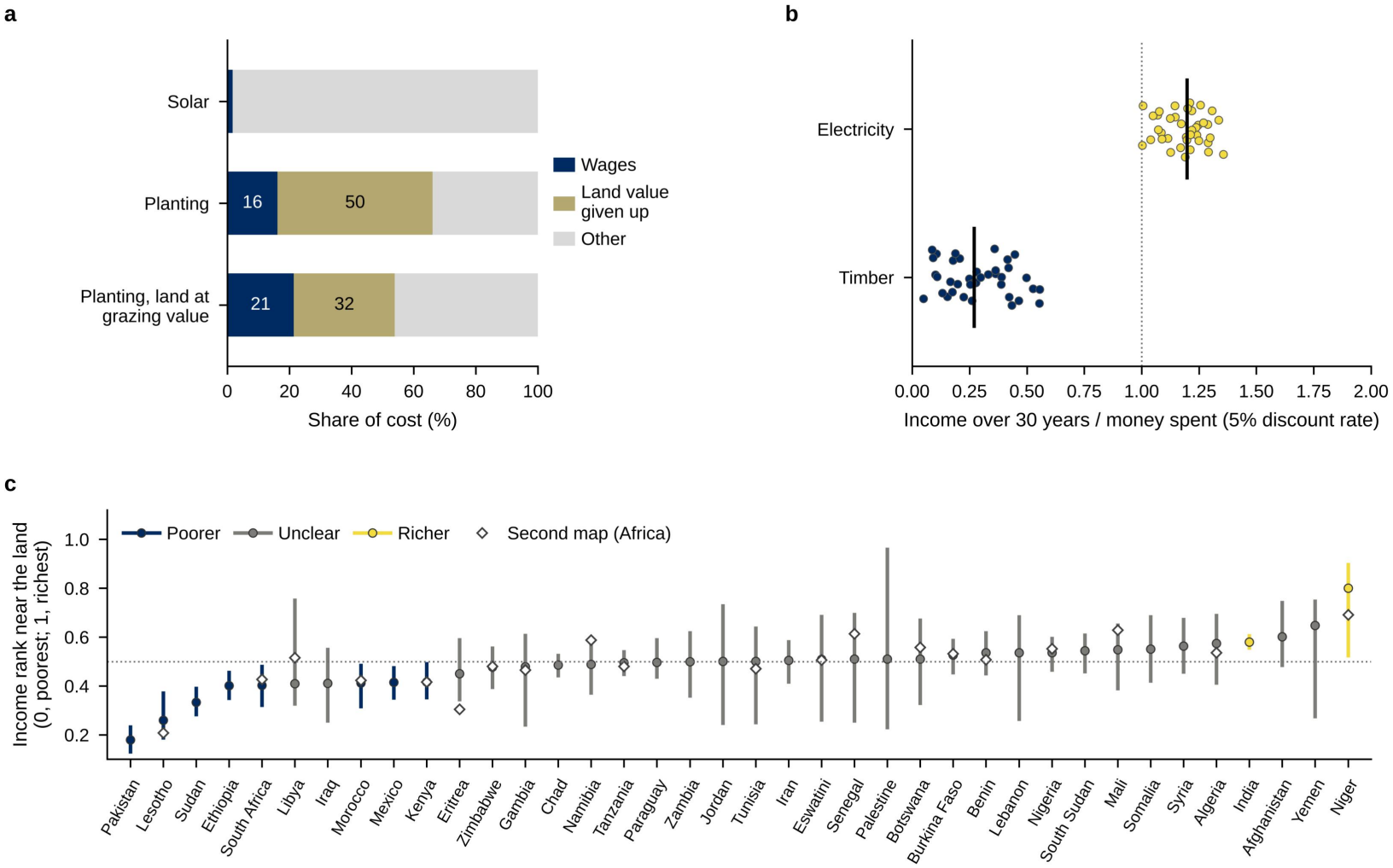
People and money. **a**, Cost of USD 1 billion of solar or planting divided into wages, the value of land given up and other costs, mean of 38 countries; bottom, with land valued at what grazing would earn. **b**, Income from electricity or timber over 30 years as a multiple of the money spent; points, countries; black lines, medians. **c**, Income rank of people living within 5 km of eligible dryland within their own country; bars, 90% intervals from resampling map blocks; open diamonds, the same from a map of living conditions in Africa; dotted line, national average.

**Extended Data Figure 5:**
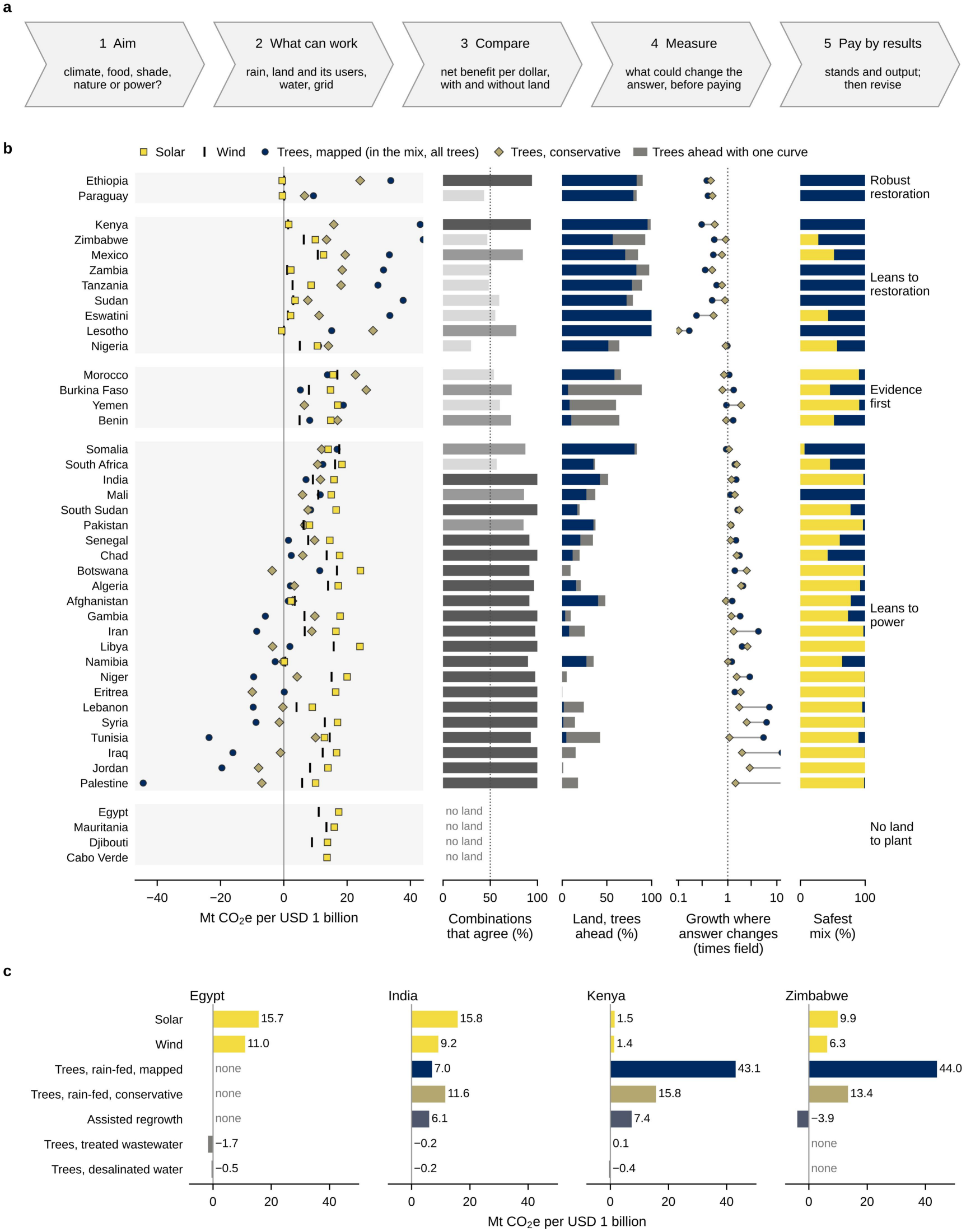
From results to country plans. **a**, Five steps for a ministry or development bank. **b**, The 42 countries by case. From left to right: result of USD 1 billion over 30 years, medians of 1,000 draws; share of the 144 combinations that agree with the case (dark, at least 90%; middle, at least two thirds; light, less); share of forest-capable dryland on which trees are ahead with both curves (blue) or one (grey); growth at which the leading option changes, as a multiple of growth in the field sites (mapped values for Iraq, Jordan and Palestine lie beyond the axis); shares of money that limit the largest loss over eight versions of the evidence, yellow, solar and wind, blue, trees and regrowth. The mix uses the best land first and respects the size of the grid, so it can differ from the result on average land. Egypt, Mauritania, Djibouti and Cabo Verde have no eligible land. **c**, Options in four countries; none, no result because no land or water qualifies or data are missing.

**Extended Data Figure 6:**
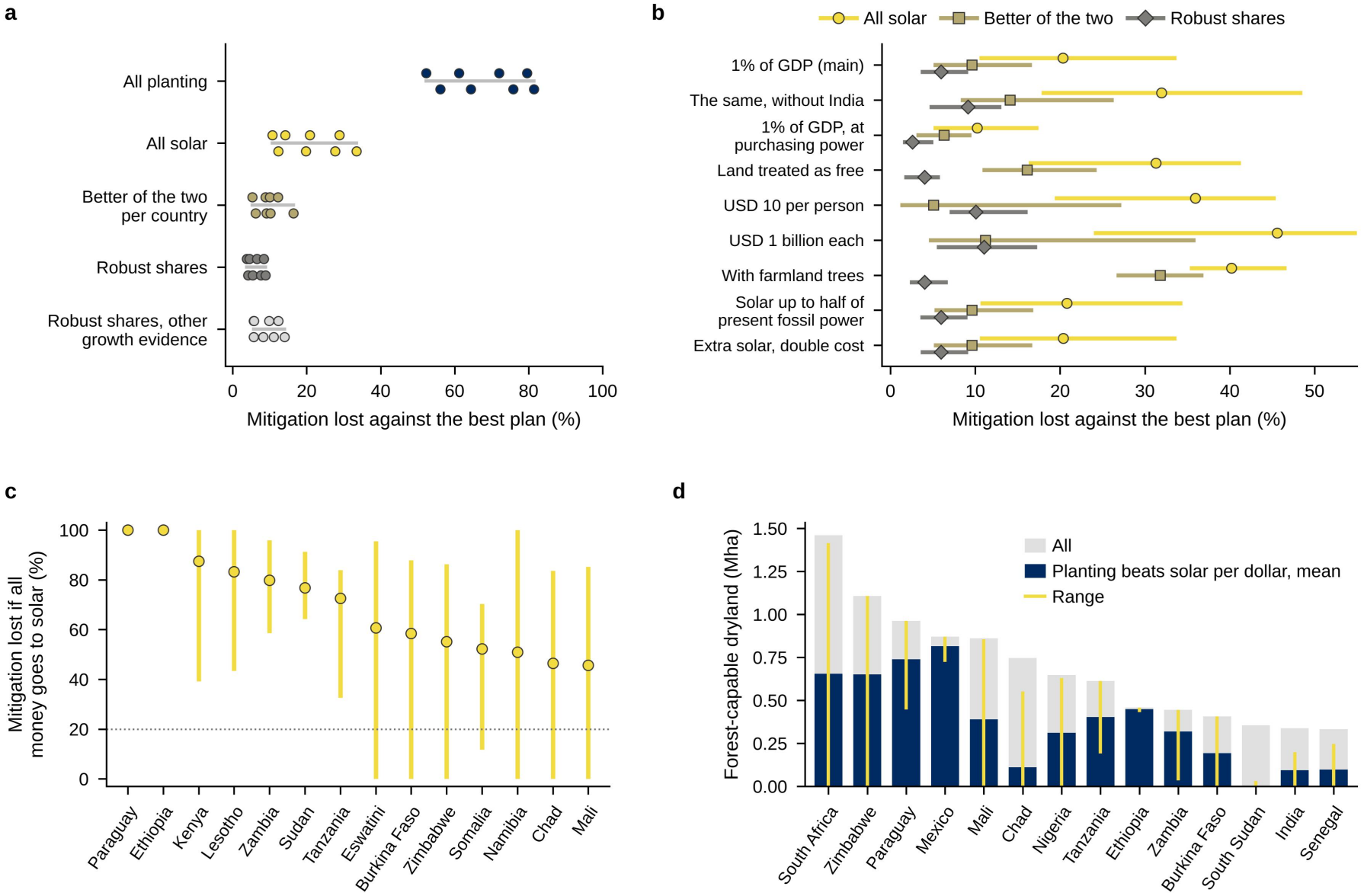
Placing the money. **a**, Mitigation lost against the best plan, summed over 38 countries, with budgets of 1% of GDP; each point is one of eight versions of the evidence. Robust shares are chosen without the version in which they are scored, or on the other kind of growth evidence; better of the two, solar or planting per country with hindsight. **b**, The same without India, and under other budget rules and assumptions; land treated as free, a budget that does not pay for the land it uses; points, medians; lines, ranges over the eight versions. **c**, Mitigation lost if all money goes to solar, for the 14 countries with the largest median loss; points, medians; lines, ranges. **d**, Forest-capable dryland in the 14 countries that hold most of it, and the part on which planting stores more per dollar than solar avoids; blue, mean; yellow, range over the eight versions.

**Extended Data Figure 7:**
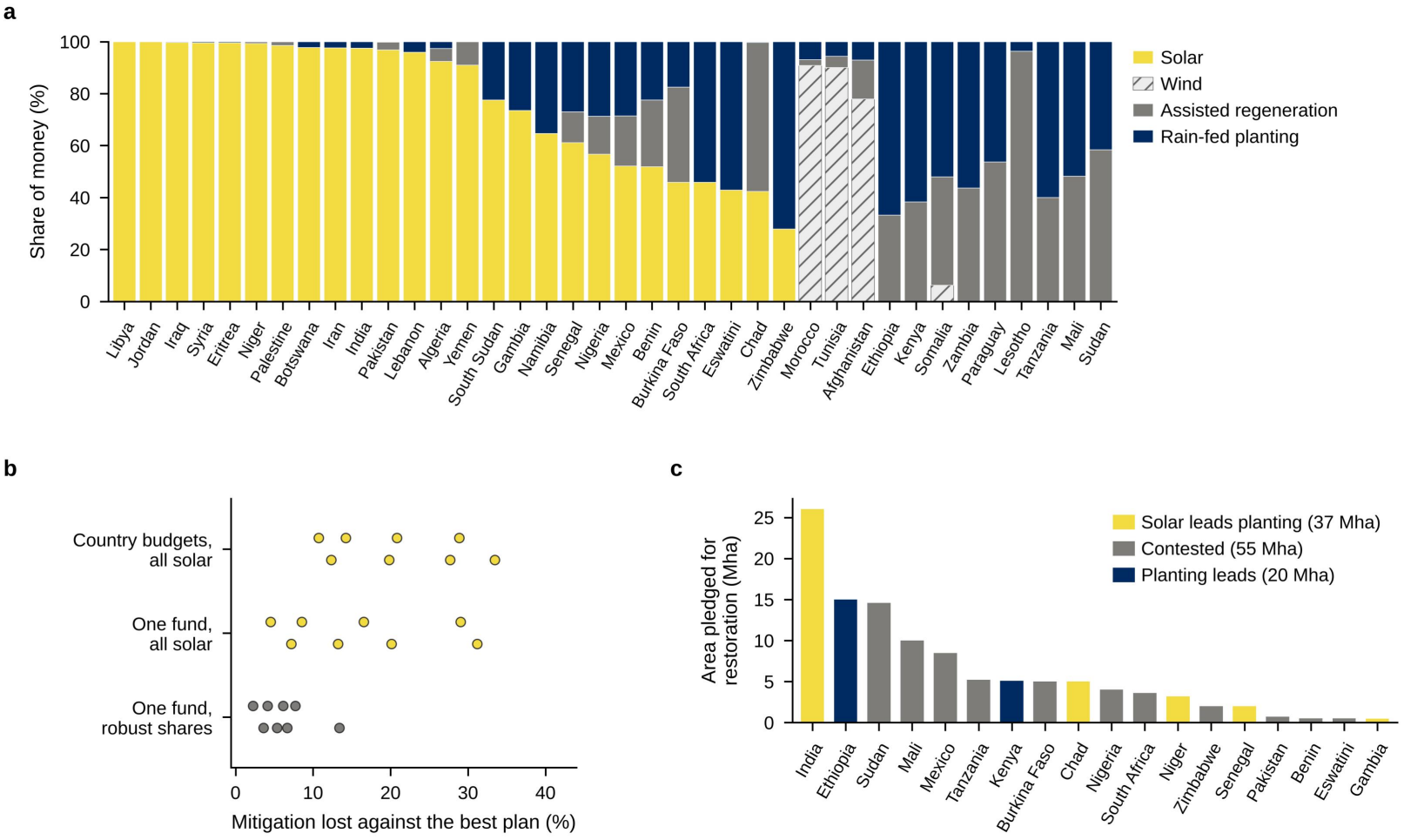
Robust shares, a fund and pledges. **a**, Share of money per option in the robust shares, with budgets of 1% of GDP. **b**, Mitigation lost against the best plan of the same kind, with separate country budgets and with one fund that can move money between countries; points, eight versions of the evidence. **c**, Area pledged for restoration by country group; a comparison between countries, not of sites.

**Extended Data Figure 8:**
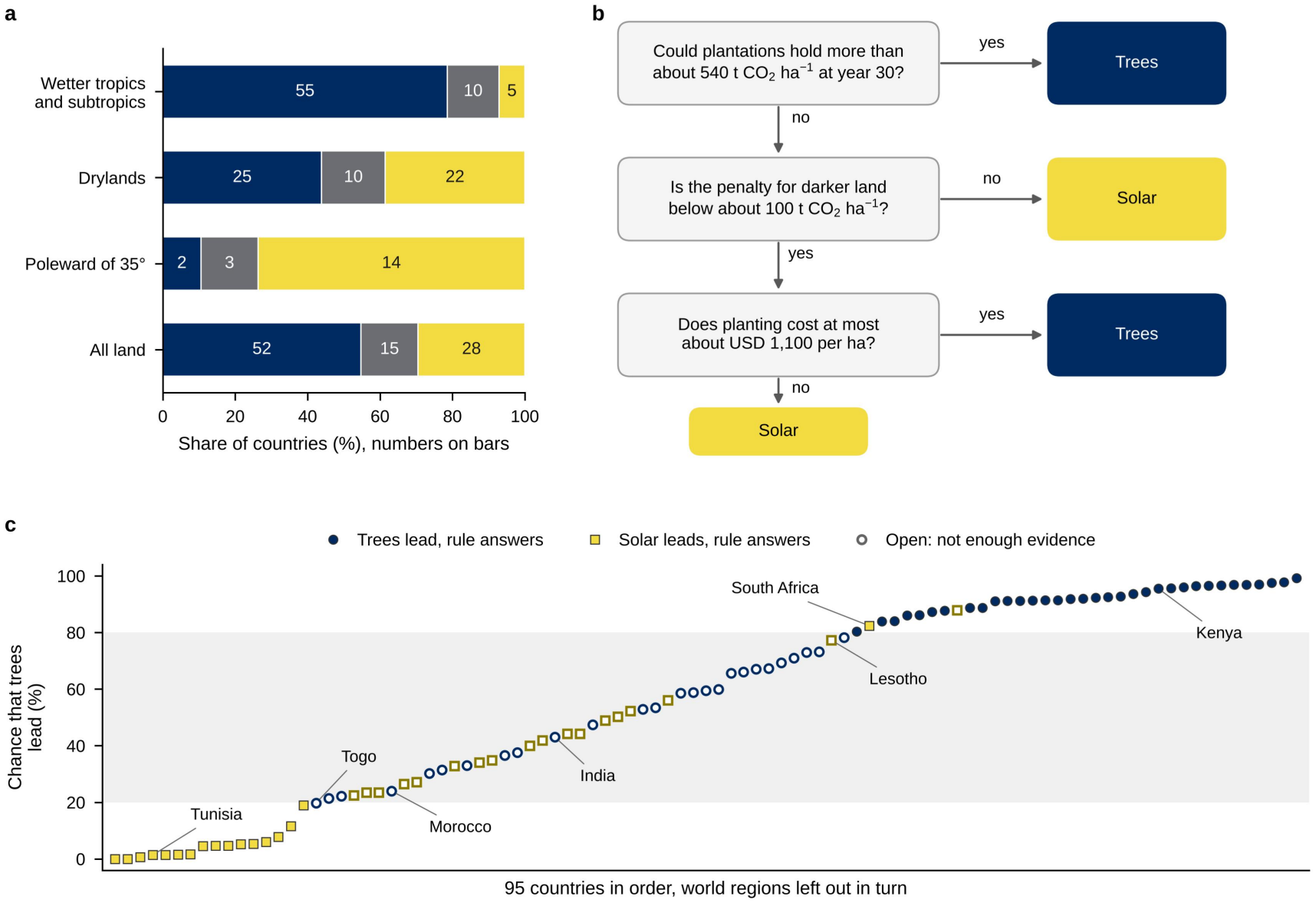
A preliminary screen in 95 countries. The wider count behind it missed the agreement with the reference case that we had required (33 of 37 countries; limit 34). **a**, Leading option in the wider count by climate of the land; blue, planting with both curves; grey, depends on the curve; yellow, solar with both; a country with land in several climates is counted in each. **b**, Three questions, on plantation carbon, darker land and planting cost, that name the leading option of the wider count in 75 of 95 countries when world regions are left out in turn; plantation carbon is taken from the mapped curves. **c**, Chance that trees lead from a logistic regression, with the region of each country left out; colour, leading option of the wider count with mapped growth; open symbols, countries in which the screen gives no answer because the chance lies between 20 and 80% (grey band) or the two models disagree. South Africa is the only answer that is wrong.

**Extended Data Figure 9:**
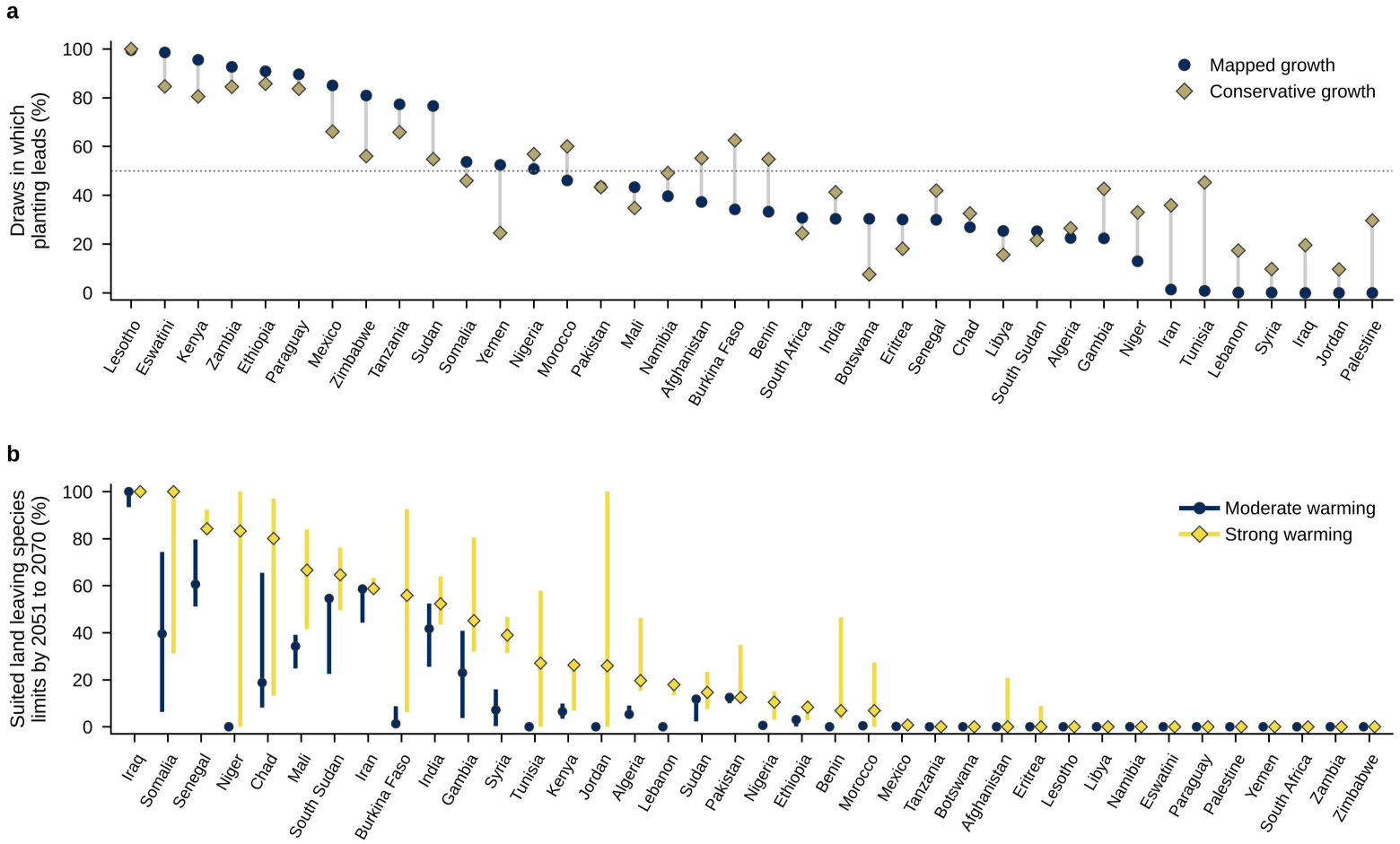
Countries one by one. **a**, Share of 1,000 draws in which planting does more per dollar than solar, after all costs and with growth adjusted to field sites in warm drylands. **b**, Share of eligible dryland that suits planted species today but leaves the limits of its best suited species by 2051 to 2070, under moderate (SSP2-4.5) and strong (SSP5-8.5) warming; points, median of eight climate models; bars, middle half of the models.

**Extended Data Figure 10:**
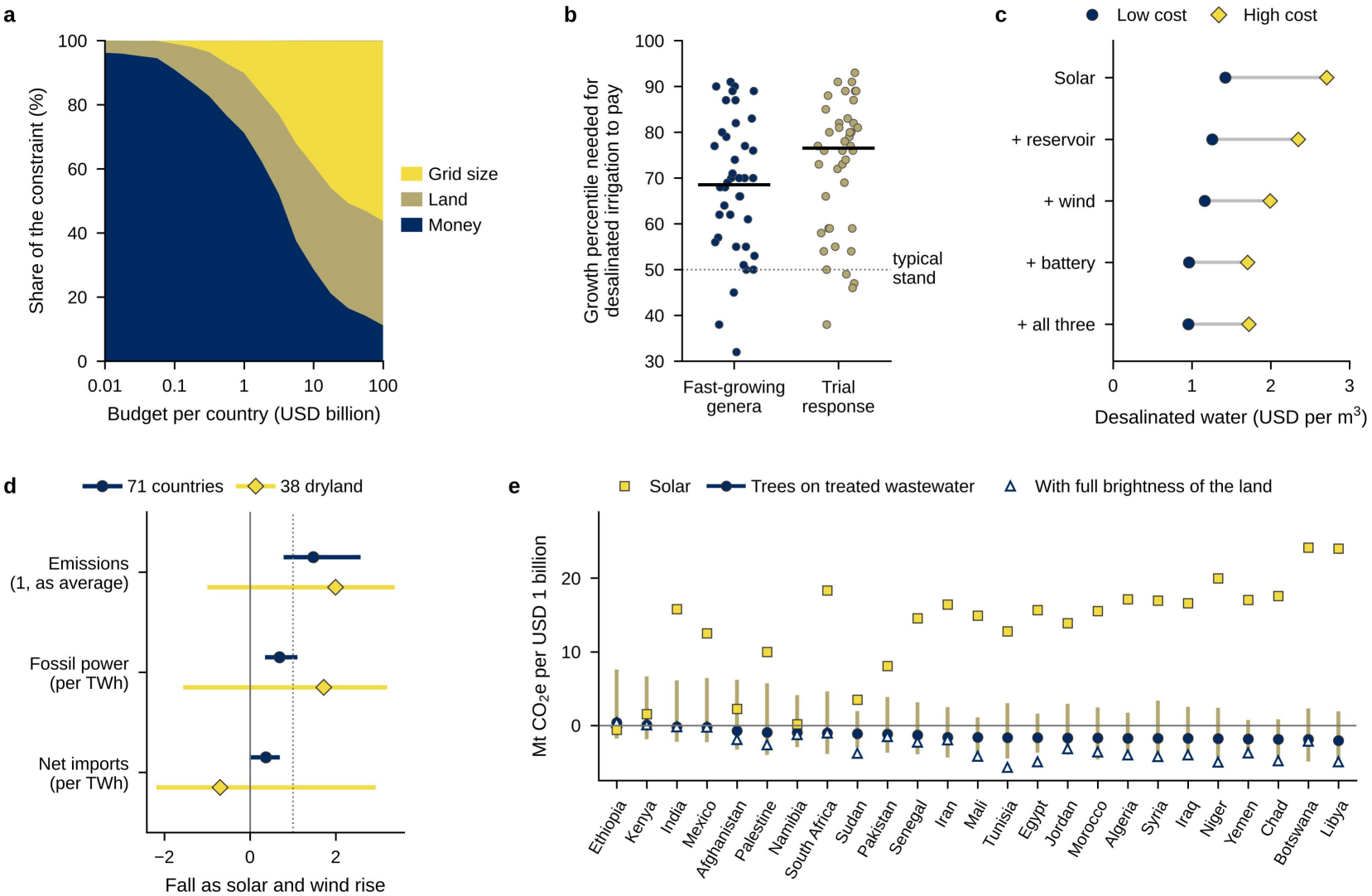
Scarce resources, water and power. **a**, Share of the value of the best plan that is set by money, land and grid size as the budget per country grows (mean of 38 countries and eight versions). **b**, Growth percentile that a stand must reach before desalinated irrigation removes more carbon than the same electricity avoids on a grid that is clean by 2060, in all 42 countries and before darkening, because irrigated stands do not need rain; black lines, medians. **c**, Median cost of desalinated water delivered to forests, for solar power alone and with a reservoir, wind or a battery added to it, or all three. **d**, Fall in power emissions (relative to the average intensity of the grid), in fossil power and in net imports as output from solar and wind rises, from changes over three years; bars, 90% intervals from resampling countries. **e**, Result of USD 1 billion in trees on treated wastewater on dry land, with all costs counted, against solar, in 25 countries; points, medians; bars, 90% intervals of the draws; triangles, medians with the full brightness of the land, outside the range of our measurements.

