## Supplementary Information for "Tree planting loses much of its climate investment advantage over solar power in drylands"


#### Contents



Supplementary Table 1. Ranges chosen by the authors

Supplementary Table 2. The 21 perspectives examined

Supplementary Table 3. Number of countries where planting leads in every test

Supplementary Table 4. Results by country

Supplementary Table 5. What was validated, against what, and with what result

Supplementary Table 6. Field sites with measured tree biomass

Supplementary Table 7. All low- and middle-income countries

Supplementary Table 8. Public money for planting and forestry

Supplementary Table 9. Country plans

Supplementary Table 10. Options in each country

Supplementary Table 11. Policies compared

Supplementary Table 12. What a project must reach

Supplementary Table 13. Delivered and contracted carbon of World Bank land projects

Supplementary Table 14. What other goals cost in mitigation

Supplementary Table 15. The closest published studies

Supplementary Table 16. Room for the next money

Supplementary Table 17. Main quantities beside published values

Supplementary Table 18. Counts in every case tested

Supplementary Table 19. Country cases and the value of evidence

Supplementary Note 1. Rules, deviations and earlier versions

Supplementary Note 2. Comparison with published values

Supplementary Note 3. Further results

Supplementary Note 4. Related work

Supplementary Note 5. Literature search and what it can miss

Supplementary Note 6. One accounting for both options

Supplementary Figures 1 to 4. Irrigated trees, electricity, health and land

Supplementary Figures 5 and 6. The online tool

Supplementary Figure 7. Planting against solar in 95 countries

Supplementary Figure 8. The next money

Supplementary Data 1. Country plans (separate Excel file)

### Supplementary Table 1. Ranges chosen by the authors

Every range marked † in the Methods. Unless stated otherwise, values are drawn evenly over the range, once per draw. A wide range was preferred where no source was found.

| Quantity | Value or range | Reason |
|---|---|---|
| Largest share of eligible land used | 30% | Allows for tenure, access and other uses; a fixed value |
| Land value on dry land (trees on treated water) | USD 20 to 60 per ha a year | Assumed low value; the map of land value was made for the wetter land that suits rain-fed planting |
| Upkeep of plantations | USD 30 to 150 per ha a year | Order of magnitude of a few days of work and materials a year |
| Assisted regeneration: start and upkeep | USD 60 to 720 per ha (even on a logarithmic scale); USD 5 to 30 per ha a year | Published costs differ more than tenfold |
| Albedo factor | 0.7 to 1.3 | Covers the uncertainty of the conversion to $CO_2$ and of the airborne share |
| Albedo of solar fields | 0.10 | Typical value for dark panels; used in one test only |
| Solar plant cost and upkeep | USD 0.50 to 0.93 million per MW; USD 8,000 to 15,000 per MW a year | Set around the global average cost of new plants in recent reports |
| Wind plant cost and upkeep | USD 0.9 to 1.4 million per MW; USD 25,000 to 45,000 per MW a year | As above |
| Life-cycle emissions of solar | 20 to 45 g $CO_2$ per kWh | Covers most published values for recent panels |
| Life-cycle emissions of wind | 3 to 45 g $CO_2$ per kWh, most likely 11 (triangular) | Covers most published values for wind on land |
| Equal accounting: new inverters | USD 30,000 to 60,000 per MW, once in 30 years | Lower end is a cost target for the inverter alone in the United States; upper end adds work and margin |
| Equal accounting: taking a solar plant down | 0 to USD 105,000 per MW, net of scrap | Upper end is the dearest of 24 plans in the United States (mean USD 9,525, lowest a gain of USD 226,000), so solar is treated severely |
| Equal accounting: wind | Life of 25 years; 1 ha per MW; loss of output 0.5% a year; taking down as for solar | Reported lives are 20 to 30 years or more |
| Equal accounting: gaps in planted stands | 10 to 20% of seedlings replaced, as a share of planting cost | No source with a share for dry lands was found |
| Intensity of power displaced abroad (nine countries) | 0.10 to 0.72 t $CO_2$ per MWh, by country | Depends on the neighbour that trades; no dispatch data were available |
| Limit on programme solar and wind | 30% of demand in year 10; up to 60% at 1.5 times the cost | Tested at 20% and 40%, and at twice the cost |
| Growth of electricity demand | Observed 2010 to 2023, bounded to 1 to 8% a year | Bounds avoid extreme values in small systems |
| Treated wastewater available to trees | 10 to 50% | Most of it already has users; national data are missing |
| Highest price paid for carbon | USD 500 per t $CO_2$ | Stops spending on options with almost no effect |
| Electricity price | USD 30 to 70 per MWh | Range of recent wholesale and auction prices |
| Timber: use and price | 40% sawnwood, 20% panels, 40% fuel; USD 25 per m3 | Assumes that all wood finds a market, which favours trees |
| Timber at traded prices (test): cutting and transport; market size | USD 20 to 40 per m3; 20% of national use | Tested at 10 and 50%; prices themselves are measured trade values |
| Soil carbon gain (test) | 0.1 to 0.5 t C per ha a year | Contains the 0.11 to 0.20 derived from a global synthesis (main text) |
| Work in planting | 30 to 120 person-days per ha to establish; 1 to 5 days per ha a year afterwards | Two field manuals give values inside this range |

| Quantity | Value or range | Reason |
| --- | --- | --- |
| Work in solar | 3.45 job-years to build and 0 to 14.55 in operation over 30 years, per MW | Lower end from a survey of plants in India; upper end is 18 job-years with work in operation |
| Regeneration on farmland (test only) | USD 20 to 60 per ha to start, USD 2 to 10 a year; 0.2 to 0.6 t C per ha a year | Few measurements; the reason it is left out of the main case |

#### Supplementary Table 2. The 21 perspectives examined

Strong: tested on data or draws that were not used to build the result. Weak: no independent test was run or passed. Weak perspectives give exploratory estimates only (health in Fig. 5) and do not decide any main conclusion.

| Perspective | What the evidence says | Strength | Place |
| --- | --- | --- | --- |
| Trees | Planting leads in 35 or 36 of 38 countries on establishment and upkeep costs alone, 13 or 15 after adjustments, with both options held to the same accounting, 9 or 11 with official grid factors, and 2 to 25 across seven kinds of growth evidence; laser heights support the mapped growth but not fully the conservative one. Real projects gained far less than the curves expect (13 or 17% by laser, about 1% by satellite), but the comparison land is often a poor match and the reason for the shortfall is not known | Medium | Main |
| Solar | Leads in at least 90% of 144 combinations in 19 countries, but in no country in the case built for trees; 28 Mt in the median country at the grid of today, 16 Mt with cleaner grids and the making of the plants, 15 Mt with new inverters, taking down, land and darkening as well | Medium | Main |
| Wind | Our wind model failed its test: reported output was a median 1.34 times the modelled one in 14 countries, so modelled output was raised by this factor; wind now holds 2.4% of the money in the robust shares, mostly in Afghanistan, Morocco and Tunisia. It does better than solar in 8 of 38 countries, and with the better of the two the count is 12 or 14 | Medium | Main, Fig. 5 |
| Grids | The official grid factor gives 9 or 11, and power traded with neighbours 13 or 11; the assumed fall in emissions agrees with changes in 71 countries on average, but does not predict single countries over time | Medium | Main, ED Fig. 10 |
| Cost | Planting costs are 1.49 times a published cost model, within a factor of two in 34 of 36 countries; the land value is 0.58 times pasture rent in the wealth accounts and 5.6 times grazing income | Medium | Main |
| Modelling | Shares chosen on one kind of evidence and scored on another lose up to 14%; country plans chosen without the evidence on which they are scored give 16% (5 to 27%) more mitigation than historical shares of public money when every project is fixed in advance, 9% per dollar spent, inside the model | Medium to strong | Main, Fig. 6 |
| Life cycle | Albedo measured in 400 squares; felling and regrowth balance; panels and embodied emissions counted; a comparison of life-cycle greenhouse gases and darkening, not a full life-cycle assessment: minerals, toxicity, water for manufacturing and waste at the end of life are not counted; the cost of taking plants down is | Strong for climate only | Main, Fig. 5 |
| Water | Never sets the limit of the best plans in the main case; desalinated water costs about a dollar or more per m3; trees on treated wastewater come out negative in 23 of 25 countries | Medium | Main, ED Fig. 10 |
| Rainfall | The limit of 400 mm a year is an assumption that our tests did not support, but the count hardly depended on it when it was tested with the accounting of version 1.7 (10 to 12 or 10 to 13 countries for limits from 250 to 600 mm) | Medium | Methods |

| Perspective | What the evidence says | Strength | Place |
| --- | --- | --- | --- |
| Biodiversity | Protected land and grassland biomes left out; pressure only, no measured damage; land used by the plans could fall by 52% at a loss of 8% of the mitigation; this is land, not species | Medium | Main, Supplementary Fig. 4 |
| Food | Suitable treated wastewater could grow about 4.7 Mt of grain a year if crops come first; cropland is not eligible for planting, which does not protect grazing, groundwater or river flow | Medium | Main, Fig. 5 |
| Energy security | Fuel saved by USD 1 billion of solar is a median 1.8% of fuel imports a year; plans that keep 90% of the best mitigation per country could save 18% more fuel at a loss of 2% (−2 to 9%) | Medium | Main, Fig. 5 |
| Employment | 84,000 job-years in planting and 9,000 in solar per USD 1 billion; gross numbers; plans that keep 90% of the best mitigation per country could support 35% more job-years at a loss of 7% (2 to 13%); keeping half of the money for trees raises job-years by 18% and lowers mitigation by 34% | Medium | Main, Fig. 5 |
| Machine learning | Skill of 0.37 for plantation growth and none for regrowth in regions left out, so neither is used for the main result; used with a passed placebo test to compare real projects with similar land. A short screen that may answer "not enough evidence" matches the model in 50 of the 51 countries that it judges (43 with conservative growth), but judges only 54% of 95 (limit 60%) | Medium | Fig. 3, ED Fig. 8 |
| Climate change | 11% of suited land leaves species limits under moderate and 23% under strong warming; exposure, not failure; a test on planted stands was not possible (8 sites, 15 needed) | Medium | Methods, ED Fig. 9 |
| Health | Published deaths per unit of fossil power; about 240 deaths avoided per USD 1 billion of solar in the median country; transferred rates, without changes in population or air pollution control; our own estimate is 2.6 times higher and is not used | Weak | Fig. 5, exploratory |
| Air quality | Displaced emissions counted under Health; dust losses of solar not included | Weak | Supplementary Fig. 4 |
| Diseases | A split of Health by cause, never a separate benefit | Weak | Supplementary Fig. 4 |
| Equity | Income rank near the land 0.50 in the median country and 0.51 on a second, independent map of 20 African countries; poorer on both maps in Kenya, Lesotho and South Africa | Medium to strong | ED Fig. 4 |
| Marine | Salt discharge if desalination were used; not needed in the best plans | Weak | This table |
| Skin, ultraviolet and heat | No testable link found for ultraviolet light; cooling under dryland trees not quantified | Weak | This table |

#### Supplementary Table 3. Number of countries where planting leads in every test

Of 38 countries, carbon held at year 30, all costs counted. Mapped and conservative refer to the two sets of growth curves. All tests start from the reference case (13 or 15) unless they name it. Crediting the income of one option only is no fair comparison; the case with both is given beside it.

| Test | National average factor, mapped | National average factor, conservative | Official factor, mapped | Official factor, conservative |
| --- | --- | --- | --- | --- |
| Reference case (leads the main text; all cases of stage 16 are in Supplementary Table 18) | 13 | 15 | 9 | 11 |
| Main case: growth held to all field sites in warm drylands | 13 | 15 | 9 | 11 |
| Growth held to ordinary stands only | 19 | 22 | 15 | 14 |
| Growth held to research trials only | 7 | 4 | 4 | 2 |
| Growth held to plantation records in warm drylands (main case of version 0.8) | 15 | 18 | 14 | 12 |
| Growth held to all dryland plots | 10 | 6 | 7 | 2 |

| Test | National average factor, mapped | National average factor, conservative | Official factor, mapped | Official factor, conservative |
| --- | --- | --- | --- | --- |
| Growth held to plots in the study countries | 19 | 21 | 15 | 15 |
| Growth not adjusted | 25 | 12 | 18 | 9 |
| Growth held to warm plots up to an aridity index of 1.0, factor at most 1 | 10 | 10 | 9 | 5 |
| Growth held to satellite biomass of old stands | 9 | 5 | 4 | 3 |
| Grid clean by 2045 or 2050 | 18 | 22 | 18 | 22 |
| Grid clean by 2080 or 2090 | 10 | 13 | 10 | 13 |
| Grid as today throughout | 10 | 9 | 10 | 9 |
| Soil carbon credited | 16 | 19 | 13 | 12 |
| Albedo penalty 20% lower | 15 | 18 | 12 | 12 |
| Albedo penalty 20% higher | 11 | 10 | 9 | 8 |
| Darkening by solar fields counted | 14 | 16 | 9 | 12 |
| Costs discounted at 5% | 14 | 18 | 12 | 12 |
| Stands cut every 15 years, carbon in products and fuel credited | 15 | 22 | 13 | 18 |
| The same, timber income credited | 20 | 28 | 17 | 25 |
| The same, 5% discount | 22 | 29 | 20 | 27 |
| Costs discounted at 12% | 19 | 20 | 15 | 16 |
| Stands lost at the observed rate only | 14 | 18 | 12 | 12 |
| Stands lost at the climate-driven rate only | 13 | 15 | 9 | 11 |
| The larger of the two rates, not their sum | 13 | 15 | 9 | 11 |
| Observed rate only, and no failure of whole plantings | 15 | 19 | 14 | 12 |
| No deduction for natural regrowth | 13 | 15 | 9 | 11 |
| Half of natural regrowth deducted | 12 | 7 | 8 | 3 |
| Growth held to laser heights of planted stands | 10 | 5 | 9 | 2 |
| Failure from all seeded sites, taken as independent | 12 | 15 | 9 | 11 |
| Both of these | 10 | 5 | 9 | 2 |
| Failure of 20 to 50% (earlier assumption) | 10 | 13 | 8 | 8 |
| Planting costs at the level of a published model | 13 | 15 | 9 | 12 |
| Land with at least 250 mm of rain | 10 | 13 | 9 | 9 |
| Land with at least 300 mm of rain | 10 | 13 | 9 | 9 |
| Land with at least 500 mm of rain | 11 | 10 | 10 | 6 |
| Land with at least 600 mm of rain | 12 | 11 | 10 | 7 |
| Real projects, laser median: all land paid for, part planted | 7 | 5 | not run | not run |
| The same: slower growth | 5 | 3 | not run | not run |
| The same: stands die after planting | 6 | 5 | not run | not run |
| Real projects, satellite median: all land paid for, part planted | 3 | 3 | not run | not run |
| The same: slower growth | 1 | 0 | not run | not run |
| The same: stands die after planting | 1 | 1 | not run | not run |
| Cost of land not borne by the payer | 21 | 22 | not run | not run |
| Against the better of solar and wind | 12 | 14 | not run | not run |
| First outlay borrowed at 5% for both | 14 | 16 | not run | not run |
| First outlay borrowed at 10% for both | 18 | 19 | not run | not run |
| First outlay borrowed at 15% for both | 19 | 21 | not run | not run |
| Solar borrows at 12%, planting at 2% | 19 | 22 | not run | not run |

| Test | National average factor, mapped | National average factor, conservative | Official factor, mapped | Official factor, conservative |
| --- | --- | --- | --- | --- |
| Solar borrows at 2%, planting at 12% | 12 | 15 | not run | not run |
| Neither option adjusted (grid of today, planting before adjustments) | 33 | 34 | not run | not run |
| Income of electricity and timber both credited, 5% discount | 0 | 0 | 0 | 0 |

Later dates (Extended Data Fig. 1d): number of countries where planting leads, and median results in Mt $CO_2e$ per USD 1 billion, in the reference accounting, with the national average and the official grid factor.

| Grid factor | Spending | Measure | Year | Planting leads, mapped / conservative | Planting, mapped / conservative (Mt) | Solar (Mt) |
| --- | --- | --- | --- | --- | --- | --- |
| National average | Paid once | At the date | 2030 | 9 / 7 | −0.4 / −0.9 | 3.8 |
| National average | Paid once | At the date | 2050 | 12 / 15 | 5.6 / 8.5 | 13.3 |
| National average | Paid once | At the date | 2100 | 16 / 9 | 6.1 / 3.8 | 14.4 |
| National average | Paid once | Kept out of the air until then | 2030 | 8 / 7 | −0.0 / −0.1 | 1.6 |
| National average | Paid once | Kept out of the air until then | 2050 | 13 / 22 | 3.5 / 8.0 | 8.1 |
| National average | Paid once | Kept out of the air until then | 2100 | 17 / 15 | 7.3 / 7.0 | 12.5 |
| National average | Programme to 2100 | At the date | 2030 | 10 / 8 | −0.2 / −0.4 | 1.4 |
| National average | Programme to 2100 | At the date | 2050 | 13 / 18 | 2.6 / 4.0 | 4.7 |
| National average | Programme to 2100 | At the date | 2100 | 17 / 11 | 2.5 / 1.7 | 5.1 |
| National average | Programme to 2100 | Kept out of the air until then | 2030 | 8 / 7 | −0.0 / −0.1 | 0.6 |
| National average | Programme to 2100 | Kept out of the air until then | 2050 | 13 / 23 | 1.5 / 3.6 | 2.9 |
| National average | Programme to 2100 | Kept out of the air until then | 2100 | 18 / 17 | 3.1 / 3.3 | 4.5 |
| Official | Paid once | At the date | 2030 | 6 / 4 | −0.4 / −0.9 | 4.2 |
| Official | Paid once | At the date | 2050 | 9 / 12 | 5.6 / 8.5 | 14.8 |
| Official | Paid once | At the date | 2100 | 15 / 4 | 6.1 / 3.8 | 16.0 |
| Official | Paid once | Kept out of the air until then | 2030 | 5 / 3 | −0.0 / −0.1 | 1.8 |
| Official | Paid once | Kept out of the air until then | 2050 | 11 / 14 | 3.5 / 8.0 | 9.0 |
| Official | Paid once | Kept out of the air until then | 2100 | 11 / 11 | 7.3 / 7.0 | 13.9 |
| Official | Programme to 2100 | At the date | 2030 | 7 / 4 | −0.2 / −0.4 | 1.5 |
| Official | Programme to 2100 | At the date | 2050 | 11 / 12 | 2.6 / 4.0 | 5.3 |
| Official | Programme to 2100 | At the date | 2100 | 15 / 8 | 2.5 / 1.7 | 5.7 |
| Official | Programme to 2100 | Kept out of the air until then | 2030 | 6 / 4 | −0.0 / −0.1 | 0.6 |

| Grid factor | Spending | Measure | Year | Planting leads, mapped / conservative | Planting, mapped / conservative (Mt) | Solar (Mt) |
|---|---|---|---|---|---|---|
| Official | Programme to 2100 | Kept out of the air until then | 2050 | 12 / 18 | 1.5 / 3.6 | 3.2 |
| Official | Programme to 2100 | Kept out of the air until then | 2100 | 14 / 12 | 3.1 / 3.3 | 5.1 |

#### Supplementary Table 4. Results by country

Share of draws in which planting leads (main case), group in Fig. 1c, robust shares with budgets of 1% of GDP, and mitigation lost if all money goes to solar (median and range of eight versions of the evidence). Shares below 0.5% are shown as 0; the remainder of the money goes to wind, treated wastewater or is kept back.

| Country | Planting leads, mapped (% of draws) | Planting leads, conservative (% of draws) | Group | Solar (% of money) | Planting (% of money) | Assisted regeneration (% of money) | Lost with all solar (%) |
|---|---|---|---|---|---|---|---|
| Afghanistan | 37 | 55 | Solar leads | 0 | 7 | 15 | 26 (18 to 46) |
| Algeria | 22 | 26 | Solar leads | 92 | 3 | 5 | 3 (0 to 11) |
| Benin | 33 | 55 | Contested | 52 | 23 | 26 | 33 (0 to 75) |
| Botswana | 30 | 8 | Solar leads | 98 | 2 | 0 | 0 (0 to 4) |
| Burkina Faso | 34 | 62 | Contested | 46 | 17 | 37 | 59 (0 to 88) |
| Chad | 27 | 33 | Solar leads | 42 | 0 | 57 | 46 (0 to 84) |
| Eritrea | 30 | 18 | Solar leads | 100 | 0 | 0 | 0 (0 to 1) |
| Eswatini | 99 | 85 | Contested | 43 | 57 | 0 | 61 (0 to 96) |
| Ethiopia | 91 | 86 | Planting leads | 0 | 67 | 33 | 100 (100 to 100) |
| Gambia | 22 | 43 | Solar leads | 74 | 26 | 0 | 0 (0 to 38) |
| India | 30 | 41 | Solar leads | 98 | 2 | 0 | 0 (0 to 3) |
| Iran | 1 | 36 | Solar leads | 98 | 2 | 0 | 0 (0 to 8) |
| Iraq | 0 | 20 | Solar leads | 100 | 0 | 0 | 0 (0 to 1) |
| Jordan | 0 | 10 | Solar leads | 100 | 0 | 0 | 0 (0 to 0) |
| Kenya | 96 | 80 | Planting leads | 0 | 62 | 38 | 88 (39 to 100) |
| Lebanon | 0 | 17 | Solar leads | 96 | 4 | 0 | 0 (0 to 10) |
| Lesotho | 100 | 100 | Contested | 0 | 4 | 96 | 83 (43 to 100) |
| Libya | 25 | 16 | Solar leads | 100 | 0 | 0 | 0 (0 to 0) |
| Mali | 43 | 35 | Contested | 0 | 52 | 48 | 46 (0 to 85) |
| Mexico | 85 | 66 | Contested | 52 | 29 | 19 | 27 (18 to 49) |
| Morocco | 46 | 60 | Contested | 0 | 7 | 2 | 16 (11 to 23) |
| Namibia | 40 | 49 | Solar leads | 65 | 35 | 0 | 51 (0 to 100) |
| Niger | 13 | 33 | Solar leads | 99 | 0 | 1 | 4 (0 to 10) |
| Nigeria | 51 | 57 | Contested | 57 | 29 | 15 | 44 (0 to 53) |
| Pakistan | 43 | 43 | Contested | 97 | 0 | 3 | 4 (0 to 10) |
| Palestine | 0 | 30 | Solar leads | 99 | 0 | 1 | 0 (0 to 1) |
| Paraguay | 90 | 84 | Contested | 0 | 46 | 54 | 100 (100 to 100) |
| Senegal | 30 | 42 | Solar leads | 61 | 27 | 12 | 39 (0 to 64) |
| Somalia | 54 | 46 | Contested | 0 | 52 | 42 | 52 (12 to 70) |
| South Africa | 31 | 24 | Contested | 46 | 54 | 0 | 14 (0 to 55) |
| South Sudan | 25 | 22 | Solar leads | 78 | 22 | 0 | 1 (0 to 16) |
| Sudan | 77 | 55 | Contested | 0 | 42 | 58 | 77 (64 to 91) |

| Country | Planting leads, mapped (% of draws) | Planting leads, conservative (% of draws) | Group | Solar (% of money) | Planting (% of money) | Assisted regeneration (% of money) | Lost with all solar (%) |
|---|---|---|---|---|---|---|---|
| Syria | 0 | 10 | Solar leads | 100 | 0 | 0 | 0 (0 to 1) |
| Tanzania | 77 | 66 | Contested | 0 | 60 | 40 | 73 (33 to 84) |
| Tunisia | 1 | 45 | Solar leads | 0 | 6 | 4 | 14 (12 to 25) |
| Yemen | 52 | 25 | Contested | 91 | 0 | 9 | 1 (0 to 9) |
| Zambia | 93 | 84 | Contested | 0 | 56 | 44 | 80 (59 to 96) |
| Zimbabwe | 81 | 56 | Contested | 28 | 72 | 0 | 55 (0 to 86) |

#### Supplementary Table 5. What was validated, against what, and with what result

Each test had its rule and its limit for passing written before the result was seen, except where marked. Passed, inside the limit; limited, passed but resting on data that are thin or indirect; failed, outside the limit; open, no suitable data exist.

| Part of the study | Checked against | Result | Status |
|---|---|---|---|
| Tree growth, main count | 21 planted, rain-fed stands or groups of stands in 13 countries, nine sites in Africa; 14 independent of both sets of curves | Observed over predicted 0.70 (0.42 to 0.92) for mapped and 1.08 (0.64 to 1.34) for conservative growth; without any one country the counts are 10 to 13 and 13 to 16; with the 14 independent sites 10 and 9 | Limited: enough sites to replace the assumption, too few for single countries; the conservative count is unstable |
| Tree growth, second route | Satellite biomass of old planted stands; growing stock in national inventories | 0.41 (0.37 to 0.64) and 1.05 (0.69 to 2.01) for mapped growth | Sources disagree; both counts reported |
| Failure of whole plantings | 262 seeded dryland sites in 43 projects | 45 sites failed, 43 of them in one project; each project counted once, 3%; drawn with a mean of 5% (1 to 12%) | Limited: sites were seeded, not planted; earlier versions used 17% |
| Darkening of planted land | 20 years of satellite albedo in 400 squares; open land against open land; land planted recently on open ground | 0.025 (0.019 to 0.032); no difference in the placebo; 0.006 (0.001 to 0.011) on recent plantings | Passed; recent plantings rest on two countries |
| Albedo penalty in $CO_2$ | Two published estimates | 138 t per ha against about 120 and about 185 t | Passed |
| Loss and logging | Map of loss drivers with published accuracy (87% for Africa) | 55 to 91% logged in 25 years in four countries, 10% without South Africa | Limited: one satellite product |
| Regrowth without planting | Maps of tree height in 2000 and 2020 at more than 4,000 points per country; forest of known planting year; a published study of 500 points in Tanzania | Median 1.1% of open land in 30 years (0 to 6.1%), in place of the assumed 0 to 50%; the map shows 96% of known planted forest; Tanzania 0.7% (0.4 to 1.1%) against 0.8% (0.2 to 2.0%) published | Passed for closed stands; scattered trees may be missed |
| Carbon of planting projects | Credits of 24 registered projects in five study countries | Credited 7.2 (4.1 to 10.5) t $CO_2$ per ha a year; model 7.9 or 6.8 | Consistent; credits are not measured biomass, and only three projects are on comparably dry land |
| Solar output | National output and capacity in 24 countries | Median 0.93 times the model | Passed; four countries below 0.6 |
| Solar cost | Average cost of new plants in 2024 and 2025 | 2025 averages inside our range (13 or 16 countries); with those of 2024 planting leads in 15 or 17 | Passed for 2025, outside the range for Africa in 2024 |

| Part of the study | Checked against | Result | Status |
| --- | --- | --- | --- |
| Power displaced by solar | Changes in 71 countries since 2000, each country left out in turn | 1.5 times the average intensity (0.8 to 2.5); 1.3 to 1.8 when countries are left out | Passed; too few data for dry countries alone |
| Value of timber | Prices of traded wood, limited by national demand | Planting leads in 24 or 30 countries if only wood is credited; solar would sell its power at a profit above a median USD 42 per MWh | Result depends on what is credited; reported in the main text |
| Planting cost | A published cost model of 239 projects, read by income per head, 36 countries | Mapped cost 1.49 times (1.37 to 1.65); 34 of 36 within a factor of two; rank correlation 0.25; at the published level planting leads in 13 or 15 countries | Passed in the median; weak as a ranking of countries |
| Value of land given up | World Bank wealth accounts (29 countries); income from grazing animals; published rents | Median 0.58 times the pasture rent of the wealth accounts (limit 0.5 to 2), but rank correlation only 0.12; 5.6 times grazing income; on free land planting would lead in 21 or 22 countries | Passed in the median, failed as a ranking of countries; results are given for four values of land |
| Plans | Shares chosen without the evidence on which they are scored | Lose 4 to 9%, or up to 14% on the other kind of growth evidence; up to 14 countries lose more than 20% | Passed for the sum, failed for single countries |
| Screening test | Each country left out of the fit | Balanced accuracy 0.99 | Passed; it summarises the model, not the world |
| Main count | Reference case computed a second time with separate code, written from a description of the rules | 12 or 15 countries with the national average factor and 9 or 10 with the official factor, against 13 or 15 and 9 or 11; one country differs; shares of draws within 0.07 | Within the limit of two countries; this tests the calculation, not the inputs |
| Public money | Activity records of official flows, 2009 to 2024; independent record of multilateral finance | Solar money by country agrees in rank (0.83) | Passed for solar; no second source for planting |
| Count for 95 countries | Main count in 37 shared countries, limit 34 | Same option in 33 (mapped) and 29 (conservative) | Failed for both curves in this version (mapped growth had passed with 34 before); the count for 95 countries and the screen are a preliminary screening and no finding |
| Prediction of the leading option from grid and tree carbon | 14 world regions left out in turn, limit 0.8 | Balanced accuracy 0.82 (mapped) and 0.83 (conservative) | Passed; it reproduces our model |
| Growth on wetter and cooler land | 123 to 148 and 61 to 205 groups of plantation records | 1.08 and 1.20; 1.00 and 0.95 times the curves | Limited: mostly commercial stands |
| Survival of species under warming | Planted stands outside the limits of their species | Only 8 sites lie on the hot or dry side, 15 needed; reported as exposure to unsuitable climate, not as failure | Open |
| Certainty for single countries | All field evidence, both sets of curves, with both grid factors | Neither option leads in at least 90% of draws in every case in any country; solar in Jordan and Syria comes closest (86%) | Open for all 38 countries; local data needed |
| Mitigation per dollar of real programmes, trees and solar side by side | No data set found | Not tested | Open |
| Public money at the conditions of its year | Published solar costs of every year from 2010 to 2024; four definitions of planting money; regional solar costs; planting costs; four values of land | Share spent where solar would cut more: 52% or 29% with mapped land values, 58% or 54% with wealth accounts, 55% or 48% with grazing values, 14% or 9% on free land | No clear verdict; the range is reported and the earlier statement withdrawn |
| Loss terms that might overlap | Observed loss alone, climate term alone, sum of the two, no failure of whole plantings (reference: larger of the two, 13 and 15) | 14 and 18; 13 and 15; 11 and 14; 15 and 19 with observed loss alone and no failure | Passed for mapped growth; conservative count is sensitive; reported in the main text |

| Part of the study | Checked against | Result | Status |
|---|---|---|---|
| Conversion of darkening to $CO_2$ | Separate code from basic physics, limit 0.8 to 1.25 | Median 0.97 times the penalty used, 0.89 to 1.04 across 38 countries | Passed; this tests the calculation, not the convention |
| Tree growth, third route | Laser heights of planted stands at least 20 years old, six countries, three ways from height to biomass | 0.67 (0.29 to 1.54) times mapped and 0.62 (0.42 to 0.73) times conservative growth; planting leads in 10 or 5 countries with it | Passed for mapped growth; conservative growth lies just above it |
| Rain limit of 400 mm | Seeded sites and planted trees above and below the limit; counts with other limits | Failure 18% under and 5% above 400 mm, difference 14 points (minus 4 to 19); planted trees not shorter below the limit; planting leads in 10 to 12 or 10 to 13 countries for limits from 250 to 600 mm (accounting of version 1.7) | Limit not supported and called an assumption; the count hardly depends on it |
| Wind output | National output and capacity in 14 countries, limit 0.85 to 1.15 | Median 1.34 (1.11 to 1.74) times the model | Failed; wind raised by this factor in all plans |
| Power displaced by solar, over time | Changes after 2015 predicted from changes before | Slope 0.59 (0.22 to 0.81); error no smaller than without solar and wind; 0.74 without the most extreme 2% | Failed as written; the average fall is supported, single countries are not predicted |
| Income near the land | Map of living conditions in 20 African countries | Medians 0.50 and 0.51; 17 of 20 countries on the same side of average; rank correlation 0.78 | Passed, for Africa only |
| Real planting projects, placebo | Boundaries of 62 projects moved by 12 km, limit 2 percentage points | Median gain 0.1 points (−0.1 to 0.3) | Passed |
| Online tool | Leading option of the main count in at least 36 of 38 countries | 38 of 38 with both curves, with and without the cost of land; 60 of 60 further countries with mapped growth | Passed (same inputs, so a check of the calculation) |
| Real planting projects, gain in trees | Similar land 2 to 30 km around 63 projects | Median 5.3 points more land with trees of 5 m (2.6 to 6.4; 1.3 to 23 with whole countries resampled); eight dry projects 0.2 (−0.1 to 1.0) | Gain found overall; none detected on dry land |
| Real planting projects, balance | Largest difference after weighting at most 0.25 standard deviations | Met in 5 of 63 projects; in the 22 within 0.5 the gain is 2.0 points (0.4 to 5.1) | Failed: the gain is uncertain |
| Real planting projects, before the start | No difference in tree cover before the start, limit 1 percentage point | Median 0.5 points (0.0 to 2.5), mean 5.8, in 42 projects | Passed by the written rule, but 19 projects differ by more than 1 point and hold most of the gain |
| Real planting projects, second sensor | Laser footprints at their exact position, 12 projects | Gain 17 points (7 to 29) and 2.8 m; same sign as the map in 9 of 12 | Supports a gain; few projects, one dry |
| Carbon that arrives inside project boundaries | Share of modelled growth, 1 expected if every hectare were planted and grew as assumed | Laser 13 and 17%, satellite 0.8 and 1.0% (mapped and conservative, median planting or farm tree project) | Failed: far below 1; the reason is unknown, so it does not enter the main count |
| Map inside countries | Leading option of the main count in at least 34 of 38 countries | 38 of 38 with both curves | Passed (a check that the sum of the parts is consistent) |
| Country plans against simple policies | Eight versions of the evidence, each left out in turn; better in at least seven, with and without India | Better than the historical shares, all solar, all planting, cheapest on paper and three questions in 8 of 8; 19% (8 to 29) above the historical shares, or 16% (5 to 27) if every project is fixed in advance; no better than robust shares in every country | Passed inside the model; versions share grids, costs and land |
| Equal accounting for solar, wind and planting | Counts stay within 8 to 13 with both curves | 11 with mapped, 14 with conservative growth in version 1.7; part of the reference case since version 1.8 (13 and 15) | Outside the limit: by the rule it leads the main text |

| Part of the study | Checked against | Result | Status |
| --- | --- | --- | --- |
| Independent route to the matched count | Code for the yearly flows of solar and trees (matched18.py) gives the same reference count as the step-by-step code | Same results in all 38 countries | Passed (checks the code, not nature) |
| Three questions, forced answer | World regions left out, balanced accuracy of at least 0.8 | 0.80; 75 of 95 countries | Just met (repeats our model, validates nothing) |
| Screen that may decline to answer | Answers in at least 60% of 95 countries, at least 95% right | Answers in 54%, 98% right; curves disagree in 14% of its answers and 18% of the others | Failed one of three limits: a first screen only |
| Solar or wind as the power option | Count with the better of the two | 12 and 14, against 13 and 15 with solar alone | No limit set; one country changes with each curve |
| Completed projects, spending and measured output | At least five projects of each kind | Three solar projects, no tree project | Not possible: stopped by rule |

#### Supplementary Table 6. Field sites with measured tree biomass

The 21 sites used for the main growth adjustment. Ratios are observed divided by predicted biomass at the age of the stand; one site has no value on the map of mapped growth. Thirteen sites hold only stands that are independent of the plantation records, seven hold only plantation records, and Banthra near Lucknow holds both. Fourteen sites therefore enter the test with independent stands and eight the test with plantation records. Sources and links for each stand are in the data package.

| Site | Country | Kind | Stands | Aridity index | Age (years) | Ratio, mapped | Ratio, conservative |
| --- | --- | --- | --- | --- | --- | --- | --- |
| Plantation records, 26.9° S, 151.8° E | Australia | Ordinary stand | 2 | 0.57 | 30 | | 1.05 |
| Plantation records, 33.6° N, 116.9° E | China | Ordinary stand | 1 | 0.59 | 17 | 1.46 | 1.23 |
| Plantation records, 34.1° N, 109.4° E | China | Ordinary stand | 1 | 0.62 | 21 | 0.92 | 1.01 |
| Plantation records, 34.7° N, 108.1° E | China | Ordinary stand | 3 | 0.63 | 30 | 0.87 | 1.17 |
| Plantation records, 23.1° N, 69.5° E | India | Ordinary stand | 1 | 0.24 | 15 | 2.31 | 4.29 |
| Plantation records, 25.1° N, 83.2° E | India | Ordinary stand | 1 | 0.62 | 30 | 0.42 | 0.61 |
| Kurukshetra | India | Ordinary stand | 1 | 0.53 | 6 | 10.77 | 2.72 |
| Kibwezi | Kenya | Ordinary stand | 1 | 0.37 | 11 | 0.98 | 2.36 |
| Tiva | Kenya | Ordinary stand | 1 | 0.52 | 14 | 0.69 | 1.53 |
| Pesqueria | Mexico | Ordinary stand | 1 | 0.38 | 6 | 0.47 | 0.95 |
| Maamora | Morocco | Ordinary stand | 1 | 0.38 | 5 | 0.59 | 1.20 |
| Plantation records, 19.0° S, 32.6° E | Zimbabwe | Ordinary stand | 3 | 0.49 | 25 | 0.70 | 1.34 |
| Petrolina | Brazil | Research trial | 3 | 0.36 | 4 | 0.19 | 0.53 |
| Gonse | Burkina Faso | Research trial | 2 | 0.33 | 8 | 0.20 | 0.31 |
| Sudanian zone | Cameroon | Research trial | 3 | 0.56 | 5 | 0.71 | 1.08 |
| Banthra | India | Research trial | 4 | 0.59 | 25 | 1.03 | 1.42 |
| Kere | India | Research trial | 1 | 0.35 | 7 | 0.21 | 0.28 |
| Mettupalayam | India | Research trial | 1 | 0.47 | 6 | 0.38 | 0.64 |
| Bandia | Senegal | Research trial | 1 | 0.22 | 9 | 0.35 | 0.52 |

| Site | Country | Kind | Stands | Aridity index | Age (years) | Ratio, mapped | Ratio, conservative |
|---|---|---|---|---|---|---|---|
| Khor Donia | Sudan | Research trial | 2 | 0.32 | 10 | 0.06 | 0.14 |
| Shinyanga | Tanzania | Research trial | 2 | 0.43 | 7 | 1.32 | 2.60 |

#### Supplementary Table 7. All low- and middle-income countries

Share of draws in which planting leads, and median net benefit of planting (Mt $CO_2e$) and $CO_2$ avoided by solar for USD 1 billion, on all forest-capable open land (Extended Data Fig. 8). Planting leads if its share is above 50%, in 60 countries with mapped and 59 with conservative growth. This count missed our test against the reference case (the same option in 33 and 29 of 37 shared countries; limit 34) and is a preliminary screening only. Results by climate and all inputs are in the data package. For dryland countries the main count (Supplementary Table 4) takes precedence, and the last column gives the plan of the main study. For the 60 other countries it follows both curves of this wider count and is a first screen only.

| Country | Dry land (%) | Wetter (%) | Beyond 35° (%) | Planting leads, mapped (%) | Planting leads, conservative (%) | Planting, mapped (Mt) | Planting, conservative (Mt) | Solar (Mt) | Case |
|---|---|---|---|---|---|---|---|---|---|
| Afghanistan | 21 | 0 | 79 | 2.8 | 20.3 | -9.3 | -4.7 | 1.8 | Leans to power |
| Algeria | 1 | 0 | 99 | 52.2 | 42.4 | 14.9 | 11.6 | 14.0 | Leans to power |
| Angola | 27 | 73 | 0 | 98.3 | 85.2 | 35.1 | 14.0 | 3.5 | Leans to restoration |
| Argentina | 48 | 43 | 9 | 73.5 | 54.3 | 15.0 | 8.9 | 7.9 | Leans to restoration |
| Armenia | 0 | 0 | 100 | 35.8 | 30.6 | -1.5 | -3.2 | 4.3 | Leans to power |
| Azerbaijan | 0 | 0 | 100 | 54.1 | 36.1 | 14.1 | 6.9 | 12.3 | Evidence first |
| Bangladesh | 0 | 100 | 0 | 32.1 | 53.1 | 9.5 | 14.9 | 13.9 | Evidence first |
| Belize | 0 | 100 | 0 | 100.0 | 99.3 | 77.5 | 33.4 | 3.0 | Leans to restoration |
| Benin | 65 | 35 | 0 | 37.1 | 42.5 | 9.2 | 11.3 | 14.1 | Evidence first |
| Bhutan | 5 | 95 | 0 | 76.2 | 95.9 | 5.4 | 19.9 | -0.4 | Leans to restoration |
| Bolivia | 21 | 79 | 0 | 97.0 | 73.7 | 54.9 | 20.1 | 10.5 | Leans to restoration |
| Botswana | 100 | 0 | 0 | 23.5 | 12.3 | 4.1 | -3.0 | 23.4 | Leans to power |
| Brazil | 11 | 89 | 0 | 98.9 | 85.3 | 35.2 | 11.6 | 1.9 | Leans to restoration |
| Burkina Faso | 100 | 0 | 0 | 32.5 | 38.7 | 4.3 | 8.0 | 14.4 | Evidence first |
| Burundi | 2 | 98 | 0 | 97.9 | 86.5 | 30.4 | 13.6 | 4.0 | Leans to restoration |
| Cameroon | 25 | 75 | 0 | 68.3 | 81.0 | 10.8 | 16.0 | 5.6 | Leans to restoration |
| Central African Republic | 11 | 89 | 0 | 97.0 | 98.2 | 21.3 | 24.5 | -1.5 | Leans to restoration |
| Chad | 95 | 5 | 0 | 26.2 | 39.5 | 5.1 | 11.4 | 16.3 | Leans to power |

| Country | Dry land (%) | Wetter (%) | Beyond 35° (%) | Planting leads, mapped (%) | Planting leads, conservative (%) | Planting, mapped (Mt) | Planting, conservative (Mt) | Solar (Mt) | Case |
|---|---|---|---|---|---|---|---|---|---|
| China | 9 | 50 | 42 | 43.3 | 26.8 | 8.8 | 5.5 | 10.3 | Leans to power |
| Colombia | 0 | 100 | 0 | 87.7 | 86.9 | 16.5 | 15.6 | 4.4 | Leans to restoration |
| Costa Rica | 0 | 100 | 0 | 100.0 | 100.0 | 18.6 | 13.0 | -0.5 | Leans to restoration |
| Côte d'Ivoire | 21 | 79 | 0 | 45.8 | 61.6 | 7.7 | 12.5 | 8.8 | Evidence first |
| Democratic Republic of the Congo | 1 | 99 | 0 | 99.5 | 99.0 | 17.7 | 14.1 | -0.4 | Leans to restoration |
| Dominican Republic | 26 | 74 | 0 | 73.2 | 22.4 | 21.1 | 7.9 | 13.6 | Evidence first |
| Ecuador | 31 | 69 | 0 | 99.9 | 95.5 | 61.5 | 20.3 | 2.7 | Leans to restoration |
| El Salvador | 0 | 100 | 0 | 99.5 | 97.5 | 35.7 | 22.6 | 2.3 | Leans to restoration |
| Equatorial Guinea | 0 | 100 | 0 | 28.4 | 77.9 | 7.2 | 22.3 | 12.0 | Evidence first |
| Eritrea | 100 | 0 | 0 | 37.9 | 27.0 | 6.4 | -0.4 | 16.7 | Leans to power |
| Eswatini | 80 | 20 | 0 | 98.3 | 77.7 | 32.9 | 8.8 | 2.0 | Leans to restoration |
| Ethiopia | 62 | 38 | 0 | 98.2 | 91.8 | 40.6 | 20.2 | -0.6 | Robust restoration |
| Gabon | 0 | 100 | 0 | 60.7 | 78.8 | 11.2 | 16.8 | 8.7 | Leans to restoration |
| Georgia | 0 | 0 | 100 | 32.9 | 48.2 | -2.9 | 1.5 | 2.1 | Leans to power |
| Ghana | 70 | 30 | 0 | 43.4 | 53.1 | 8.7 | 12.2 | 10.9 | Evidence first |
| Guatemala | 0 | 100 | 0 | 91.2 | 75.8 | 20.5 | 11.4 | 5.6 | Leans to restoration |
| Guinea | 19 | 81 | 0 | 98.2 | 92.5 | 33.2 | 19.1 | 3.8 | Leans to restoration |
| Guinea-Bissau | 0 | 100 | 0 | 79.2 | 61.0 | 32.8 | 20.5 | 15.9 | Leans to restoration |
| Haiti | 7 | 93 | 0 | 98.3 | 78.7 | 60.8 | 24.6 | 13.6 | Leans to restoration |
| Honduras | 6 | 94 | 0 | 88.7 | 90.2 | 19.3 | 19.6 | 6.4 | Leans to restoration |
| India | 28 | 72 | 0 | 54.0 | 46.3 | 18.0 | 15.1 | 16.2 | Leans to power |
| Indonesia | 3 | 97 | 0 | 54.0 | 61.4 | 17.6 | 20.4 | 16.0 | Leans to restoration |
| Iran | 17 | 0 | 83 | 2.7 | 18.6 | -12.1 | -1.7 | 14.8 | Leans to power |
| Iraq | 0 | 0 | 100 | 0.0 | 17.2 | -24.7 | -4.9 | 15.9 | Leans to power |
| Jamaica | 5 | 95 | 0 | 91.1 | 62.0 | 35.4 | 17.0 | 13.5 | Leans to restoration |
| Kazakhstan | 0 | 0 | 100 | 2.9 | 6.7 | -17.9 | -13.6 | 15.6 | Leans to power |

| Country | Dry land (%) | Wetter (%) | Beyond 35° (%) | Planting leads, mapped (%) | Planting leads, conservative (%) | Planting, mapped (Mt) | Planting, conservative (Mt) | Solar (Mt) | Case |
|---|---|---|---|---|---|---|---|---|---|
| Kenya | 74 | 26 | 0 | 96.5 | 81.9 | 32.1 | 11.7 | 1.5 | Leans to restoration |
| Kyrgyzstan | 0 | 0 | 100 | 0.5 | 16.4 | -41.0 | -22.6 | 2.1 | Leans to power |
| Laos | 0 | 100 | 0 | 92.9 | 80.1 | 16.6 | 9.7 | 4.3 | Leans to restoration |
| Lebanon | 56 | 44 | 0 | 0.9 | 29.2 | -2.4 | 5.4 | 10.5 | Leans to power |
| Lesotho | 60 | 40 | 0 | 48.0 | 82.5 | -1.3 | 18.2 | -0.7 | Leans to restoration |
| Liberia | 0 | 100 | 0 | 86.2 | 94.5 | 19.8 | 28.6 | 7.3 | Leans to restoration |
| Libya | 100 | 0 | 0 | 8.2 | 8.5 | -20.8 | -19.8 | 21.3 | Leans to power |
| Madagascar | 10 | 90 | 0 | 94.8 | 62.0 | 54.7 | 17.0 | 11.4 | Leans to restoration |
| Malawi | 55 | 45 | 0 | 99.7 | 94.0 | 38.5 | 14.0 | 0.3 | Leans to restoration |
| Malaysia | 0 | 100 | 0 | 47.9 | 86.0 | 13.2 | 31.9 | 13.5 | Evidence first |
| Mali | 99 | 1 | 0 | 57.9 | 38.9 | 16.5 | 7.9 | 12.2 | Leans to power |
| Mexico | 65 | 35 | 0 | 94.6 | 60.6 | 46.9 | 15.6 | 11.7 | Leans to restoration |
| Mongolia | 0 | 0 | 100 | 89.0 | 22.3 | 59.7 | 1.0 | 14.6 | Evidence first |
| Morocco | 55 | 5 | 40 | 65.2 | 65.0 | 24.0 | 24.5 | 14.8 | Evidence first |
| Mozambique | 50 | 50 | 0 | 99.2 | 86.7 | 61.6 | 18.8 | 2.3 | Leans to restoration |
| Myanmar | 18 | 82 | 0 | 91.7 | 70.1 | 42.8 | 19.8 | 11.4 | Leans to restoration |
| Namibia | 100 | 0 | 0 | 40.6 | 46.9 | -2.3 | -0.7 | 0.1 | Leans to power |
| Nepal | 1 | 99 | 0 | 77.0 | 89.0 | 6.8 | 14.6 | -0.5 | Leans to restoration |
| Nicaragua | 1 | 99 | 0 | 91.7 | 92.9 | 20.4 | 20.8 | 6.0 | Leans to restoration |
| Nigeria | 52 | 48 | 0 | 44.4 | 38.1 | 10.0 | 7.6 | 12.1 | Leans to restoration |
| Pakistan | 10 | 68 | 23 | 26.3 | 61.4 | -0.6 | 14.6 | 8.8 | Leans to power |
| Palestine | 100 | 0 | 0 | 0.0 | 34.5 | -37.5 | -0.3 | 11.0 | Leans to power |
| Papua New Guinea | 0 | 100 | 0 | 41.4 | 41.5 | 9.3 | 9.2 | 10.8 | Leans to power |
| Paraguay | 40 | 60 | 0 | 99.2 | 94.3 | 18.1 | 8.2 | -0.5 | Robust restoration |
| Peru | 37 | 63 | 0 | 99.1 | 78.8 | 44.6 | 12.6 | 5.2 | Leans to restoration |
| Philippines | 0 | 100 | 0 | 89.8 | 67.5 | 34.8 | 19.3 | 13.8 | Leans to restoration |
| Republic of the Congo | 0 | 100 | 0 | 80.6 | 60.6 | 28.1 | 17.3 | 13.7 | Leans to restoration |

| Country | Dry land (%) | Wetter (%) | Beyond 35° (%) | Planting leads, mapped (%) | Planting leads, conservative (%) | Planting, mapped (Mt) | Planting, conservative (Mt) | Solar (Mt) | Case |
|---|---|---|---|---|---|---|---|---|---|
| Rwanda | 0 | 100 | 0 | 95.7 | 85.8 | 36.2 | 21.6 | 6.6 | Leans to restoration |
| Senegal | 100 | 0 | 0 | 33.8 | 34.2 | 5.8 | 6.0 | 14.4 | Leans to power |
| Sierra Leone | 0 | 100 | 0 | 99.7 | 100.0 | 19.8 | 31.0 | 0.1 | Leans to restoration |
| Somalia | 100 | 0 | 0 | 72.8 | 61.1 | 26.9 | 19.3 | 14.4 | Leans to power |
| South Africa | 78 | 22 | 0 | 39.6 | 12.6 | 13.3 | 5.7 | 16.6 | Leans to power |
| South Sudan | 56 | 44 | 0 | 27.8 | 27.7 | 9.7 | 9.6 | 16.4 | Leans to power |
| Sri Lanka | 3 | 97 | 0 | 93.8 | 81.6 | 29.3 | 18.6 | 9.5 | Leans to restoration |
| Sudan | 100 | 0 | 0 | 82.4 | 56.8 | 34.2 | 8.5 | 4.3 | Leans to restoration |
| Suriname | 0 | 100 | 0 | 91.8 | 90.1 | 21.2 | 19.6 | 7.5 | Leans to restoration |
| Syria | 26 | 8 | 67 | 11.8 | 29.2 | 1.5 | 8.1 | 16.5 | Leans to power |
| Tajikistan | 0 | 0 | 100 | 5.0 | 21.4 | -9.6 | -5.5 | 0.9 | Leans to power |
| Tanzania | 64 | 36 | 0 | 89.0 | 59.9 | 35.9 | 12.4 | 8.4 | Leans to restoration |
| Thailand | 19 | 81 | 0 | 71.5 | 47.4 | 20.9 | 11.8 | 12.4 | Evidence first |
| The Gambia | 100 | 0 | 0 | 21.9 | 31.4 | -3.1 | 3.3 | 17.9 | Leans to power |
| Timor-Leste | 9 | 91 | 0 | 91.4 | 77.0 | 46.1 | 29.0 | 17.2 | Leans to restoration |
| Togo | 19 | 81 | 0 | 54.8 | 71.3 | 12.3 | 20.5 | 10.2 | Leans to restoration |
| Tunisia | 0 | 0 | 100 | 15.9 | 49.4 | -4.7 | 12.1 | 12.3 | Leans to power |
| Türkiye | 0 | 0 | 100 | 11.6 | 23.4 | -4.8 | 0.1 | 9.9 | Leans to power |
| Uganda | 10 | 90 | 0 | 98.7 | 94.0 | 37.6 | 21.2 | 0.3 | Leans to restoration |
| Uzbekistan | 0 | 0 | 100 | 0.4 | 2.8 | -9.9 | -5.5 | 24.1 | Leans to power |
| Venezuela | 13 | 87 | 0 | 98.3 | 89.8 | 27.3 | 12.7 | 2.2 | Leans to restoration |
| Viet Nam | 1 | 99 | 0 | 73.2 | 72.8 | 14.4 | 14.1 | 8.7 | Leans to restoration |
| Zambia | 56 | 44 | 0 | 99.2 | 90.2 | 48.9 | 17.2 | 1.8 | Leans to restoration |
| Zimbabwe | 100 | 0 | 0 | 77.2 | 41.5 | 32.5 | 3.8 | 8.3 | Leans to restoration |

#### Supplementary Table 8. Public money for planting and forestry

Commitments of 2009 to 2024 in million USD (constant prices of the source) and the share that went to countries where solar would have cut more emissions, at the solar cost and grid of the year of commitment. Two numbers refer to mapped and conservative growth; for all 95 countries both rest on the wider count, which missed our test, and are shown for orientation only. Where a source gives no value of land, the map is used. A project can fall under several definitions.

| Group | Definition | Years | USD million | Mapped land value (%) | Land from wealth accounts (%) | Land at grazing value (%) | Land free (%) | Regional solar costs (%) |
|---|---|---|---|---|---|---|---|---|
| 38 dry | All planting and forestry | 2009 to 2024 | 2,112 | 52 / 29 | 58 / 54 | 55 / 48 | 14 / 9 | 48 / 36 |
| 38 dry | All planting and forestry | 2015 to 2024 | 1,665 | 58 / 35 | 58 / 54 | 54 / 47 | 16 / 11 | 54 / 45 |
| 38 dry | All planting and forestry | 2020 to 2024 | 788 | 60 / 47 | 57 / 57 | 50 / 43 | 19 / 20 | 50 / 45 |
| 38 dry | Planting named in the title | 2009 to 2024 | 344 | 48 / 47 | 46 / 48 | 33 / 46 | 22 / 34 | 48 / 46 |
| 38 dry | Planting named in the title | 2015 to 2024 | 288 | 54 / 54 | 51 / 54 | 37 / 52 | 23 / 38 | 54 / 52 |
| 38 dry | Planting named in the title | 2020 to 2024 | 203 | 72 / 72 | 68 / 72 | 47 / 69 | 27 / 50 | 71 / 69 |
| 38 dry | Mitigation is an aim | 2009 to 2024 | 1,366 | 68 / 39 | 75 / 71 | 71 / 63 | 13 / 12 | 62 / 50 |
| 38 dry | Mitigation is an aim | 2015 to 2024 | 1,113 | 75 / 48 | 73 / 69 | 69 / 60 | 16 / 15 | 68 / 61 |
| 38 dry | Mitigation is an aim | 2020 to 2024 | 622 | 68 / 54 | 66 / 66 | 58 / 51 | 20 / 23 | 57 / 53 |
| 38 dry | Mitigation is the main aim | 2009 to 2024 | 438 | 37 / 27 | 63 / 56 | 53 / 53 | 16 / 16 | 37 / 27 |
| 38 dry | Mitigation is the main aim | 2015 to 2024 | 317 | 52 / 37 | 51 / 41 | 37 / 37 | 23 / 22 | 50 / 38 |
| 38 dry | Mitigation is the main aim | 2020 to 2024 | 231 | 52 / 44 | 52 / 46 | 34 / 42 | 19 / 27 | 52 / 42 |
| All 95 | All planting and forestry | 2009 to 2024 | 7,150 | 24 / 30 | 34 / 42 | 33 / 38 | 15 / 12 | 23 / 30 |
| All 95 | Planting named in the title | 2009 to 2024 | 1,441 | 47 / 47 | 47 / 50 | 47 / 45 | 47 / 43 | 47 / 47 |
| All 95 | Mitigation is an aim | 2009 to 2024 | 3,087 | 14 / 15 | 36 / 40 | 33 / 34 | 10 / 6 | 13 / 17 |
| All 95 | Mitigation is the main aim | 2009 to 2024 | 1,019 | 15 / 15 | 27 / 31 | 27 / 24 | 11 / 4 | 14 / 14 |

With planting costs 30% lower or higher, the shares for all planting and forestry in the 38 countries are 48 / 20% and 53 / 40%.

#### Supplementary Table 9. Country plans

Case of each country, and how far the evidence agrees. Agreement, share of the 144 combinations in which the option named by the case leads (for evidence first, the option that leads more often): strong from 90%, moderate from two thirds, weak below; none, no eligible land. Power, from the share of draws in which solar does better than wind. Results for USD 1 billion over 30 years are medians. Two values are for mapped and conservative growth. Trees ahead, share of forest-capable dryland on which planting does more than solar with both curves. The mix limits the largest loss over eight versions of the evidence; it uses the best land first and respects the size of the grid, so it can differ from what does best on average land (Somalia, Mali and Chad). All values are in Supplementary Data 1.

| Country | Case | Agreement (%) | Power | Solar / wind (Mt) | Trees, mapped / conservative (Mt) | Trees ahead (% of land) | Mix: power / trees (%) |
|---|---|---|---|---|---|---|---|
| Ethiopia | Robust restoration | 94.4, strong | wind | -0.6 / 0.1 | 33.8 / 24.1 | 83 | 0 / 100 |

| Country | Case | Agreement (%) | Power | Solar / wind (Mt) | Trees, mapped / conservative (Mt) | Trees ahead (% of land) | Mix: power / trees (%) |
|---|---|---|---|---|---|---|---|
| Paraguay | Robust restoration | 43.8, weak | wind | -0.5 / 0.2 | 9.3 / 6.5 | 80 | 0 / 100 |
| Eswatini | Leans to restoration | 55.6, weak | solar | 2.1 / 1.3 | 33.5 / 11.1 | 100 | 43 / 57 |
| Kenya | Leans to restoration | 93.1, strong | solar, compare wind | 1.5 / 1.4 | 43.1 / 15.8 | 96 | 0 / 100 |
| Lesotho | Leans to restoration | 77.8, moderate | wind | -0.7 / 0.1 | 15.1 / 28.2 | 100 | 0 / 100 |
| Mexico | Leans to restoration | 84.7, moderate | solar, compare wind | 12.5 / 10.8 | 33.4 / 19.4 | 71 | 52 / 48 |
| Nigeria | Leans to restoration | 29.9, weak | solar | 10.6 / 5.1 | 11.0 / 14.1 | 52 | 57 / 43 |
| Sudan | Leans to restoration | 59.7, weak | solar, compare wind | 3.5 / 3.0 | 37.7 / 7.6 | 72 | 0 / 100 |
| Tanzania | Leans to restoration | 48.6, weak | solar | 8.6 / 2.8 | 29.7 / 18.0 | 78 | 0 / 100 |
| Zambia | Leans to restoration | 51.4, weak | solar | 2.2 / 1.1 | 31.5 / 18.4 | 83 | 0 / 100 |
| Zimbabwe | Leans to restoration | 47.2, weak | solar | 9.9 / 6.3 | 44.0 / 13.4 | 57 | 28 / 72 |
| Benin | Evidence first | 72.2, moderate | solar | 14.8 / 5.0 | 8.2 / 17.0 | 10 | 52 / 48 |
| Burkina Faso | Evidence first | 72.9, moderate | solar | 14.7 / 8.0 | 5.2 / 26.0 | 7 | 46 / 54 |
| Morocco | Evidence first | 54.2, weak | wind, compare solar | 15.5 / 17.0 | 13.8 / 22.6 | 58 | 91 / 9 |
| Yemen | Evidence first | 60.4, weak | solar (no wind data) | 17.0 / none | 18.8 / 6.4 | 8 | 91 / 9 |
| Afghanistan | Leans to power | 91.7, strong | wind | 2.3 / 3.4 | 1.4 / 2.7 | 40 | 78 / 22 |
| Algeria | Leans to power | 96.5, strong | solar, compare wind | 17.1 / 14.0 | 2.0 / 3.3 | 16 | 92 / 8 |
| Botswana | Leans to power | 91.7, strong | solar | 24.2 / 16.8 | 11.3 / -3.7 | 0 | 98 / 2 |
| Chad | Leans to power | 100, strong | solar | 17.6 / 13.5 | 2.4 / 5.9 | 12 | 42 / 58 |
| Eritrea | Leans to power | 100, strong | solar (no wind data) | 16.4 / none | 0.1 / -10.0 | 0 | 100 / 0 |
| Gambia | Leans to power | 100, strong | solar | 17.7 / 6.6 | -5.9 / 9.8 | 3 | 74 / 26 |
| India | Leans to power | 100, strong | solar | 15.8 / 9.2 | 7.0 / 11.6 | 42 | 98 / 2 |
| Iran | Leans to power | 97.9, strong | solar | 16.4 / 6.6 | -8.6 / 8.8 | 8 | 98 / 2 |
| Iraq | Leans to power | 100, strong | solar | 16.6 / 12.3 | -16.1 / -1.1 | 0 | 100 / 0 |
| Jordan | Leans to power | 100, strong | solar | 13.9 / 8.3 | -19.6 / -8.0 | 0 | 100 / 0 |
| Lebanon | Leans to power | 100, strong | solar | 9.0 / 4.0 | -9.7 / -0.3 | 2 | 96 / 4 |
| Libya | Leans to power | 100, strong | solar | 24.0 / 15.7 | 1.9 / -3.6 | 0 | 100 / 0 |
| Mali | Leans to power | 86.1, moderate | solar | 14.9 / 10.9 | 11.5 / 5.9 | 27 | 0 / 100 |
| Namibia | Leans to power | 90.3, strong | wind, compare solar | 0.2 / 0.5 | -2.8 / -0.3 | 27 | 65 / 35 |
| Niger | Leans to power | 97.9, strong | solar | 20.0 / 15.1 | -9.6 / 4.2 | 0 | 99 / 1 |
| Pakistan | Leans to power | 85.4, moderate | solar | 8.1 / 6.2 | 6.4 / 6.6 | 35 | 97 / 3 |
| Palestine | Leans to power | 100, strong | solar | 10.0 / 5.8 | -44.5 / -6.9 | 0 | 99 / 1 |
| Senegal | Leans to power | 91.7, strong | solar | 14.5 / 7.7 | 1.4 / 9.7 | 20 | 61 / 39 |

| Country | Case | Agreement (%) | Power | Solar / wind (Mt) | Trees, mapped / conservative (Mt) | Trees ahead (% of land) | Mix: power / trees (%) |
| --- | --- | --- | --- | --- | --- | --- | --- |
| Somalia | Leans to power | 87.5, moderate | wind, compare solar | 14.0 / 17.5 | 16.8 / 11.9 | 81 | 6 / 94 |
| South Africa | Leans to power | 56.9, weak | solar, compare wind | 18.3 / 16.2 | 12.3 / 10.7 | 35 | 46 / 54 |
| South Sudan | Leans to power | 100, strong | solar (no wind data) | 16.5 / none | 8.5 / 7.7 | 17 | 78 / 22 |
| Syria | Leans to power | 100, strong | solar | 17.0 / 13.0 | -8.8 / -1.4 | 1 | 100 / 0 |
| Tunisia | Leans to power | 93.1, strong | wind, compare solar | 12.8 / 14.5 | -23.7 / 10.0 | 5 | 90 / 10 |
| Cabo Verde | Power, no land to plant | none | solar (no wind data) | 13.6 / none | none | none | none |
| Djibouti | Power, no land to plant | none | solar | 13.7 / 8.9 | none | none | none |
| Egypt | Power, no land to plant | none | solar | 17.3 / 11.0 | none | none | none |
| Mauritania | Power, no land to plant | none | solar, compare wind | 15.9 / 13.5 | none | none | none |

### Supplementary Table 10. Options in each country

Mt $CO_2e$ per USD 1 billion over 30 years. Solar, wind and rain-fed planting, medians of 1,000 draws on average land; assisted regrowth, median over the eight versions of the evidence behind the plans; trees on treated or desalinated water, dry land only, medians of 1,000 draws with the accounting of rain-fed planting. None, no result because land, water or data are missing.

| Country | Solar | Wind | Planting, mapped | Planting, conservative | Assisted regrowth | Trees, treated wastewater | Trees, desalinated water |
|---|---|---|---|---|---|---|---|
| Afghanistan | 2.3 | 3.4 | 1.4 | 2.7 | 1.2 | -0.7 | none |
| Algeria | 17.1 | 14.0 | 2.0 | 3.3 | -0.9 | -1.7 | -0.5 |
| Benin | 14.8 | 5.0 | 8.2 | 17.0 | 12.8 | none | none |
| Botswana | 24.2 | 16.8 | 11.3 | -3.7 | -1.5 | -1.9 | none |
| Burkina Faso | 14.7 | 8.0 | 5.2 | 26.0 | 1.7 | none | none |
| Cabo Verde | 12.4 | none | none | none | none | none | none |
| Chad | 17.6 | 13.5 | 2.4 | 5.9 | 1.6 | -1.9 | none |
| Djibouti | 12.4 | 8.9 | none | none | none | none | none |
| Egypt | 15.7 | 11.0 | none | none | none | -1.7 | -0.5 |
| Eritrea | 16.4 | none | 0.1 | -10.0 | 1.6 | none | none |
| Eswatini | 2.1 | 1.3 | 33.5 | 11.1 | 5.5 | none | none |
| Ethiopia | -0.6 | 0.1 | 33.8 | 24.1 | 10.8 | 0.4 | none |
| Gambia | 17.7 | 6.6 | -5.9 | 9.8 | -7.2 | none | none |
| India | 15.8 | 9.2 | 7.0 | 11.6 | 6.1 | -0.2 | -0.2 |
| Iran | 16.4 | 6.6 | -8.6 | 8.8 | -6.3 | -1.6 | -0.5 |
| Iraq | 16.6 | 12.3 | -16.1 | -1.1 | 1.8 | -1.8 | none |
| Jordan | 13.9 | 8.3 | -19.6 | -8.0 | -2.0 | -1.7 | -0.5 |
| Kenya | 1.5 | 1.4 | 43.1 | 15.8 | 7.4 | 0.1 | -0.4 |
| Lebanon | 9.0 | 4.0 | -9.7 | -0.3 | -2.9 | none | none |
| Lesotho | -0.7 | 0.1 | 15.1 | 28.2 | 19.1 | none | none |
| Libya | 24.0 | 15.7 | 1.9 | -3.6 | -4.7 | -2.0 | -0.5 |
| Mali | 14.9 | 10.9 | 11.5 | 5.9 | 1.1 | -1.6 | none |
| Mauritania | 14.5 | 13.5 | none | none | none | none | none |
| Mexico | 12.5 | 10.8 | 33.4 | 19.4 | 13.6 | -0.2 | -0.3 |
| Morocco | 15.5 | 17.0 | 13.8 | 22.6 | 0.5 | -1.7 | -0.5 |
| Namibia | 0.2 | 0.5 | -2.8 | -0.3 | -15.0 | -1.0 | -0.5 |
| Niger | 20.0 | 15.1 | -9.6 | 4.2 | -14.0 | -1.8 | none |
| Nigeria | 10.6 | 5.1 | 11.0 | 14.1 | 0.6 | none | none |
| Pakistan | 8.1 | 6.2 | 6.4 | 6.6 | 14.0 | -1.2 | -0.4 |
| Palestine | 10.0 | 5.8 | -44.5 | -6.9 | -3.9 | -0.9 | -0.4 |
| Paraguay | -0.5 | 0.2 | 9.3 | 6.5 | 1.5 | none | none |
| Senegal | 14.5 | 7.7 | 1.4 | 9.7 | -1.3 | -1.3 | -0.5 |
| Somalia | 14.0 | 17.5 | 16.8 | 11.9 | 7.5 | none | none |
| South Africa | 18.3 | 16.2 | 12.3 | 10.7 | 3.7 | -1.0 | -0.4 |
| South Sudan | 16.5 | none | 8.5 | 7.7 | 2.2 | none | none |
| Sudan | 3.5 | 3.0 | 37.7 | 7.6 | 2.0 | -1.1 | none |
| Syria | 17.0 | 13.0 | -8.8 | -1.4 | -0.4 | -1.7 | -0.4 |
| Tanzania | 8.6 | 2.8 | 29.7 | 18.0 | 5.3 | none | none |

| Country | Solar | Wind | Planting, mapped | Planting, conservative | Assisted regrowth | Trees, treated wastewater | Trees, desalinated water |
|---|---|---|---|---|---|---|---|
| Tunisia | 12.8 | 14.5 | -23.7 | 10.0 | -6.8 | -1.6 | -0.4 |
| Yemen | 17.0 | none | 18.8 | 6.4 | 1.1 | -1.9 | -0.6 |
| Zambia | 2.2 | 1.1 | 31.5 | 18.4 | 25.2 | none | none |
| Zimbabwe | 9.9 | 6.3 | 44.0 | 13.4 | -3.9 | none | none |

### Supplementary Table 11. Policies compared

Ways to spend the same money in 38 countries, each chosen without the version of the evidence in which it is scored. Mitigation and loss against the best plan with hindsight, median and range over eight versions of the evidence. Gain of the country plan, with the range over versions and, in brackets, the 90% interval from resampling countries. All values are from the model; they compare ways of choosing and do not predict what programmes would deliver. In this first form of the test the kind of option is fixed in advance, and zones and technologies may adapt to the version in which the policy is scored. Further below, every project is fixed in advance (Fig. 6b).

| Budget | Policy | Mitigation (Mt) | Loss (%) | Gain of the country plan (%) | Plan better in |
|---|---|---|---|---|---|
| 1% of GDP | Country plan | 1,558 (1,340 to 1,925) | 5 (3 to 6) | | |
| 1% of GDP | Robust shares everywhere | 1,545 (1,342 to 1,860) | 6 (4 to 9) | 1 (−1 to 4) [0 to 4] | 6 of 8 |
| 1% of GDP | Three questions | 910 (746 to 1,239) | 44 (38 to 48) | 68 (53 to 85) [1 to 177] | 8 of 8 |
| 1% of GDP | All solar | 1,307 (1,254 to 1,359) | 20 (11 to 33) | 19 (7 to 42) [8 to 55] | 8 of 8 |
| 1% of GDP | Historical funding shares | 1,321 (1,211 to 1,487) | 21 (12 to 27) | 19 (8 to 29) [11 to 46] | 8 of 8 |
| 1% of GDP | Lowest cost before adjustments | 563 (323 to 1,055) | 64 (48 to 78) | 170 (83 to 328) [40 to 374] | 8 of 8 |
| 1% of GDP | All planting | 499 (272 to 974) | 68 (52 to 81) | 208 (98 to 409) [58 to 460] | 8 of 8 |
| 1% of GDP, without India | Country plan | 943 (739 to 1,298) | 8 (4 to 9) | | |
| 1% of GDP, without India | Robust shares everywhere | 935 (735 to 1,246) | 9 (5 to 13) | 2 (−1 to 5) [0 to 5] | 6 of 8 |
| 1% of GDP, without India | Three questions | 829 (639 to 1,225) | 18 (13 to 20) | 13 (6 to 16) [−0 to 23] | 8 of 8 |
| 1% of GDP, without India | All solar | 692 (653 to 731) | 32 (18 to 48) | 36 (13 to 77) [22 to 68] | 8 of 8 |
| 1% of GDP, without India | Historical funding shares | 728 (619 to 896) | 31 (19 to 37) | 34 (15 to 45) [22 to 58] | 8 of 8 |
| 1% of GDP, without India | Lowest cost before adjustments | 529 (292 to 1,040) | 44 (26 to 66) | 70 (25 to 168) [29 to 118] | 8 of 8 |
| 1% of GDP, without India | All planting | 464 (241 to 960) | 51 (32 to 72) | 95 (35 to 224) [44 to 162] | 8 of 8 |
| Official money, 2009 to 2024 | Country plan | 541 (421 to 703) | 9 (4 to 10) | | |
| Official money, 2009 to 2024 | Robust shares everywhere | 524 (420 to 691) | 12 (8 to 17) | 4 (−1 to 9) [2 to 9] | 7 of 8 |
| Official money, 2009 to 2024 | Three questions | 452 (368 to 548) | 23 (16 to 38) | 20 (9 to 46) [1 to 56] | 8 of 8 |
| Official money, 2009 to 2024 | All solar | 393 (367 to 419) | 37 (19 to 46) | 46 (15 to 68) [19 to 114] | 8 of 8 |
| Official money, 2009 to 2024 | Historical funding shares | 419 (381 to 470) | 30 (15 to 42) | 31 (9 to 55) [16 to 84] | 8 of 8 |
| Official money, 2009 to 2024 | Lowest cost before adjustments | 270 (164 to 500) | 51 (34 to 71) | 93 (39 to 212) [20 to 183] | 8 of 8 |
| Official money, 2009 to 2024 | All planting | 253 (149 to 480) | 54 (37 to 74) | 107 (45 to 246) [27 to 207] | 8 of 8 |

Every project fixed in advance, budgets of 1% of GDP, 38 countries. Median and range over eight versions. Per dollar, gain of the plan per dollar that is really spent. Job-years, land and yearly fuel savings are side effects of each policy and no aims. Historical shares, best of each kind: tree money may go to planting or regrowth, power money to solar or wind.

| Policy | Mitigation (Mt) | Loss (%) | Gain of the plan (%) | Per dollar (%) | Money spent (%) | Job-years (million) | Land (Mha) | Fuel (USD bn a year) |
|---|---|---|---|---|---|---|---|---|
| Country plan | 1,506 | 8 (4 to 10) | | | 100 | 2.9 | 5.9 | 2.6 |
| Robust shares everywhere | 1,510 | 8 (5 to 10) | 0 (−1 to 2) | 0 | 100 | 3.0 | 6.6 | 2.5 |
| Three questions | 832 | 48 (43 to 54) | 78 (60 to 95) | 4 | 58 | 2.6 | 6.9 | 1.3 |
| Historical shares, best of each kind | 1,337 | 19 (11 to 29) | 13 (5 to 29) | 8 | 95 | 1.5 | 2.4 | 2.8 |
| Best of solar and wind | 1,311 | 20 (10 to 33) | 15 (4 to 38) | 13 | 98 | 0.8 | 0.1 | 3.4 |
| All solar | 1,308 | 20 (11 to 33) | 15 (4 to 38) | 13 | 98 | 0.8 | 0.1 | 3.4 |
| Historical funding shares | 1,317 | 21 (12 to 27) | 16 (5 to 27) | 9 | 94 | 1.2 | 1.3 | 2.8 |
| Lowest cost before adjustments | 507 | 68 (49 to 80) | 192 (82 to 358) | −21 | 27 | 1.8 | 4.6 | 0.3 |
| All planting | 441 | 72 (53 to 84) | 237 (97 to 457) | −21 | 23 | 1.8 | 4.6 | 0.0 |

What other goals gain when mitigation is given up and plans are chosen inside each version of the evidence (for projects fixed in advance see Fig. 6c and Supplementary Table 14): changes against the best plan of each version, median and range. Share kept is the least share of the best value in every country; mitigation given up is summed over 38 countries.

| Aim | Share kept (%) | Mitigation given up (%) | Land used (%) | Fuel saved (%) | Job-years (%) |
|---|---|---|---|---|---|
| Least land | 97.5 | 2.1 | −23 (−34 to −12) | 5 (1 to 14) | −16 (−19 to −9) |
| Least land | 95 | 4.3 | −34 (−45 to −18) | 6 (1 to 18) | −24 (−28 to −15) |
| Least land | 90 | 8.7 | −49 (−60 to −28) | 7 (−1 to 19) | −36 (−43 to −24) |
| Least land | 85 | 13.1 | −59 (−67 to −36) | 6 (−4 to 18) | −45 (−51 to −31) |
| Least land | 80 | 17.5 | −67 (−74 to −44) | 3 (−7 to 16) | −53 (−58 to −39) |
| Least land | 70 | 26.3 | −78 (−85 to −58) | −3 (−18 to 12) | −66 (−74 to −52) |
| Most fuel saved | 97.5 | 1.1 | −19 (−30 to −10) | 7 (3 to 15) | −12 (−16 to −7) |
| Most fuel saved | 95 | 1.9 | −27 (−38 to −16) | 11 (5 to 21) | −19 (−23 to −11) |
| Most fuel saved | 90 | 3.8 | −38 (−50 to −25) | 17 (9 to 29) | −29 (−34 to −17) |
| Most fuel saved | 85 | 5.7 | −46 (−58 to −33) | 21 (11 to 33) | −36 (−41 to −22) |
| Most fuel saved | 80 | 7.3 | −54 (−64 to −40) | 24 (12 to 37) | −41 (−49 to −26) |
| Most fuel saved | 70 | 10.2 | −64 (−77 to −53) | 27 (14 to 43) | −51 (−60 to −32) |
| Most job-years | 97.5 | 2.1 | 40 (16 to 63) | −10 (−16 to −4) | 20 (12 to 37) |
| Most job-years | 95 | 3.6 | 55 (25 to 102) | −15 (−19 to −7) | 28 (18 to 52) |
| Most job-years | 90 | 5.6 | 75 (38 to 143) | −19 (−27 to −10) | 39 (23 to 68) |
| Most job-years | 85 | 7.2 | 83 (44 to 169) | −21 (−28 to −12) | 43 (26 to 76) |
| Most job-years | 80 | 8.7 | 89 (48 to 183) | −23 (−30 to −13) | 46 (29 to 81) |
| Most job-years | 70 | 11.4 | 96 (53 to 200) | −24 (−33 to −14) | 49 (33 to 88) |

Fixed shares of land or money are poor stand-ins for goals: changes against the best plan (%), median and range.

| Condition | Mitigation | Land used | Fuel saved | Job-years | Money spent |
|---|---|---|---|---|---|
| Half of the eligible land may be used | −8 (−13 to −4) | −29 (−36 to −8) | 13 (6 to 21) | −20 (−30 to −9) | 0 (0 to 0) |
| No land may be used | −20 (−33 to −10) | −98 (−99 to −95) | 33 (14 to 51) | −70 (−81 to −59) | −3 (−4 to −2) |

| Condition | Mitigation | Land used | Fuel saved | Job-years | Money spent |
| --- | --- | --- | --- | --- | --- |
| At least half of the spending to power | −8 (−12 to −4) | −34 (−45 to −30) | 5 (1 to 13) | −24 (−28 to −22) | −3 (−4 to −2) |
| At least half of the spending to trees | −34 (−43 to −29) | 45 (20 to 136) | −60 (−64 to −52) | 18 (8 to 46) | −33 (−38 to −21) |
| At least three quarters of the spending to trees | −46 (−58 to −40) | 68 (33 to 173) | −85 (−86 to −79) | 28 (13 to 51) | −46 (−52 to −40) |

### Supplementary Table 12. What a project must reach

Values at which the leading option changes in the main count, one input at a time, for mapped / conservative growth; none, no such value was found. Growth, multiple of growth in the field sites. Carbon that must arrive, share of planned carbon beyond regrowth if only part is planted (all land paid for) or if stands die after planting. Failure, largest share of plantings that may fail completely. Land, highest value of land in USD per ha a year. Grid, emissions of displaced power in t $CO_2$ per MWh above which solar leads. Solar output, share of the planned mitigation that solar must deliver to keep or take the lead (above 100%, solar would have to do better than planned). Wind, output relative to the national average at which wind equals solar.

| Country | Growth (times) | Carbon, part planted (%) | Carbon, stands died (%) | Failure (%) | Land value | Grid | Solar output (%) | Wind (times) |
|---|---|---|---|---|---|---|---|---|
| Ethiopia | 0.37 / 0.45 | 0 / 0 | 2 / 3 | none | none | none / 0.89 | none | none |
| Paraguay | 0.40 / 0.49 | 0 / 0 | 0 / 0 | none | none | 0.45 / 0.33 | none | none |
| Eswatini | 0.23 / 0.52 | 6 / 19 | 8 / 24 | none / 86 | 6318 / 1924 | 1.53 / 0.53 | 1650 / 523 | 1.60 |
| Kenya | 0.29 / 0.54 | 4 / 10 | 6 / 16 | none / 91 | none / 2257 | 1.52 / 0.58 | 2862 / 1021 | 1.12 |
| Lesotho | 0.17 / 0.10 | 0 / 0 | 4 / 2 | none | none | 0.61 / none | none | none |
| Mexico | 0.51 / 0.76 | 38 / 64 | 39 / 65 | 76 / 57 | 921 / 444 | 1.25 / 0.75 | 264 / 157 | 1.16 |
| Nigeria | 0.99 / 0.91 | 95 / 78 | 96 / 79 | 16 / 41 | 180 / 257 | 0.50 / 0.60 | 105 / 128 | 2.10 |
| Sudan | 0.48 / 0.88 | 9 / 46 | 13 / 55 | 92 / 62 | 1762 / 248 | 1.27 / 0.29 | 1055 / 216 | 1.17 |
| Tanzania | 0.59 / 0.77 | 30 / 49 | 33 / 51 | 80 / 67 | 738 / 400 | 1.09 / 0.70 | 331 / 205 | 3.08 |
| Zambia | 0.35 / 0.48 | 7 / 12 | 10 / 16 | 94 / 90 | 4070 / 2316 | 1.17 / 0.71 | 1410 / 822 | 1.99 |
| Zimbabwe | 0.53 / 0.91 | 24 / 73 | 26 / 76 | 84 / 44 | 722 / 145 | 1.58 / 0.53 | 422 / 137 | 1.57 |
| Benin | 1.30 / 0.93 | none / 86 | none / 87 | none / 33 | 51 / 255 | 0.36 / 0.70 | 55 / 116 | 2.96 |
| Burkina Faso | 1.32 / 0.78 | none / 56 | none / 57 | none / 61 | none / 268 | 0.23 / 1.03 | 35 / 180 | 1.85 |
| Morocco | 1.07 / 0.84 | none / 70 | none / 72 | none / 50 | 25 / 140 | 0.54 / 0.88 | 86 / 143 | 0.92 |
| Yemen | 0.94 / 1.88 | 92 / none | 92 / none | 24 / none | 337 / 25 | 0.67 / 0.26 | 109 / 37 | none |
| Afghanistan | 1.24 / 0.92 | none / 83 | none / 85 | none / 37 | 392 / 886 | 0.10 / 0.16 | 60 / 120 | 0.66 |
| Algeria | 2.06 / 1.88 | none | none | none | none | 0.11 / 0.16 | 12 / 18 | 1.23 |
| Botswana | 1.39 / 2.44 | none | none | none | none | 0.43 / none | 46 / none | 1.44 |
| Chad | 1.75 / 1.53 | none | none | none | none | 0.12 / 0.25 | 13 / 34 | 1.30 |
| Eritrea | 1.40 / 1.84 | none | none | none | none | 0.05 / none | 1 / none | none |
| Gambia | 1.79 / 1.18 | none | none | none | none | none / 0.40 | none / 53 | 2.70 |
| India | 1.50 / 1.20 | none | none | none | 64 / 184 | 0.34 / 0.53 | 43 / 72 | 1.72 |
| Iran | 4.21 / 1.32 | none | none | none | none | none / 0.38 | none / 50 | 2.48 |
| Iraq | 12.69 / 1.96 | none | none | none | none | none | none | 1.35 |
| Jordan | 39.11 / 2.82 | none | none | none | none | none | none | 1.67 |
| Lebanon | 7.07 / 1.71 | none | none | none | none | none / 0.03 | none | 2.22 |
| Libya | 1.97 / 2.51 | none | none | none | none | 0.11 / none | 8 / none | 1.53 |
| Mali | 1.13 / 1.40 | none | none | none | 98 / none | 0.43 / 0.25 | 74 / 38 | 1.37 |
| Namibia | 1.21 / 1.02 | none | none | none | none | none / 0.04 | none | 0.30 |
| Niger | 2.81 / 1.53 | none | none | none | none | none / 0.17 | none / 19 | 1.32 |
| Pakistan | 1.17 / 1.14 | none | none | none | 61 / 74 | 0.29 / 0.30 | 78 / 81 | 1.30 |
| Palestine | 26.20 / 1.44 | none | none | none | none | none | none | 1.71 |
| Senegal | 1.47 / 1.15 | none | none | none | none / 22 | 0.10 / 0.38 | 10 / 63 | 1.88 |
| Somalia | 0.93 / 1.06 | 85 / none | 86 / none | 34 / none | 141 / 68 | 0.63 / 0.46 | 118 / 85 | 0.80 |

| Country | Growth (times) | Carbon, part planted (%) | Carbon, stands died (%) | Failure (%) | Land value | Grid | Solar output (%) | Wind (times) |
| --- | --- | --- | --- | --- | --- | --- | --- | --- |
| South Africa | 1.40 / 1.52 | none | none | none | 306 / 257 | 0.50 / 0.45 | 65 / 58 | 1.13 |
| South Sudan | 1.59 / 1.72 | none | none | none | 157 / 125 | 0.37 / 0.34 | 52 / 46 | none |
| Syria | 6.22 / 2.44 | none | none | none | none | none | none | 1.31 |
| Tunisia | 5.36 / 1.08 | none | none | none | none | none / 0.45 | none / 73 | 0.88 |
| Cabo Verde | none | none | none | none | none | none | none | none |
| Djibouti | none | none | none | none | none | none | none | 1.40 |
| Egypt | none | none | none | none | none | none | none | 1.42 |
| Mauritania | none | none | none | none | none | none | none | 1.07 |

In dry land, trees on treated wastewater would need more carbon at year 30 than the model gives, by these factors, to reach zero / to match solar: Ethiopia 0.9 / 0.6; Kenya 1.0 / 1.6; Mexico 1.1 / 5.9; India 1.1 / 7.4; Afghanistan 1.3 / 2.2; Palestine 1.4 / 4.8; South Africa 1.5 / 8.5; Namibia 1.6 / 1.7; Pakistan 1.7 / 6.0; Senegal 1.7 / 8.9; Iran 2.0 / 10.9; Syria 2.0 / 10.7; Morocco 2.1 / 10.6; Botswana 2.1 / 13.9; Tunisia 2.2 / 9.5; Jordan 2.7 / 13.4; Iraq 2.8 / 15.7; Sudan 2.9 / 6.9; Mali 3.4 / 20.7; Chad 4.1 / 25.8; Niger 4.3 / 28.7; Egypt 4.8 / 25.2; Yemen 4.8 / 28.2; Algeria 4.8 / 30.2; Libya 5.4 / 40.4.

### Supplementary Table 13. Delivered and contracted carbon of World Bank land projects

We searched for completed projects that report both actual spending and measured results. Three solar projects qualified (Mongolia, Morocco and the Maldives) and no tree project, fewer than the five of each kind that we had required, so no comparison per dollar was made. One source gives delivery without spending: a World Bank review of 2020 of the land projects of its BioCarbon Fund lists the emission reductions delivered by 2020 as a share of those first contracted (Syiem, E., Arpac, L. & Khan, S. Insights and Experiences from the BioCarbon Fund Emission Reductions Projects in the Land-Use Sector, World Bank, 2020, Table 1; read through an automatic summary, so check a number before it is used). In the 19 projects with trees the median is 56% (middle half 14 to 95%), and 9 delivered less than half. A contract is not a forecast of growth, and some contracts were reduced or ended early, so this is an example of delivery and no test of our growth curves.

| Country | Project | First contracted (t $CO_2$) | Delivered by 2020 (%) |
| --- | --- | --- | --- |
| Albania | Regeneration | 230,360 | 56 |
| Brazil | Plantar reforestation | 2,264,286 | 100 |
| Brazil | AES Tiete reforestation | 400,000 | 42 |
| China | Watershed management and reforestation | 462,014 | 69 |
| Costa Rica | Agroforestry | 557,940 | 4 |
| Chile | Carbon sink | 850,000 | 46 |
| China | Reforestation | 400,000 | 73 |
| Colombia | Bajo Seco commercial reforestation | 1,222,507 | 100 |
| Colombia | Carbon sink | 246,992 | 0 |
| Colombia | Agroforestry | 120,000 | 0 |
| Democratic Republic of the Congo | Fuelwood and timber plantation | 500,000 | 9 |
| Ethiopia | Humbo assisted natural regeneration | 165,000 | 110 |
| India | Agroforestry | 276,000 | 19 |
| India | Watershed management and reforestation | 150,000 | 90 |
| Kenya | Agricultural carbon (not planting) | 150,000 | 123 |
| Madagascar | Conservation (not planting) | 430,000 | 100 |
| Moldova | Soil conservation | 600,000 | 142 |
| Moldova | Community forestry development | 550,000 | 100 |
| Nicaragua | Reforestation | 174,797 | 82 |
| Niger | Acacia plantations | 500,000 | 21 |
| Uganda | Reforestation | 261,221 | 10 |
| Zambia | Landscape management (not planting) | 265,578 | 100 |

### Supplementary Table 14. What other goals cost in mitigation

Changes against the plan with the most mitigation when every project is fixed on seven versions of the evidence and scored on the eighth (Fig. 6c). Aim, the share of the best mitigation that each country should keep. Medians and ranges over eight versions, 38 countries, budgets of 1% of GDP. Each goal is sought on its own, so the gains do not add up. The loss for fuel and jobs is not above zero in every version, and the ratio for fuel changes sign; it is no price to be used.

| Goal | Aim (%) | Mitigation given up (%) | The same (Mt) | Change in the goal | Ratio |
|---|---|---|---|---|---|
| Land occupied (million ha) | 97.5 | 1.4 (−0.7 to 5.9) | 22 | −1.79; −32% (−33 to −29) | 12 (−7 to 45) t $CO_2e$ per ha spared |
| Land occupied (million ha) | 95 | 3.7 (0.5 to 9.0) | 55 | −2.31; −40% (−43 to −38) | 23 (4 to 53) t $CO_2e$ per ha spared |
| Land occupied (million ha) | 90 | 7.8 (3.6 to 14.0) | 121 | −3.04; −52% (−56 to −50) | 42 (22 to 64) t $CO_2e$ per ha spared |
| Land occupied (million ha) | 85 | 11.9 (7.0 to 18.7) | 184 | −3.56; −61% (−65 to −58) | 57 (31 to 76) t $CO_2e$ per ha spared |
| Land occupied (million ha) | 80 | 16.0 (10.8 to 23.3) | 240 | −4.01; −68% (−70 to −65) | 70 (39 to 98) t $CO_2e$ per ha spared |
| Land occupied (million ha) | 70 | 24.0 (18.8 to 32.0) | 359 | −4.67; −79% (−81 to −76) | 89 (55 to 135) t $CO_2e$ per ha spared |
| Fuel saved (USD bn a year) | 97.5 | 0.5 (−1.9 to 4.3) | 7 | 0.26; 10% (10 to 10) | unstable |
| Fuel saved (USD bn a year) | 95 | 1.2 (−2.3 to 6.0) | 19 | 0.34; 13% (12 to 14) | unstable |
| Fuel saved (USD bn a year) | 90 | 2.2 (−2.5 to 8.9) | 33 | 0.46; 18% (16 to 18) | unstable |
| Fuel saved (USD bn a year) | 85 | 3.2 (−2.2 to 12.6) | 48 | 0.54; 21% (19 to 22) | unstable |
| Fuel saved (USD bn a year) | 80 | 4.2 (−1.8 to 15.1) | 63 | 0.61; 24% (21 to 24) | unstable |
| Fuel saved (USD bn a year) | 70 | 6.2 (−0.9 to 19.6) | 93 | 0.71; 28% (24 to 29) | unstable |
| Job-years (million) | 97.5 | 2.2 (−0.1 to 5.1) | 30 | 0.55; 20% (17 to 23) | 59 (−4 to 128) t $CO_2e$ per job-year gained |
| Job-years (million) | 95 | 3.6 (0.6 to 7.9) | 51 | 0.72; 26% (23 to 29) | 73 (12 to 158) t $CO_2e$ per job-year gained |
| Job-years (million) | 90 | 6.8 (1.8 to 13.0) | 102 | 0.97; 35% (30 to 38) | 102 (30 to 209) t $CO_2e$ per job-year gained |
| Job-years (million) | 85 | 9.2 (3.8 to 15.9) | 141 | 1.14; 41% (36 to 45) | 121 (53 to 227) t $CO_2e$ per job-year gained |
| Job-years (million) | 80 | 10.4 (4.6 to 17.4) | 159 | 1.24; 44% (39 to 50) | 127 (61 to 230) t $CO_2e$ per job-year gained |
| Job-years (million) | 70 | 12.2 (5.3 to 20.2) | 188 | 1.35; 48% (41 to 54) | 138 (66 to 252) t $CO_2e$ per job-year gained |

### Supplementary Table 15. The closest published studies

What each study compared, how its main quantity looks in our model, and what this study adds. Neither the lead of solar per hectare nor its variation between places is new. New, as far as we know, is the comparison for the same money with these costs counted together, and what follows for sharing a limited budget. Our values: mapped / conservative growth, medians of 38 countries.

| Study | What it compared and found | The same quantity here | What this study adds |
| --- | --- | --- | --- |
| Münnich Vass, Renew. Energy, 2017 (abstract read) | Cost of meeting the climate target of the European Union for 2050; renewable power costs at least 15 times as much per tonne as carbon in forests | Solar costs less per tonne in 28 or 27 of 38 countries; at the prices of 2009 in 17 or 12 | Prices of today, darkening, failure and loss, and dry countries. The opposite result fits the higher price of solar then |
| Favero et al., Environ. Res. Lett., 2018 (abstract read) | Cost of carbon from forests of the world once darkening is counted; costs rise, and where to plant changes | See Rohatyn et al. and Hasler et al. below | Clean power as the rival use of the money |
| Stern et al., PNAS Nexus, 2023 | Solar fields and forests per hectare, with darkening; in drylands solar did more than 50 times as much | Per hectare, solar avoids 36 / 29 times what trees store, or 70 / 57 times at the grid of today | The same money instead of the same land; costs, loss, land value |
| Liu and Zhang, Environ. Res. Lett., 2026 | Solar and afforestation on 214 million ha of bare dry land in a climate model; solar about 46 times as much carbon per area | As above | Budgets, costs, field growth, limits of land and grids, country plans |
| Rohatyn et al., Science, 2022 (abstract read) | Drylands that could be forested, 448 million ha; 22.6 of 32.3 Gt C, or about 70%, needed by 2100 to balance darkening | 51 / 54% of the carbon at year 30 | Whether the rest is worth its cost against clean power |
| Hasler et al., Nat. Commun., 2024 | Map of tree cover restoration after darkening; median penalty about 120 t $CO_2e$ per ha | 138 t $CO_2$ per ha, measured on our land | Darkening as one of several costs, per dollar |
| Busch et al., Nat. Clim. Change, 2024 (abstract read) | Cost of planting and natural regeneration in 138 countries; 31.4 Gt $CO_2$ below USD 50 per t over 30 years | Planting costs less than USD 50 per t in 35 / 38 of 38 countries before other costs | Failure, darkening, loss and field growth in dry land, and clean power as the rival use of the money |
| Strassburg et al., Nature, 2020 (summary read) | Where to restore converted land for species, climate and cost; no electricity, no darkening | No comparable quantity | Restoration against another sector for the same budget; species are not valued here |
| Mirzabaev et al., Nat. Sustain., 2022 (abstract read) | Restoration in the Sahel returns USD 1.2 per dollar in the base case (1.1 to 4.4), with all benefits priced | No comparable quantity: we count climate only | Climate result per dollar; other benefits remain outside and may justify planting |

### Supplementary Table 16. Room for the next money

Results of the model for 38 countries, budgets from USD 10 million to USD 300 billion (Supplementary Fig. 8a). First money, mitigation of the first USD 100 million, per USD billion, chosen on seven versions of the evidence and scored on the eighth: median and range. Halving, budget at which a further dollar saves less than half of the first. Room, largest budget tested that can be placed at less than USD 100 per tonne. No advice on where to invest: the ability to spend, risk and need are not considered.

| Country | Income | First money (Mt per USD bn) | Halving (USD bn) | Room (USD bn) | Limit |
|---|---|---|---|---|---|
| Tanzania | LMC | 57 (7 to 162) | 1.7 | 4.1 | good land for trees |
| Burkina Faso | LIC | 44 (0 to 133) | 0.2 | 4.1 | good land for trees |
| Ethiopia | LIC | 44 (23 to 75) | 1.7 | 1.7 | good land for trees |
| Chad | LIC | 43 (8 to 107) | 0.31 | 0.48 | good land for trees |
| Sudan | LIC | 40 (11 to 80) | 0.31 | 0.31 | good land for trees |
| Kenya | LMC | 37 (24 to 71) | 1.1 | 0.73 | good land for trees |
| Zimbabwe | LMC | 37 (19 to 75) | 4.1 | 9.7 | good land for trees |
| South Africa | UMC | 36 (13 to 72) | 54 | 83 | size of the grid |
| Mexico | UMC | 35 (21 to 60) | 6.3 | 54 | good land for trees |
| Morocco | LMC | 34 (18 to 54) | 6.3 | 15 | size of the grid |
| Zambia | LMC | 34 (16 to 73) | 1.7 | 6.3 | good land for trees |
| Mali | LIC | 33 (6 to 106) | 0.2 | 4.1 | good land for trees |
| Botswana | UMC | 26 (25 to 27) | 2.7 | 1.7 | size of the grid |
| Lesotho | LMC | 26 (13 to 45) | 0.086 | 0.48 | good land for trees |
| Benin | LMC | 25 (6 to 67) | 0.31 | 1.1 | good land for trees |
| Iraq | UMC | 22 (15 to 29) | 195 | 127 | size of the grid |
| Somalia | LIC | 22 (11 to 34) | 1.7 | 1.1 | good land for trees |
| Eswatini | LMC | 22 (5 to 44) | 0.48 | 0.31 | good land for trees |
| Libya | UMC | 21 (18 to 25) | 23 | 15 | size of the grid |
| Senegal | LMC | 21 (6 to 52) | 4.1 | 2.7 | good land for trees |
| Algeria | UMC | 20 (13 to 31) | 35 | 54 | size of the grid |
| Niger | LIC | 19 (16 to 21) | 1.7 | 1.1 | size of the grid |
| Yemen | LIC | 19 (17 to 21) | 1.7 | 1.1 | size of the grid |
| South Sudan | LIC | 19 (17 to 21) | 2.7 | 1.1 | size of the grid |
| Gambia | LIC | 18 (18 to 19) | 0.48 | 0.31 | size of the grid |
| Eritrea | LIC | 18 (15 to 21) | 0.31 | 0.2 | size of the grid |
| Nigeria | LMC | 18 (−12 to 83) | 0.086 | 9.7 | good land for trees |
| India | LMC | 16 (16 to 17) | above 300 | 300 or more | budget range tested |
| Pakistan | LMC | 16 (3 to 31) | 54 | 35 | good land for trees |
| Syria | LIC | 16 (14 to 17) | 15 | 9.7 | size of the grid |
| Iran | UMC | 15 (6 to 37) | above 300 | 195 | size of the grid |
| Jordan | UMC | 15 (14 to 15) | 15 | 2.7 | size of the grid |
| Namibia | LMC | 14 (0 to 29) | 1.7 | 0.48 | size of the grid |
| Palestine | LMC | 14 (10 to 17) | 6.3 | 1.7 | size of the grid |
| Tunisia | LMC | 13 (10 to 17) | 15 | 4.1 | good land for trees |
| Lebanon | LMC | 13 (9 to 17) | 4.1 | 0.73 | size of the grid |
| Paraguay | UMC | 12 (0 to 35) | 4.1 | 2.7 | good land for trees |

| Country | Income | First money (Mt per USD bn) | Halving (USD bn) | Room (USD bn) | Limit |
|---|---|---|---|---|---|
| Afghanistan | LIC | 6 (3 to 8) | 9.7 | 0 | good land for trees |

A fund shared over the 38 countries (Supplementary Fig. 8b). Median and range over eight versions. Loss is against placing the money by mitigation per dollar.

| Fund (USD bn) | Shared by | Mitigation (Mt) | Loss (%) | Low-income share (%) |
|---|---|---|---|---|
| 1 | Mitigation per dollar | 27 (13 to 66) | | 50 |
| 1 | At least half to low-income countries | 28 (13 to 69) | 0 (−6 to 0) | 50 |
| 1 | At least half to countries with little electricity | 27 (13 to 66) | 0 (0 to 0) | 50 |
| 1 | Official money, 2009 to 2024 | 24 (18 to 40) | 23 (−39 to 39) | 12 |
| 1 | Population | 21 (17 to 35) | 29 (−28 to 46) | 14 |
| 1 | Gross domestic product | 25 (19 to 33) | 23 (−52 to 50) | 4 |
| 1 | Emissions of the power sector | 20 (17 to 25) | 30 (−30 to 63) | 1 |
| 10 | Mitigation per dollar | 274 (186 to 540) | | 14 |
| 10 | At least half to low-income countries | 262 (172 to 418) | 8 (0 to 23) | 50 |
| 10 | At least half to countries with little electricity | 279 (176 to 512) | 5 (−8 to 13) | 27 |
| 10 | Official money, 2009 to 2024 | 205 (155 to 313) | 23 (8 to 56) | 12 |
| 10 | Population | 203 (153 to 290) | 26 (13 to 59) | 14 |
| 10 | Gross domestic product | 217 (174 to 287) | 23 (5 to 47) | 4 |
| 10 | Emissions of the power sector | 196 (164 to 239) | 30 (10 to 56) | 1 |

### Supplementary Table 17. Main quantities beside published values

Seven quantities with a published counterpart that is no input of the model (Extended Data Fig. 3). Agrees, inside the published range or within a factor of 1.5 of the published centre; partly, within 3; differs, beyond. Two more quantities that were looked up, the fall of reflected light by solar fields and the jobs of solar in India, differed from what we had assumed and are inputs of the model since version 1.8, so they are no longer compared. Growth in the field, output of solar and wind, deaths per unit of power and project results are compared with measurements in Supplementary Table 5.

| Quantity and unit | This study | Published | Reading | Source and remark |
| --- | --- | --- | --- | --- |
| Solar against trees per hectare, grid of today (times) | 57 to 70 | 46 to 50 | agrees | Stern et al. 2023 (more than 50 in dry land); Liu and Zhang 2026 (46). Climate models and field data against our sums |
| Darkening by forest (t $CO_2$ per ha) | 138 | 120 to 185 | agrees | Hasler et al. 2024; Rohatyn et al. 2022 (derived). Ours is measured on our own land classes |
| Share of tree carbon needed to balance darkening (%) | 51 to 54 | 70 | agrees | Rohatyn et al. 2022. Published to 2100, ours after 30 years on wetter dry land |
| Carbon gain of planting projects (t $CO_2$ per ha a year) | 6.8 to 7.9 | 4.1 to 10.5 | agrees | Credits of 24 projects (David 2025), middle half. Credits are no measured biomass |
| Planting cost with land, darkening and losses (USD per t $CO_2e$) | 121 to 132 | 32 to 384 | agrees | van Kooten et al. 2004 (55 studies, land included). Ours also counts darkening, failure and loss |
| Planting cost before other costs (USD per t $CO_2$) | 8.4 to 13.4 | 13.6 | agrees | Mirzabaev et al. 2024 (preprint; USD 50 per t C). Restoration of all kinds |
| Carbon delivered inside projects (% of that expected) | 1 to 17 | 45 | differs | Zhang et al. 2025 (preprint): credits 121% above satellite estimates. Ours: 1% by satellite, 13 to 17% by laser; the other study compares with credits, not with curves |

What the disagreements mean. Jobs: our earlier factors for solar were too high, so the Indian survey is used since version 1.8. Reflected light: our earlier assumption let solar fields absorb more extra sunlight than satellites show. The measured value (s15_panel_measured.csv in the package) is part of the reference case since version 1.8 (13 or 15 countries); with the stronger darkening assumed before, the count is 14 or 16. Carbon inside projects: both studies find far less carbon than was expected, but they compare with different expectations. The older cost range covers forests of all climates and studies up to 2004.

### Supplementary Table 18. Counts in every case tested

Number of the 38 countries in which planting leads, for mapped / conservative growth: by the rule fixed in advance (planting does more in over half of the draws) and by expected value (mean of the draws); and the median over countries of the median draw, in Mt $CO_2e$ per USD 1 billion. In the investor view solar repays its cost in most draws, so its result per dollar of net cost has no upper bound.

| Case | Planting leads, share of draws | Planting leads, expected value | Planting (Mt) | Solar (Mt) |
| --- | --- | --- | --- | --- |
| Reference | 13 / 15 | 16 / 22 | 7.6 / 8.2 | 14.3 |
| Official grid factor | 9 / 11 | 14 / 16 | 7.6 / 8.2 | 15.9 |
| Default factor of the banks | 11 / 11 | 15 / 17 | 7.6 / 8.2 | 15.9 |
| Traded power | 13 / 11 | 16 / 20 | 7.6 / 8.2 | 14.7 |
| Own factor kept constant | 10 / 9 | 13 / 14 | 7.6 / 8.2 | 24.0 |
| Official factor kept constant | 6 / 4 | 8 / 10 | 7.6 / 8.2 | 26.7 |
| Solar without new inverters | 13 / 15 | 16 / 22 | 7.6 / 8.2 | 14.8 |
| Solar without taking down | 12 / 15 | 16 / 22 | 7.6 / 8.2 | 15.0 |
| Solar without land | 13 / 15 | 16 / 22 | 7.6 / 8.2 | 14.4 |
| Solar without darkening | 13 / 15 | 16 / 22 | 7.6 / 8.2 | 14.4 |
| Darkening by panels as assumed before | 14 / 16 | 18 / 22 | 7.6 / 8.2 | 14.0 |
| Solar without its own costs | 11 / 14 | 16 / 21 | 7.6 / 8.2 | 15.9 |
| Planting without replanting | 13 / 15 | 16 / 22 | 7.4 / 7.9 | 14.3 |
| Accounting of version 1.6, larger loss | 11 / 14 | 16 / 21 | 7.4 / 7.9 | 15.9 |
| Solar plants 25% dearer | 13 / 15 | 18 / 24 | 7.6 / 8.2 | 12.4 |
| Solar plants 25% dearer, official factor | 10 / 12 | 15 / 20 | 7.6 / 8.2 | 13.8 |
| 17% of plantings fail | 12 / 15 | 16 / 22 | 7.3 / 7.9 | 14.3 |
| Costs discounted at 5% | 14 / 18 | 21 / 27 | 13.0 / 13.4 | 17.9 |
| Costs discounted at 10% | 17 / 19 | 23 / 29 | 16.5 / 16.4 | 19.8 |
| Donor view: land not paid for | 21 / 22 | 25 / 30 | 15.0 / 16.8 | 14.4 |
| Donor view, official factor | 19 / 22 | 24 / 29 | 15.0 / 16.8 | 16.0 |
| Investor view: both incomes, 5% discount | 3 / 3 | 0 / 0 | 24.8 / 38.8 | ∞ |
| Investor view, official factor | 2 / 2 | 2 / 2 | 24.8 / 38.8 | ∞ |
| Better of solar and wind | 12 / 14 | 16 / 22 | 7.6 / 8.2 | 14.6 |
| Better of solar and wind, official factor for solar | 9 / 11 | 14 / 16 | 7.6 / 8.2 | 16.0 |
| Better of solar and wind, wind corrected by region | 12 / 14 | 16 / 22 | 7.6 / 8.2 | 14.7 |
| Better of solar and wind, wind as observed in the country | 12 / 14 | 16 / 22 | 7.6 / 8.2 | 14.6 |
| Better of solar and wind, wind at the lower end of its correction | 13 / 14 | 16 / 22 | 7.6 / 8.2 | 14.5 |
| Better of solar and wind, wind at the upper end of its correction | 12 / 14 | 15 / 20 | 7.6 / 8.2 | 14.7 |
| Better of solar and wind, wind not corrected | 13 / 15 | 16 / 22 | 7.6 / 8.2 | 14.3 |
| Neither option adjusted | 33 / 34 | 33 / 36 | 90.5 / 56.9 | 28.3 |
| Planting before adjustments | 35 / 36 | 35 / 38 | 90.5 / 56.9 | 14.3 |
| Favourable to trees | 31 / 38 | not computed | 69.7 / 75.7 | 9.2 |
| Favourable to power | 2 / 2 | not computed | −3.5 / 0.8 | 22.9 |
| Joint shock | 10 / 6 | not computed | −2.2 / −3.0 | 15.5 |
| Joint shock, official factor | 7 / 2 | not computed | −2.2 / −3.0 | 17.2 |

| Case | Planting leads, share of draws | Planting leads, expected value | Planting (Mt) | Solar (Mt) |
| --- | --- | --- | --- | --- |
| Kept out of the air over 100 years | 16 / 11 | not computed | 6.2 / 5.2 | 13.0 |
| Kept out of the air over 100 years, official factor | 13 / 7 | not computed | 6.2 / 5.2 | 14.5 |

### Supplementary Table 19. Country cases and the value of evidence

For each of the 38 countries with eligible land: its case and the reason; the number of growth curves (0, 1 or 2) with which planting leads in the case built for trees, with land not paid for, in the reference case, with official grid factors and in the case built for power; the input that is worth most to measure first; and the expected gain from knowing every input, in Mt $CO_2e$ per USD 1 billion.

| Country | Case | Reason | For trees | Land free | Reference | Official | For power | Measure first | Value (Mt) |
|---|---|---|---|---|---|---|---|---|---|
| Ethiopia | Robust restoration | planting leads with both curves and both grid factors, also in the case built for power | 2 | 2 | 2 | 2 | 2 | value of land | 0.0 |
| Paraguay | Robust restoration | planting leads with both curves and both grid factors, also in the case built for power | 2 | 2 | 2 | 2 | 2 | nothing changes the choice | 0.1 |
| Eswatini | Conditional, leans to restoration | the grid factor decides | 2 | 2 | 2 | 1 | 0 | tree growth | 1.4 |
| Kenya | Conditional, leans to restoration | the answer changes in the strongest case for the other side | 2 | 2 | 2 | 2 | 0 | value of land | 0.0 |
| Lesotho | Conditional, leans to restoration | the grid factor decides | 2 | 2 | 2 | 1 | 0 | nothing changes the choice | 1.2 |
| Mexico | Conditional, leans to restoration | the answer changes in the strongest case for the other side | 2 | 2 | 2 | 2 | 0 | nothing changes the choice | 0.1 |
| Nigeria | Conditional, leans to restoration | the grid factor decides | 2 | 2 | 2 | 1 | 0 | tree growth | 1.0 |
| Sudan | Conditional, leans to restoration | the answer changes in the strongest case for the other side | 2 | 2 | 2 | 2 | 0 | tree growth | 0.2 |
| Tanzania | Conditional, leans to restoration | the answer changes in the strongest case for the other side | 2 | 2 | 2 | 2 | 0 | tree growth | 0.1 |
| Zambia | Conditional, leans to restoration | the grid factor decides | 2 | 2 | 2 | 1 | 0 | tree growth | 0.9 |
| Zimbabwe | Conditional, leans to restoration | the grid factor decides | 2 | 2 | 2 | 1 | 0 | tree growth | 1.7 |
| Benin | Evidence first | the two growth curves disagree | 2 | 2 | 1 | 1 | 0 | tree growth | 1.4 |
| Burkina Faso | Evidence first | the two growth curves disagree | 2 | 1 | 1 | 1 | 0 | tree growth | 3.5 |
| Morocco | Evidence first | the two growth curves disagree | 2 | 2 | 1 | 1 | 0 | tree growth | 1.5 |
| Yemen | Evidence first | the two growth curves disagree | 2 | 2 | 1 | 0 | 0 | tree growth | 3.0 |
| Afghanistan | Conditional, leans to power | who pays for land decides | 2 | 2 | 0 | 0 | 0 | power replaced | 1.0 |
| Algeria | Conditional, leans to power | the answer changes in the strongest case for the other side | 2 | 0 | 0 | 0 | 0 | tree growth | 1.4 |

| Country | Case | Reason | For trees | Land free | Reference | Official | For power | Measure first | Value (Mt) |
|---|---|---|---|---|---|---|---|---|---|
| Botswana | Conditional, leans to power | the answer changes in the strongest case for the other side | 2 | 0 | 0 | 0 | 0 | tree growth | 0.5 |
| Chad | Conditional, leans to power | the answer changes in the strongest case for the other side | 2 | 0 | 0 | 0 | 0 | tree growth | 2.4 |
| Eritrea | Conditional, leans to power | the answer changes in the strongest case for the other side | 2 | 0 | 0 | 0 | 0 | tree growth | 2.4 |
| Gambia | Conditional, leans to power | the answer changes in the strongest case for the other side | 2 | 0 | 0 | 0 | 0 | tree growth | 6.8 |
| India | Conditional, leans to power | who pays for land decides | 2 | 2 | 0 | 0 | 0 | tree growth | 4.0 |
| Iran | Conditional, leans to power | the answer changes in the strongest case for the other side | 1 | 0 | 0 | 0 | 0 | tree growth | 1.9 |
| Iraq | Conditional, leans to power | the answer changes in the strongest case for the other side | 1 | 0 | 0 | 0 | 0 | nothing changes the choice | 0.0 |
| Jordan | Conditional, leans to power | the answer changes in the strongest case for the other side | 1 | 0 | 0 | 0 | 0 | nothing changes the choice | 0.0 |
| Lebanon | Conditional, leans to power | the answer changes in the strongest case for the other side | 1 | 0 | 0 | 0 | 0 | nothing changes the choice | 0.1 |
| Libya | Conditional, leans to power | the answer changes in the strongest case for the other side | 2 | 0 | 0 | 0 | 0 | tree growth | 0.5 |
| Mali | Conditional, leans to power | who pays for land decides | 2 | 1 | 0 | 0 | 0 | tree growth | 1.8 |
| Namibia | Conditional, leans to power | the answer changes in the strongest case for the other side | 2 | 0 | 0 | 0 | 0 | power replaced | 1.4 |
| Niger | Conditional, leans to power | the answer changes in the strongest case for the other side | 2 | 0 | 0 | 0 | 0 | tree growth | 3.8 |
| Pakistan | Conditional, leans to power | who pays for land decides | 2 | 2 | 0 | 0 | 0 | power replaced | 1.4 |
| Palestine | Conditional, leans to power | the answer changes in the strongest case for the other side | 1 | 0 | 0 | 0 | 0 | tree growth | 0.7 |
| Senegal | Conditional, leans to power | who pays for land decides | 2 | 1 | 0 | 0 | 0 | tree growth | 5.4 |
| Somalia | Conditional, leans to power | who pays for land decides | 2 | 2 | 0 | 0 | 0 | tree growth | 1.3 |
| South Africa | Conditional, leans to power | who pays for land decides | 2 | 2 | 0 | 0 | 0 | tree growth | 3.0 |
| South Sudan | Conditional, leans to power | who pays for land decides | 2 | 2 | 0 | 0 | 0 | value of land | 1.9 |
| Syria | Conditional, leans to power | the answer changes in the strongest case for the other side | 1 | 0 | 0 | 0 | 0 | nothing changes the choice | 0.0 |
| Tunisia | Conditional, leans to power | the answer changes in the strongest case for the other side | 1 | 0 | 0 | 0 | 0 | tree growth | 8.5 |

### Supplementary Note 1. Rules, deviations and earlier versions

The rules of each test were written in a file with its question, how the result would be read, and when to stop. The file was hashed before the test was run. The hash shows that a file has not changed since; it does not replace registration with a third party. All rule files, hashes and the log of deviations are in the data package.

Version 0.8 replaced an earlier one after an internal audit. Six changes were made, each with its rule written first. Land wetter than drylands was removed (32% of the forest-capable land). The growth adjustment now uses plots from warm drylands and can raise or lower growth. The limit on solar follows projected electricity demand and no longer half of the present fossil power. Budgets follow GDP and no longer give every country USD 1 billion. Trees on farmland left the main plans. The plans were also scored on evidence of another kind.

These changes altered one conclusion. In version 0.7, a mix of options clearly outperformed solar alone (solar lost 34 to 47% of the best outcome). With budgets that follow the economy, solar alone lost 1 to 8% (2 to 17% without India) in version 0.8 and lost 4 to 23% (7 to 36%) in versions 0.9.1 and 1.0, 6 to 25% (10 to 39%) in version 1.1, 7 to 29% (13 to 44%) in version 1.7 and 11 to 33% (18 to 48%) now, and mixing adds little. The earlier advantage came mainly from equal budgets, the limit on solar and trees on farmland. The reversal of the ranking between planting and solar held in all versions.

Version 0.9 replaced assumptions by measurements where data allowed and tested every part again. Growth is now held to 21 field sites instead of seven groups of plantation records, and planting failure to 262 observed sites instead of an assumed range. The counts stayed at 10 countries with mapped growth and fell from 8 to 6 with conservative growth; with power trade they stayed at 9 and fell from 5 to 3. Comparisons with credited projects, national solar output, reported plant costs, traded timber prices, public spending and all other low- and middle-income countries are new.

Deviations from the rules written for version 0.9: (1) The aridity of the 262 seeded sites was read from our map, because the index in the source table is missing for most of them; with that index, 2 of 69 sites failed (3%). The share that we use favours trees less. The counts are the same with a share of 20 to 50%. (2) The plant database named in the rule holds no solar output for the study countries, so national output was used. (3) By the written measure, land planted in 2015 or later was only 0.004 darker than open land, but half of this land already carried trees in 2000. The text therefore reports land that had almost no trees in 2000 (0.006 over 41 squares; minus 0.006 when India and South Africa weigh the same), a check added after the result. (4) One stand in Nigeria was dropped because its units are unclear. (5) For the comparison with spending, the better option is the one that leads in more than half of all draws, and it was scored on the same draws. (6) For countries outside the main set, conservative growth, albedo, regrowth, wages and solar output were scaled with the 38 countries.

Deviations from the written rules in version 0.8: (1) programme solar is assumed to displace the average grid mix also when it meets new demand, and not gas; the written rule would have favoured solar further. (2) The fund was computed at six budget levels and not 17. (3) The satellite evidence was kept as before, with stands up to an aridity index of 1.0. (4) In the plans, the growth adjustment enters at its median. (5) The 12% discount rate and the comparison with published values were added after the results, from reading the literature. (6) The range for soil carbon was kept after a published range was found to lie inside it. (7) The totals without single countries were added after the results, because India holds half of the main budgets. (8) The value of measuring growth was also added after the results.

In an earlier stage, a model of carbon growth missed its validation test and was not used for any claim. The original idea of this work, that avoiding emissions should come before planting in every country, is not supported: planting leads in a minority of countries.

Version 0.9.1 answered a review of version 0.9, with rules written first (PROTOCOL_stage6_X). Budgets now follow GDP at market exchange rates, because costs are in market dollars; this raises the loss of all solar from 2 to 11% to 4 to 23%. Public money is judged at the solar cost and grid of its year and split by purpose; the earlier statement that most planting money in 95 countries went where solar would do more did not hold and was withdrawn, while the statement for the 38 dry countries held. The rule that an option whose income exceeds its cost leads was withdrawn. The counts of 10 and 6 countries did not change.

Version 1.0 answers a second review, again with rules written first (PROTOCOL_stage7_Y). The interpolated solar costs of version 0.9.1 were replaced by published values for every year; they had been up to 18% too low, and the share of money in the 38 countries changed from 60 and 69% to 60 and 64%. A test that treats land as free showed that this statement depends on valuing land, which the abstract now says. Loss terms that might overlap, the conversion of darkening to $CO_2$ and a financial budget were tested. No main count changed.

Version 1.1 tests the two weakest inputs, with rules written first (PROTOCOL_stage8_Z). (1) The assumed share of regrowth without planting, 0 to 50%, was replaced by a measured one with a median of 1.1%. This favours trees: the conservative count rose from 6 to 11 and the mapped count stayed at 10; with power trade the counts are 9 and 7 instead of 9 and 3. The group in which solar leads clearly shrank from 25 to 20 countries. (2) The value of land was compared with an independent source. It agrees in the median but not country by country, so results are now given for four values of land. The statement of version 1.0 that 60 to 64% of public planting money in dry countries went where solar would have cut more did not hold under these tests (now 10 to 59%, depending on land value and growth) and was withdrawn. (3) The count for 95 countries with conservative growth missed the agreement that we had required and is no longer reported as a finding. (4) The count, the public money and the plans were rebuilt separately from written descriptions.

Version 1.2 tests five perspectives whose evidence was only medium, with rules written first (PROTOCOL_stage9_A). (1) Trees: laser heights support the mapped growth; for conservative growth they lie just below our field sites. (2) Rainfall: the limit of 400 mm was not supported and is now called an assumption. (3) Climate limits: the test was not possible. (4) Income: a second map agrees. (5) Wind: the model failed and was corrected, which raises what the best plans can reach and so the loss of all solar from 6 to 25% to 7 to 29%. While these tests were run, two errors of earlier versions were found. The share of failed plantings, 17%, had treated 262 sites as independent although 189 of them belong to one project; it is now drawn from projects, each counted once, which favours planting slightly. And the Methods named a relative wealth map for the income ranks, although a map of GDP per head had been used. The two main counts are the same as in version 1.1, 10 and 11, while the group in which solar leads clearly shrank from 20 to 19 countries and no country reaches 90% certainty under all field evidence (two did before). The sources of solar and wind output and of the planting years, which had not been cited, are now given.

Version 1.3 adds three upgrades, with rules written first (PROTOCOL_stage10_B). (1) Real planting projects are compared with similar land around them. The placebo passed, the projects gained trees, and the share of the modelled carbon that they reached lies far below 1. By the rule, the text says so and the count is repeated with this share, while the main case stays. (2) A map shows where planting leads inside countries; it passed its check in 38 of 38 countries for both curves (34 required). (3) An online tool repeats the count; it passed its check in 38 of 38 countries (36 required). Four countries without eligible land were added to it later, with solar only (Supplementary Figs. 5 and 6). All earlier results are unchanged.

Version 1.4 answers a third review, with rules written first (PROTOCOL_stage11_C). It corrects version 1.3 in four points. (1) The count with delivered shares had multiplied the whole net result and compared medians. It now uses every draw and separates four reasons for a shortfall; the statement that planting would lead in three to six countries was withdrawn from the abstract, because the answer is 10 or 11 if only planted land is paid for and one to seven otherwise. (2) Balance, overlap and the time before the start were tested. The gain in real projects holds in size but is weaker evidence than version 1.3 suggested. (3) Laser footprints had been tied to points up to 160 m away; with exact positions 12 instead of 33 projects qualify. (4) Assisted regeneration is no longer mixed with planting in the delivered share. Country plans, the rule of three questions and results with and without the cost of land side by side are new. The main counts did not change.

Version 1.5 answers a fourth and a fifth review, with rules written first (PROTOCOL_stage12_D and E). It corrects one error of version 1.4: trees on treated or desalinated water had been given as values "after all costs" in 38 countries and as upper estimates "before darkening" in Egypt, Mauritania, Djibouti and Cabo Verde. Both labels were wrong. The first group held options with a little water on wet land, which are mostly rain-fed planting, and all values held only a rough allowance for darkening. They are now counted like rain-fed planting, on dry land only, and most turn negative (Egypt from 2.2 to −1.7 Mt). The plans hold none of these options, so no other result changes. Recommendations now use the agreement of the 96 combinations, which moves Paraguay and Tanzania from trees first to conditional, and wind is named beside solar. All four readings of delivered carbon now return the main count at 100%, and the calculator matches the main count with and without the cost of land. New are the test of the plans against simple policies, the values that a project must reach, the best trees against the best power, the cost of other goals, loans, and a screen that may say that the evidence is not enough. The land needed per million tonnes (127 and 13,000 ha in version 1.4) could not be traced to the present tables and was calculated again from them (115 ha for solar in 34 countries; 18,000 or 24,000 ha for planting in the 27 or 29 countries with a clear net benefit). The main counts did not change.

Deviations and additions in version 1.5. The screen answers in 56% of the countries, below the limit of 60%, and is therefore called a first screen. Two different interest rates cannot be compared by discounting, so these cases were calculated as loans. Three countries lacked a prediction of the three questions with their region left out; the rule fitted to all countries was used for them. The limit for moderate agreement is read as two thirds, because 64 of 96 combinations print as 67%. The search for completed projects stopped by its rule.

Version 1.6 answers one more review, with rules written first (PROTOCOL_stage13_F). The main counts, the country plans and the screen are unchanged. (1) The test of the plans is made stricter: every single project is fixed without the version in which it is scored. The gain over the present split falls from 16% to 13% and holds in all eight versions; the main text uses the smaller number. (2)

The best mix of solar and wind and a present split with the best option of each kind join the policies. (3) Goals are now measured by their outcome. In version 1.5, half of the money for trees was labelled as a price for jobs. This was wrong: that condition lowers job-years, because the money cannot be placed. (4) Fig. 5f drew three countries without any fuel saving at 0.01%; they are now drawn at zero. (5) Fig. 6 shows only the plans, and the overview of the study is in Fig. 1a.

Version 1.7 answers a last review, with rules written first (PROTOCOL_stage14_G). (1) Solar, wind and planting are held to the same accounting: renewal, taking down, land and darkening for solar and wind, replanting for trees. Planting then leads in 11 or 14 countries instead of 10 or 11. Because 14 lies outside the range of 8 to 13 set in advance, this case leads the main text. (2) The comparison is followed to 2030, 2050 and 2100. (3) Trade-offs with other goals are repeated with projects fixed in advance; all three gains keep their sign in every version, so Fig. 6c shows this form. (4) The room for further money and a fund with a share for poorer countries are reported. (5) Fig. 6b shows robust shares in every country, which do as well as the plan, and the gain per dollar spent. (6) The predictions of the screen for Yemen, Niger and Jordan, which were never used to fit it, were repeated without their regions and are the same. The country plans, the 96 combinations and the screen are unchanged. The analysis is closed with this version.

The literature search and the comparison with published values (Supplementary Note 5 and Supplementary Table 17) followed rules of their own (PROTOCOL_stage15_L), written before the searches. They changed no result of the model. Deviations: Crossref limited our requests and OpenAlex was not used, so the search rests on SciSpace, PubMed and the web; the step along citations was done by searches for related work; the published cost range that counts land was first set beside our cost before other costs, from which it differs, and then beside our cost with land and other items, which is the like comparison; the test with the measured fall in reflected light was added after that value was found.

Deviations and additions in version 1.7. Loss of wind output with age was added to the rules before any result was seen. The test of the plans under equal accounting, the count with power trade, the comparison with neither option adjusted, and the comparison with the closest studies were added after the main count of this stage was known. For countries whose solar result is close to zero, the ratio used in the test of the plans was replaced by the median. The price of fuel savings in mitigation is unstable and not used.

Deviations and additions in version 1.6. The stricter test was made after the first one was known. The plan is no better than robust shares in every country (better in four of eight versions), so the exact rule adds little. Two policies more than the rules name were scored in the strict form.

Deviations and additions in version 1.4. The rule for a poorly matched project left only five well matched projects, so two weaker limits were added after this was seen (Fig. 3b, better matched land, and balance of tree cover alone). The split by change before the start was added after the test was read. Irrigated trees were first priced with a function that lacked darkening, field growth and the cost of land; the corrected values of the plans replaced it. The plan of what to fund first follows a rule written before the plans but after the counts were known. Plans for all countries were added at the request of the author.

Deviations and additions in version 1.3. Plantable land cover was left out of the comparison because its map is of 2019, after the start of the projects. The boundary data hold no planted area, so the share is per hectare inside a boundary. Added after the first result was seen, and marked so in the log: the split of the share into land with trees and biomass on that land; the same share for projects whose boundary is close to the eligible area; the break-even share by country; and the share from laser heights, because the laser showed larger gains in height than the map. The largest public set of planting sites could not be reached from our computer and was not used.

Deviations from the rules of version 1.2: the host of the relative wealth map could not be reached, so an African map of living conditions took its place, and the reading is limited to Africa. The map of planting years covers our land only in South Africa, so stands at least 20 years old were compared with the curves at 20 years. Published land rents were found for too few countries and were not tested. The first counts at 500 and 600 mm of rain read stored maps and changed nothing; the land was therefore mapped again from 250 mm, and limits of 250 and 300 mm were added before any of these counts was seen. The count with planting costs at the published level was added without a rule.

Added after results had been seen in version 1.1: the test of how well the map of tree height shows known planted forest, the count at fixed shares of regrowth, and a case in which pasture rent is held at or below cropland rent, which changes no count.

#### Supplementary Note 2. Comparison with published values

No independent data exist against which the whole comparison could be tested. We therefore set its parts beside published values.

| Quantity | This study | Published |
| --- | --- | --- |
| Albedo penalty of new forest | Median 138 t $CO_2$ per ha | Median about 120 t $CO_2e$ per ha for restorable land worldwide (Hasler et al. 2024); about 185 t by 2100 for drylands (derived from Rohatyn et al. 2022) |
| Difference in albedo, planted forest and open land | 0.025 (0.019 to 0.032), measured | Used only as measured here |
| $CO_2$ in planted trees at year 30, after losses | Median about 250 t per ha | Mapped curve 370 and conservative curve 233 t per ha before losses and adjustment |
| Soil carbon gain | 0.1 to 0.5 t C per ha a year (test) | 0.11 to 0.20 (from Huang et al. 2024, over 30 years) |
| Discount rate | 0, 5 and 12% | About 12% average cost of capital in Africa (Ameli et al. 2021) |
| Fall in power emissions as solar and wind grow | 1 times the average intensity, assumed | 1.5 times (0.8 to 2.5), our estimate from 71 countries |

#### Supplementary Note 3. Further results

These results stand behind the main text. Two numbers joined by "or" refer to mapped and conservative growth. Sources are in the reference list of the main text.

**Costs, power replaced and climate measure.** Applied alone, each of the six that we count leaves planting ahead in at least 27 countries; darker land has the largest effect of its own, leaving 30 with mapped and 27 with conservative growth. Measured as the $CO_2$ burden of the atmosphere over 100 years instead of the carbon held at year 30, the counts are 16 and 11 with the national average grid factor and 13 and 7 with the official one. A simple test reproduces most of the pattern: planting tends to lead where the net carbon stored per USD 1,000, in tonnes, exceeds about 23 times the emissions of the grid in tonnes per MWh (balanced accuracy 0.99 in countries left out of the fit).

Because the test only summarises our model, it can help to screen countries but cannot replace local evidence.

**Growth evidence.** The younger age of the research trials does not explain why they held less biomass. Under other evidence the count also moves: all dryland plots, most of them from cold regions, leave 10 or 6, the unadjusted curves 25 or 12, and satellite biomass of stands at least 22 years old 9 or 5. National inventories agree with the mapped curve in the median (1.05, 0.69 to 2.01) but scatter widely. With only the 14 sites that are independent of the plantation records, the ratios are 0.53 and 0.95 and the counts 10 and 9 (8 and 4 with official grid factors). With only the eight sites that hold plantation records they are 24 and 20, and without the series of dryland trials 19 and 20. Leaving out any single country leaves 10 to 13 with mapped growth and 13 to 16 with conservative growth; without the one stand whose source does not state irrigation the counts are 12 and 15. Trials and ordinary stands also differ in species, age and care, so selection of good stands is a possible explanation and not a demonstrated one.

**Darkening.** Land planted only in 2015 or later, on ground that had almost no trees in 2000, should not yet look dark if planting causes the darkening. It is darker by 0.006 (0.001 to 0.011) in 41 squares, a quarter of the main difference, so a small part of it may be older than the trees. Lowering the penalty by 20% leaves planting ahead in 15 or 18 countries, and raising it by 20% in 11 or 10 countries. The conversion of darkening to $CO_2$ was repeated in separate code, with the forcing of $CO_2$ as 5.35 times the logarithm of its concentration, the mass of the atmosphere, and the way up through the air taken as the square root of the clearness of the sky (ref. 6). The result is a median 0.97 times the penalty used (0.89 to 1.04).

**Lost stands and regrowth.** Four terms reduce the carbon of planting: whole plantings that fail, stands lost to climate-driven disturbance, stands lost at the rate observed nearby, and regrowth that would have happened anyway. Deaths of single trees are in the measured mass and are not deducted again. The observed rate (median 0.14% a year) may already hold some climate-driven loss (0.46% a year). The reference case takes the larger of the two (13 or 15 countries); their sum, used before version 1.8, leaves 11 or 14, the climate term alone 13 or 15, the observed rate alone 14 or 18, and the observed rate with no failure of whole plantings 15 or 19. Without any deduction for regrowth the counts are 13 and 15. If a fixed share of the land regrew as forest, the conservative count would stay at 15 up to a share of 10%, and be 13 at 15%, 11 at 20%, 10 at 25 to 30% and 7 at 50%; the mapped count would be 12 from a share of 5%. The conservative count is thus more sensitive than the mapped one, but in none of these cases does planting lead in more than 19 of the 38 countries.

**Climate limits.** Within the limits of 12 widely planted species, about 11% of the land that suits planting today (4 to 21% across eight climate models) would lie outside the limits of its best suited species by 2051 to 2070 under moderate warming, and 23% (6 to 43%) under strong warming (Extended Data Fig. 9b).

**Plans and budgets.** With budgets of 1% of GDP at market exchange rates, robust shares chosen on one kind of growth evidence and scored on the other lose up to 14%. A single fund that can move money between countries loses 5 to 31% if it buys only solar. Robust shares raise its result by 32% at most and by more than 5%, the limit that we had set in advance, in five of the eight versions; in the others the change is small. Without India, the better option per country loses 9 to 26% and robust shares 5 to 13%; for a fund, robust shares then gain up to 40% over solar. With GDP at purchasing power, all solar loses 5 to 17% and robust shares 2 to 5%. With USD 10 per person, all solar loses 20 to 45%, and with USD 1 billion for every country 24 to 55%. The better option per country, chosen with hindsight, loses at most 27% and 36% in these cases, and robust shares at most 17%. Limiting solar to half of present fossil power, or charging twice as much for solar beyond 30% of demand, changes the losses by less than two percentage points. In Afghanistan, Ethiopia, Kenya, Lesotho, Mali, Morocco, Paraguay, Somalia, Sudan, Tanzania, Tunisia and Zambia the robust shares hold no solar (Extended Data Fig. 7a). Planting on average land would warm the climate on net in 8 or 3 countries, and in 1 to 19 across the kinds of growth evidence. If land is treated as free, all solar loses 17 to 41%, the better option per country 11 to 24%, robust shares 2 to 6% and all planting 53 to 82%, and solar alone falls short by more than 20% in 18 to 25 countries. Choosing the better of solar and planting per country loses 5 to 16%, but only hindsight would allow it. Robust shares per country, chosen on seven versions of the evidence and scored in the eighth, lose 4 to 9%. Solar alone falls short by more than 20% in 11 to 22 countries, most in Kenya, Lesotho, Ethiopia, Paraguay and Zambia, where most power is already clean; robust shares fall short by more than 20% in 5 to 14. On 31 to 79% of the 11 million hectares of forest-capable dryland, depending on the evidence, planting would store more per dollar than solar would avoid (Extended Data Fig. 6). In 36 of the 38 countries with eligible land, tree growth is the input that needs to change least to change the answer. In South Africa, Mali and Chad the mix holds more trees than solar, because trees on the best land beat solar, and small grids in Mali and Chad can absorb little of it. In India, where solar leads clearly, planting is ahead on 42% of this land.

**Income and people.** The land values that we use are a median 5.6 times what grazing would earn; at grazing value the shares become 21% wages and 32% land. At the prices of traded wood, less transport, timber could repay more than its cost. Crediting only wood in this way is the case most favourable to trees, because traded wood is of better quality than most plantation wood and its price includes freight. Raising the discount rate for both options favours planting, because its upkeep and land costs come later: it leads in 14 or 18 countries at 5% and in 19 or 20 countries at 12%, an average cost of capital used for Africa. A billion dollars of planting covers land on which about 80,000 people live in the median country, or 54,000 when settlements are left out. The median income rank near this land is 0.50, and it is below average in eight countries (Ethiopia, Kenya, Lesotho, Mexico, Morocco, Pakistan, South Africa and Sudan) and above it in two (Extended Data Fig. 4c). Solar pays for itself in a median 70% of the draws. In the draws in which it does not, planting stores more per dollar of subsidy than solar avoids in 10 or 11 countries. Solar breaks even at a median price of USD 42 per MWh. Of the pledged area, 37 million hectares (33%) lie in countries where solar leads clearly. Timber cut every 15 years would still leave planting in need of a median subsidy of USD 37 or 24 for each tonne of $CO_2$ stored at year 30.

**Checks.** Credits lag behind growth and are cut by safety margins, so they may understate what stands; only three of these projects lie on land as dry as ours. Kenya, Niger, Nigeria and Sudan fall below 0.6, which may reflect limits of the grid or gaps in reporting, and Pakistan far above 1, probably because imported panels are missing from its capacity. The published average costs of new solar plants in Africa (USD 837 per kW) and India (USD 545) in 2025 (sources in the main reference list) lie inside our range; with the higher averages of 2024, planting would lead in 15 or 17 countries.

**Public money.** All shares use the solar cost and the grid of the year of commitment, unless stated otherwise (Supplementary Table 8). For commitments since 2015, 58% or 35% of planting and forestry money in the 38 countries went where solar would have cut more, and 54% with either curve for projects that name planting in their title; since 2020 the shares are 60% or 47%, and 72%

with either curve. The last figure rests on only USD 0.2 billion. At the solar costs of today, solar does more in the countries that received 61% or 52% of this money. Money marked with mitigation as an aim shows 68% or 39%, and with mitigation as the main aim 37% or 28%. Money marked mainly for adaptation, which solar cannot replace, is USD 0.23 billion. The possible gain is 45% or 46%, and 35% or 21% for commitments since 2020. If land is treated as free, planting would have led in 23 or 28 countries at the prices of 2009 and would lead in 21 or 20 at those of 2024, and all shares fall below half. By the rule that we had written before the values of land were compared, a statement that most of this money went where solar would do more would have needed a share above 50% with both curves under the map, the wealth accounts and grazing values. It reached this only with the wealth accounts, so the statement of version 1.0 was withdrawn and the range is given instead. In the 95 countries, 14% of the money marked for mitigation went where solar would have cut more, and the possible gain is 106%, almost all of it from solar money in countries where planting led (mapped growth). For the USD 0.4 billion whose main aim was marked as mitigation, the shares that went where solar would have done more are 37% or 28%. With the wealth accounts the shares for all money are 58% or 54%, with grazing values 55% or 48%.

**Limits.** Poor seed sources without a biomass equation could not be included, which favours trees. Crediting soil carbon moves the count to 16 or 19. For nine countries, the emissions displaced through trade are assumed. New solar could also serve people without electricity, a benefit that we do not count. Trees on farmland, whose growth and effect on crops are disputed, are left out of the main case; including them raises the shortfall of solar alone to 36 to 46%.

**Wider set of countries.** Of 132 countries examined, 15 have no forest-capable open land in the grid count or could not be mapped, and 22 lack at least 0.01 million hectares of land or one input (mapped growth, income or grid). Conservative growth, the albedo penalty, the carbon of regrowth, wages and solar output per MW are extrapolated from the 38 dry countries. Growth on wetter and cooler land comes from plantation records there. The classes of land in Extended Data Fig. 8a count a country once in each class where it has land, so they add up to more than 95. The two-number test reproduces the ranking of our own model and is a screening tool, not a validation against outcomes. The simpler count disagrees with the reference case in four dry countries with mapped growth (Yemen, Nigeria, Mali and Lesotho) and in eight with conservative growth (Zimbabwe, Tanzania, Somalia, Pakistan, Nigeria, Morocco, Burkina Faso and Benin), most of them close to an even chance. Both curves therefore missed our limit in this version, and the wider count is a preliminary screening only. With mapped growth, planting leads in 93 of the 95 countries before adjustments. After them it leads in 60, which hold 57% of the people and 28% of the fossil power; it leads in at least 90% of the draws in 34 countries, and solar in 10. Planting leads in 36 of the 43 countries whose power emits at most 0.4 t $CO_2$ per MWh, but in only 24 of the 52 with dirtier power. A logistic model on grid emissions and planted carbon alone reaches a balanced accuracy of 0.82 in regions left out (0.83 with conservative growth). With mapped growth, planting leads in 60 of the 95 countries: in 58 of 70 on wetter land in the tropics and subtropics, 31 of 57 on drylands and five of 19 poleward of 35° (Extended Data Fig. 8).

**Regrowth, land value and the maps behind them.** The share of open, plantable land of 2000 that gained trees by 2020 without planting, brought to 30 years, is a median 1.1% over the 38 countries (highest: Paraguay 6.1%, 4.5 to 7.9%) and 2.0% over the 95. Trees of 3 m and of 5 m give almost the same share, and the older map of forest gain from 2000 to 2012 shows less. This is the rate under present use of the land; land that is fenced and protected may recover faster, which our plans treat as assisted regeneration. The mapped value of land is a median USD 125 per ha a year, against USD 186 for pasture and USD 295 for cropland from the wealth accounts. The two sources rank countries differently (rank correlation 0.12 for pasture and 0.38 for cropland), so land value should be checked locally before any decision.

**Planting failure.** Of 262 seeded sites on dry land, 45 had no living seeded plant at the last visit (17%), but 43 of these lie among 189 sites of a single project in the United States. Without that project 2 of 73 sites failed. Counting each of the 43 projects once, with the share of its sites that failed, gives 3%. We had treated the sites as independent until version 1.1, which made the interval too narrow and the share too high for other places. With all sites taken as independent the counts are 12 and 15, against 13 and 15 in the reference case.

**Laser heights.** Planted stands at least 20 years old hold, over six countries, 0.67 times the mapped curve (0.29 to 1.54) and 0.62 times the conservative curve (0.42 to 0.73) at an age of 20 years. The result depends on how height is turned into biomass: a published equation gives 0.96 and 0.88, field plots in Togo 0.49 and 0.42, and planted stands in Australia 0.65 and 0.62. Countries differ widely, from about 0.15 in Paraguay upwards. Replacing the factor of the field sites by the laser factor leaves planting ahead in 10 countries with mapped and 5 with conservative growth (9 and 2 with the official grid factor), and with all seeding sites as independent in 10 and 5. The five countries with conservative growth are Eswatini, Ethiopia, Lesotho, Paraguay and Zambia.

**Rain limit.** We counted only land with at least 400 mm of rain a year. Two tests do not support this limit. Seeding failed at 18% of the sites under 400 mm and at 5% of those above it, but the difference (14 points, minus 4 to 19) is uncertain once projects are resampled. Planted trees that stand on land with 200 to 400 mm are not shorter but taller than those with 400 to 600 mm in the same country, by 41% (8 to 73%); these are trees that survived, many of them in Algeria and Morocco and perhaps on wetter spots or with irrigation. The limit is therefore an assumption. It matters little for the result. This test was run with the accounting of version 1.7 (10 or 11 countries at 400 mm) and was not repeated, because it needs the full land maps. We mapped the land again from 250 mm and repeated the count: planting leads in 10 or 13 countries with limits of 250 and 300 mm, in 11 or 10 with 500 mm (35 countries have such land) and in 12 or 11 with 600 mm (33 countries).

**Cost of planting.** The published cost model gives the cost of the same plantation project in four countries (USD 445 to 1,622 per hectare), which we read by income per head. The mapped cost is a median 1.49 times higher (1.37 to 1.65), and 34 of 36 countries lie within a factor of two, but the two rank countries only weakly alike (rank correlation 0.25). With mapped costs divided by 1.49 planting leads in 13 or 15 countries. Published rents for land were found for fewer than eight of our countries, so they were not tested.

**Income near the land.** On the map of GDP per head the median income rank near eligible land is 0.50 and on the African map of living conditions 0.51, over 20 countries with both. People near the land are poorer than their national average, with intervals below 0.50 on both maps, in Kenya, Lesotho and South Africa, and richer in Niger. The relative wealth map named in the Methods of earlier versions had not been used; this was an error of description and is corrected.

**Real planting projects.** Effects on the share of land with trees of 5 m in 2020, in percentage points, median project with 90% interval: 55 projects on wetter land 5.9 (5.0 to 11.9), eight on dry land 0.2 (−0.1 to 1.0), 22 in the countries of this study 1.6 (0.3 to 3.6), 44 that started by 2010 5.4 (4.4 to 23.5), 45 with official boundaries 6.4 (2.9 to 26.9). Without any adjustment the median is 5.3. The gain in height is 0.4 m in the median and 2.9 m in the mean project by the map, and 2.8 m in the median of the 12 projects with laser footprints, where the map gives 0.9 m at the same places. Of the open land inside the boundaries, a median 7% and a mean of 24% had trees of 3 m by 2020. The property that differs most after weighting is vegetation on the point in 18 projects, rain or aridity in 16, latitude or longitude in 15 and trees nearby in 14. The dry projects include sparse planting and the restoration of low thicket, which a map of tree height cannot show, so their result says that few tall trees appeared and not that nothing was restored. Single projects are not named here because boundaries, planting years and maps carry errors that matter for one project; the values are in the data package.

**Delivered share.** In planting and farm tree projects the mean share of the modelled carbon is 12% by satellite with either curve (60 projects), and 19% of mapped and 28% of conservative growth by laser (10 projects); means are higher than medians because a few projects did well. Three things lower these shares: land inside a boundary that was never planted, planting later than the start year, and low or open stands that are missed. One thing raises them: growth that began before the start. If the cost of land is not borne by the payer, the laser medians leave planting ahead in 21 or 22, 7, 6 or 1 and 7 or 6 countries under the four readings. The share at which a country changes sides is in Supplementary Table 12; in Ethiopia, Lesotho and Paraguay planting leads at almost any share, because solar has little left to replace there. In projects whose boundary is close to the eligible area the satellite shares are no higher (0.5 and 1%, 31 projects), so wide boundaries explain only part of the shortfall. Where trees of 3 m stood in 2020, their biomass was 0.20 times the mapped and 0.37 times the conservative expectation (42 projects), so late planting or slow growth matters as well.

**Land inside countries.** Planting is ahead with both curves on 96% of the forest-capable dryland in Kenya, 83% in Ethiopia and Zambia, 80% in Paraguay, 78% in Tanzania, 71% in Mexico, 57% in Zimbabwe, 42% in India, 35% in South Africa and 27% in Mali. Solar is ahead with both curves on 80% in South Sudan and Chad, 65% in Senegal and 63% in South Africa and Mali. Planting leads clearly on 13% of all this land and solar on 7%; on the rest neither reaches 90% of draws with both curves.

**Online tool.** How to use it: choose a country, read the answer, the share of draws and the plan, then change one assumption at a time and watch whether the lead changes. An assumption that changes the lead is worth measuring in that country. Examples: with free land planting leads in 21 or 22 countries, with growth as in dryland research trials in 6 or 3, and if 10% of the planned carbon arrives in 13 or 15 when only planted land is paid for and in 6 or 3 when all land is paid for and part is planted. The tool uses a compact form of the model, so medians differ by a few per cent; for Egypt it gives 16.3 Mt $CO_2$ per USD 1 billion of solar, against 15.7 Mt in the full model. The plans show stored results of the full model and do not follow the sliders. It does not cover places inside a country.

**Best trees against best power.** If all money goes either to the best mix of planting and assisted regrowth on the best zones, or to the best mix of solar and wind, with budgets of 1% of GDP and the same limits, trees lead in 10 to 21 of 38 countries over the eight versions of the evidence and in 16 in more than half of them: Benin, Burkina Faso, Chad, Eswatini, Ethiopia, Kenya, Lesotho, Mali, Paraguay, Senegal, Somalia, South Africa, Sudan, Tanzania, Zambia and Zimbabwe. They lead in all eight in seven of these. This is beside the 13 or 15 of the reference case, which compares average land; in small economies the limit on the grid also holds solar back.

**Trees on treated or desalinated water.** In 25 dry countries with treated wastewater, the median result is positive only in Ethiopia (0.4 Mt) and Kenya (0.1 Mt), and more likely than not to beat solar only in Ethiopia, where solar replaces clean power. Desalinated water gives a negative median in all 17 countries where it can be used. Cheaper water does not help while each hectare is negative: it only buys more hectares.

**Search for completed projects.** At most 15 searches and pages of public completion reports were allowed; 11 were used. The solar plants that qualified are in Mongolia (project P152343: 10 MW, more than 21 GWh a year in 2023 and 2024, USD 23.1 million for the solar component), Morocco (P131256: Noor Ouarzazate, 483 GWh, USD 1.96 billion) and the Maldives (P128268: 0.56 MW, about 0.6 to 0.8 GWh a year). Reports of tree projects give money and hectares but not measured carbon with total spending. Supplementary Table 13 shows what one fund reports about delivery.

#### Supplementary Note 4. Related work

Work that bears on the comparison but is not needed for a claim in the main text, grouped by question, so that readers can find the groups that have worked on each part. The entries were read as abstracts and not in full, and no number of this study rests on them. Papers cited in the main text are not repeated.

| Question | What this work covers | References | Relation to this study |
| --- | --- | --- | --- |
| Have trees and clean power been compared before? | Costs and carbon of afforestation against replacing fossil fuels, land lost to power plants, energy balance of a solar park and a forest, forests beside hybrid power plants, and effects of new forests on wind and sun | 7, 8, 9, 10, 11 | None compares the same money in trees and solar for dry land |
| Do real restoration and carbon projects deliver? | Restoration changes tree loss in the land around it, many reported planting sites have weak location data, and matched controls show that credits often overstate results | 12, 13, 14, 15, 16, 17, 18 | We compare gains inside project boundaries with what growth curves expect |
| How much carbon can land and forests store, and at what cost? | Global and national potentials and costs of planting, regrowth and other land measures; several stress food, land and policy limits | 19, 20, 21, 22, 23, 24, 25, 26, 27, 28, 29, 30, 31, 32, 33 | We compare the same money in both options and count costs outside carbon accounting |
| Where should forests be restored, and are pledges feasible? | Priority maps, feasibility of national pledges, the Great Green Wall as a source of livelihoods, and rules for good restoration | 34, 35, 36, 37, 38, 39, 40, 41 | Aims beyond climate are outside our measure |
| How do new forests change sunlight and heat? | Darkening can offset carbon gains, varies over short distances, and unfolds over decades | 42, 43, 44, 45, 46, 47 | We measured darkening on our own land classes |
| What limits trees in dry land? | Water use, survival, excessive reliance on planting, and larger estimates of dryland potential that include carbon in soil minerals | 48, 49, 50, 51, 52, 53, 54, 55, 56, 57, 58, 59, 60, 61, 62, 63, 64, 65 | Growth is held to field sites; carbon in soil minerals is not counted |
| How much do trees return without planting? | Potential and age of natural regrowth in the tropics, loss of regrown forest, and trees outside forests in drylands | 66, 67, 68, 69, 70, 71 | We measured the present rate on plantable dry land, not the potential |
| What do plantations and restoration do for people? | Systematic reviews of social and economic effects; for large plantations most reported effects on people nearby were negative, for restoration they were mixed | 72, 73 | We count people and jobs linked to the plans, not effects on their lives |
| How lasting are forest gains and credits? | Climate risks to stored carbon, warming effects on restored forest, subsidies that failed to add forest, and credits that overstate gains | 18, 74, 75, 76 | We count loss at observed and modelled rates |
| What does solar power offer, need and cost? | Potential, land needs, side effects, installed plants, cost of capital, and effects of very large solar fields on climate | 77, 78, 79, 80, 81, 82, 83 | We use reported costs and output, and test the cost of capital by the discount rate |

### Supplementary Note 5. Literature search and what it can miss

Question: has anyone compared trees and solar power for the same money in dry land, and which groups have measured the quantities on which this study rests? Fourteen questions were searched in December 2026: solar against forests, cost of carbon from planting, darkening, survival, growth, effect of projects, the Great Green Wall, solar in dry land, cost of cutting emissions, climate finance, water, jobs and health, loss of forest carbon, and social effects.

Saved searches of SciSpace and PubMed returned 1,478 entries with 1,131 different titles, which are listed in Supplementary Data 2; web searches were added by hand. On the wide topic of planting and climate, SciSpace gave 150 papers, PubMed 32, and 16 were in both. By capture and recapture this suggests about 292 papers in all, of which 57% were found. Large databases overlap more than chance would have it, so the true total is probably higher. We therefore do not claim to know every paper on the wide topic.

On the direct question, 24 titles name both trees or forest carbon and solar power, wind power or the replacement of fossil fuels; a few of them turned out to be on other subjects. Later searches with other words added mainly old studies on wood fuel. No paper compares the same money in trees and solar for dry land. The closest are in Supplementary Table 15. Books, reports outside databases and work in other languages may be missing.

| Year | Source | Titles found on the direct question |
| --- | --- | --- |
| 2026 | SciSpace | Enhancing climate mitigation: photovoltaic deployment as a complement to afforestation |
| 2026 | SciSpace | Contrasting Responses of Wind and Solar Energy Potential to Forestation-Induced Climate Feedbacks. |
| 2026 | SciSpace | Three-year energy balance comparison between a utility-scale photovoltaic park and a managed conifer forest and effects on air temperature |
| 2026 | SciSpace | Regional priorities in implementing forestation and wind energy as climate solutions in facing their trade-offs |
| 2026 | SciSpace | Feasibility Study, Design, and Installation of Solar PV Tree to Cover the Electricity Demand at Mangrove Park |
| 2023 | SciSpace | Revisiting the land use conflicts between forests and solar farms through energy efficiency |
| 2023 | SciSpace | Designing synergies between hybrid renewable energy systems and ecosystems developed by different afforestation approaches |
| 2023 | SciSpace | Afforesting arid land with renewable electricity and desalination to mitigate climate change |
| 2021 | SciSpace | Economic Analysis of Cedar Plantation Management and Mega-Solar Replacement |
| 2020 | SciSpace | Solar panels forest and its radiative forcing effect: preliminary results from the Arava Desert |
| 2018 | SciSpace | Coal with Carbon Capture and Sequestration is not as Land Use Efficient as Solar Photovoltaic Technology for Climate Neutral Electricity Production |
| 2017 | SciSpace | Renewable energy and carbon capture and sequestration for a reduced carbon energy plan: An optimization model |
| 2015 | SciSpace | Can renewable energies with learning-by-doing compete with forest sequestration to cost-effectively meet the EU carbon target for 2050? |
| 2013 | SciSpace | Should forests be used as uncertain carbon sinks or uncertain fossil fuel substitutes in the EU Roadmap to 2050 |
| 2010 | SciSpace | Environmental Impact Assessment for Development Projects Considering Carbon Sink and Sequestration(I) - Focused on a Solar Power Plant Development Project - |
| 2010 | SciSpace | Carbon storage versus fossil fuel substitution: a climate change mitigation option for two different land use categories based on short and long rotation forestry in India |
| 2004 | SciSpace | Trees for carbon sequestration or fossil fuel substitution: the issue of cost vs. carbon benefit |
| 1999 | SciSpace | Economics of fossil fuel substitution and wood product sinks when trees are planted to sequester carbon on agricultural lands in western Canada. |
| 1997 | SciSpace | Forests for Carbon Sequestration or Fossil Fuel Substitution? A Sensitivity Analysis |

| Year | Source | Titles found on the direct question |
| --- | --- | --- |
| 1994 | SciSpace | Trees and biomass energy: Carbon storage and/or fossil fuel substitution? |
| 1991 | SciSpace | Carbon Sequestration Versus Fossil Fuel Substitution: Alternative Roles for Biomass in Coping With Greenhouse Warming |
| not given | PubMed | Photovoltaic fields largely outperform afforestation efficiency in global climate change mitigation strategies |
| not given | SciSpace | Photovoltaic drives 100× carbon reduction and albedo-driven cooling exceeding forestation in climate mitigation |
| not given | SciSpace | Solar panels reduce $CO_2$ emissions more per acre than trees, and much more than corn ethanol |

#### Supplementary Note 6. One accounting for both options

**What changed.** Until version 1.7, equal accounting was a last step applied as a ratio to finished results. Since version 1.8 it is inside the model, so that every count, plan and test starts from it. The rules were written and hashed before the results were seen (PROTOCOL_stage16_M.md), and eight later changes are logged beside them. Solar pays for new inverters, for taking the plant down and for the land under its panels, and its panels darken land by the fall in reflected sunlight measured around 116 solar farms (0.016, standard deviation 0.009) in place of the stronger value that we had assumed. Whole plantings that fail are planted again in year 3 and 10 to 20% of seedlings are replaced. Stands are lost at the larger of the climate-driven rate and the rate observed nearby, in place of their sum. Solar jobs follow a survey of plants in India (3.45 to 18 job-years per MW over 30 years) in place of factors from a global model, which lowers them about eightfold. Every count is given with the national average grid factor and with an official factor. Notes and tables on earlier versions keep the counts of those versions.

**Counts.** Planting leads in 13 or 15 of 38 countries in the reference case and in 9 or 11 with official grid factors (Supplementary Table 18). The rule fixed in advance counts a country for planting if planting does more in over half of the draws. By expected value, planting leads in 16 or 22 countries (14 or 16 with official factors), because a few draws with strong growth give it much more; the mean of the draws is 12 or 15 Mt $CO_2e$ per USD 1 billion in the median country against 15 Mt for solar, and the median of the draws 8 Mt against 14 Mt. With costs discounted at 5 or 10%, planting leads in 14 or 18 or 17 or 19 countries (21 or 27 or 23 or 29 by expected value). We keep the rule that was fixed in advance and report the other beside it; a funder who is neutral to risk would read the counts by expected value.

**Three views of cost.** A donor who pays for neither the land under trees nor the land under panels would see planting lead in 21 or 22 countries (19 or 22 with official factors). An investor who keeps the value of land, credits the income from electricity and timber and discounts at 5% would see it lead in 3 (2). The three views are never mixed.

**Strongest cases and country cases.** In the case built for trees planting leads in 31 or 38 countries, in the case built for power in 2, and when inputs are moved against both options in 10 or 6 (7 or 2 with official factors). Measured by $CO_2$ kept out of the air over 100 years the counts are 16 or 11 (13 or 7). By the rules for country cases, two countries are robust for restoration (Ethiopia and Paraguay), none is robust for power, four need evidence first, nine lean to restoration and 23 lean to power (Supplementary Table 19). Paraguay passes the rule although planting leads there in fewer than half of the 144 combinations, which vary the growth evidence more widely than the strongest cases do; we report both and treat only Ethiopia as robust on both tests. In the reference case planting leads in countries with 25 or 27% of the people, 50 or 56% of the eligible land and 31 or 33% of the budgets of 1% of GDP.

**Additionality.** With all planting additional and 75, 48 or 25% of the solar power additional, planting leads in 15 or 17, 20 or 23 or 23 or 27 countries; with both options at 48%, in 13 or 15. In the median country where solar leads, solar keeps its lead as long as 10% (mapped) or 34% (conservative) of it is additional (17 or 35% with official factors). If private money drawn in by public money (USD 0.37 per public dollar in low-income countries and 1.06 elsewhere) is counted in full, planting leads in 10 or 7 countries; if public and private money are both 48% additional, in 13 or 15. The only measured anchor is wind power in India; we found none for dryland planting.

**Contribution of each factor.** From 33 or 34 countries with neither option adjusted to the reference case, the mean change over every order of adding the factors is, for mapped and conservative growth: darkening by forest −9.1 and −14.5 countries, value of land −7.1 and −9.6, growth in the field −6.8 and 1.6, loss of stands −1.7 and −2.6, failure and planting again −0.3 and −0.3, regrowth without planting −0.1 and −0.2, cleaner grids and the making of solar plants 4.4 and 5.6, and the other costs of solar 0.8 and 0.9.

**Value of evidence.** With all inputs drawn together, the cost of finance between 0 and 10% and the rule for loss drawn as well, planting has the higher expected value in 20 of the 38 countries. Measuring tree growth first is worth most in 25 countries, the value of land in three and the power replaced in three; in seven no single measurement would change the choice. Knowing every input would add a median 1.4 Mt $CO_2e$ per USD 1 billion, and choosing the wrong option loses a median 18 Mt.

**Wind, and a second calculation.** With the better of solar and wind the count is 12 or 14 (9 or 11 with official factors for solar). Correcting wind output by region, by country, at either end of the interval of the correction or not at all gives 12 or 14, 12 or 14, 13 or 14, 12 or 14, 13 or 15. The reference case was computed a second time with separate code, written by the same team from a description of the rules; how the two loss rates combine was made clear in it after a first comparison. It gives 12 or 15 countries with the national average factor and 9 or 10 with the official one; one country differs in a count, and the share of draws differs by at most 0.07 (independent_rebuild/TASK_stage16.md and rebuild_counts18.py in the package).

### Supplementary Figures

Supplementary Figures 1 to 4 support secondary questions on irrigated trees, electricity, health and land. They come from an earlier stage of the work, cover all 42 countries and do not enter the main result. Supplementary Figures 5 and 6 show the online tool, and Supplementary Figure 7 the wider count.

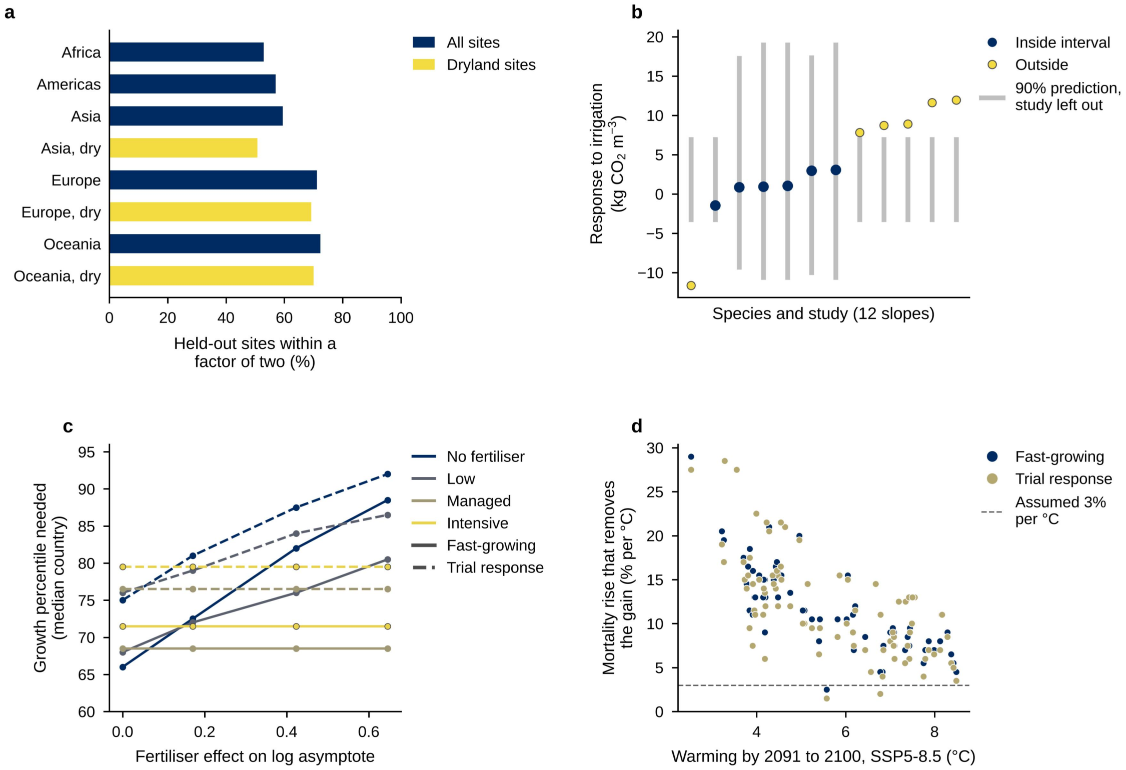



**Supplementary Figure 1 | Checks on irrigated growth.** **a**, Share of sites predicted within a factor of two when a whole region is left out. **b**, Response to irrigation of 12 species and study combinations against the 90% prediction made without that study. **c**, Growth percentile needed for irrigation with at least 10% of the need to pay as the assumed growth benefit of fertiliser varies; solid, fast-growing genera; dashed, trial response. **d**, Rise in mortality per degree of warming that would remove the gain from irrigating top-decile stands, two climate models under SSP5-8.5.

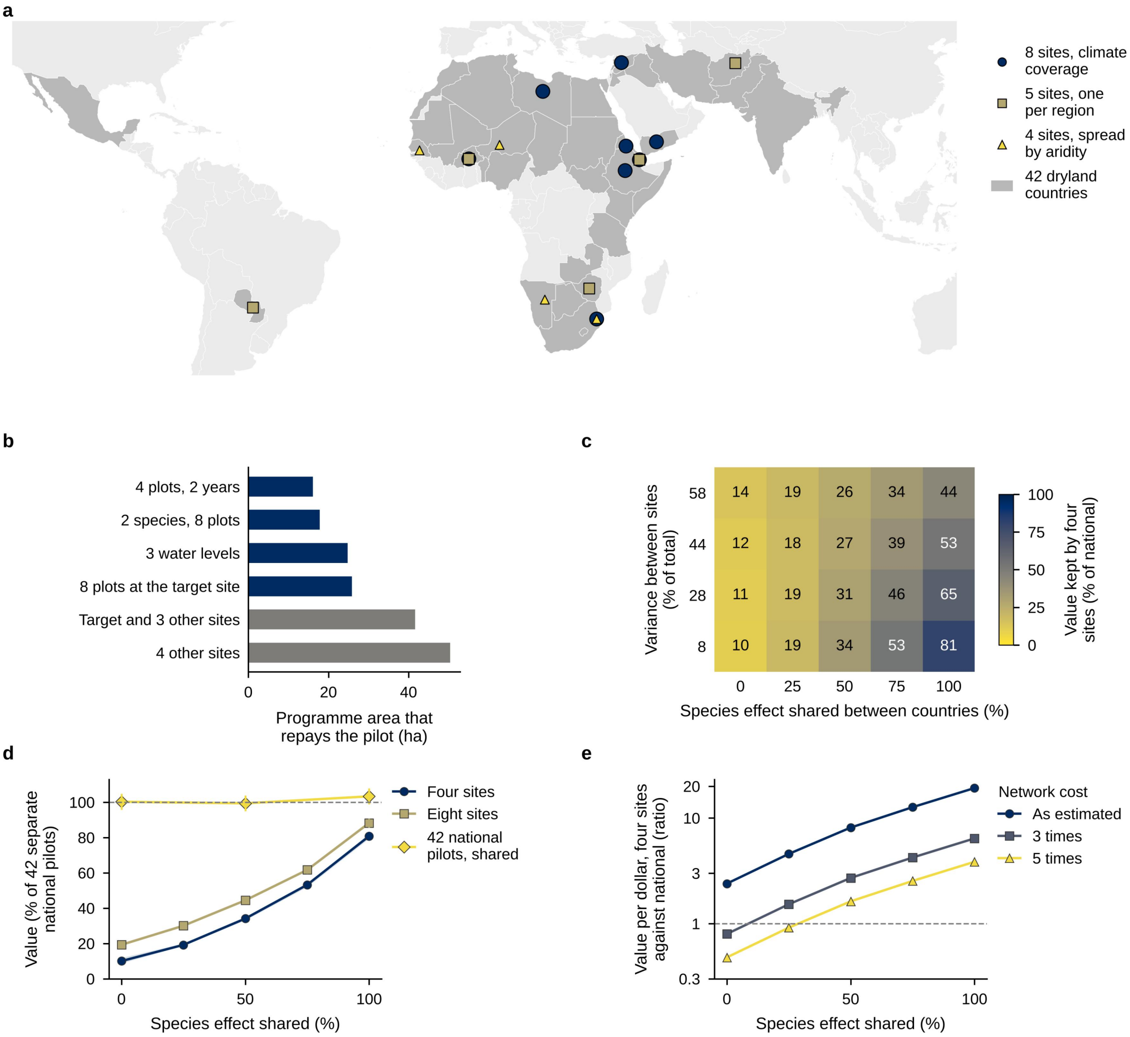


**Supplementary Figure 2 | Value of field pilots for irrigated trees.** **a**, Three example networks of pilot sites. **b**, Programme area at which each pilot design repays its cost against the same money in solar, for one country and a typical stand. **c**, Value kept by four random sites as a share of 42 separate national pilots, against the share of the species effect that countries have in common and the share of variance between sites. **d**, The same for four and eight sites and for national pilots that share their results. **e**, Value per dollar of a four-site network relative to national pilots at one, three and five times the estimated cost. Panels c to e use top-decile stands. Country outlines are from Natural Earth and imply no judgement on the status of any territory.

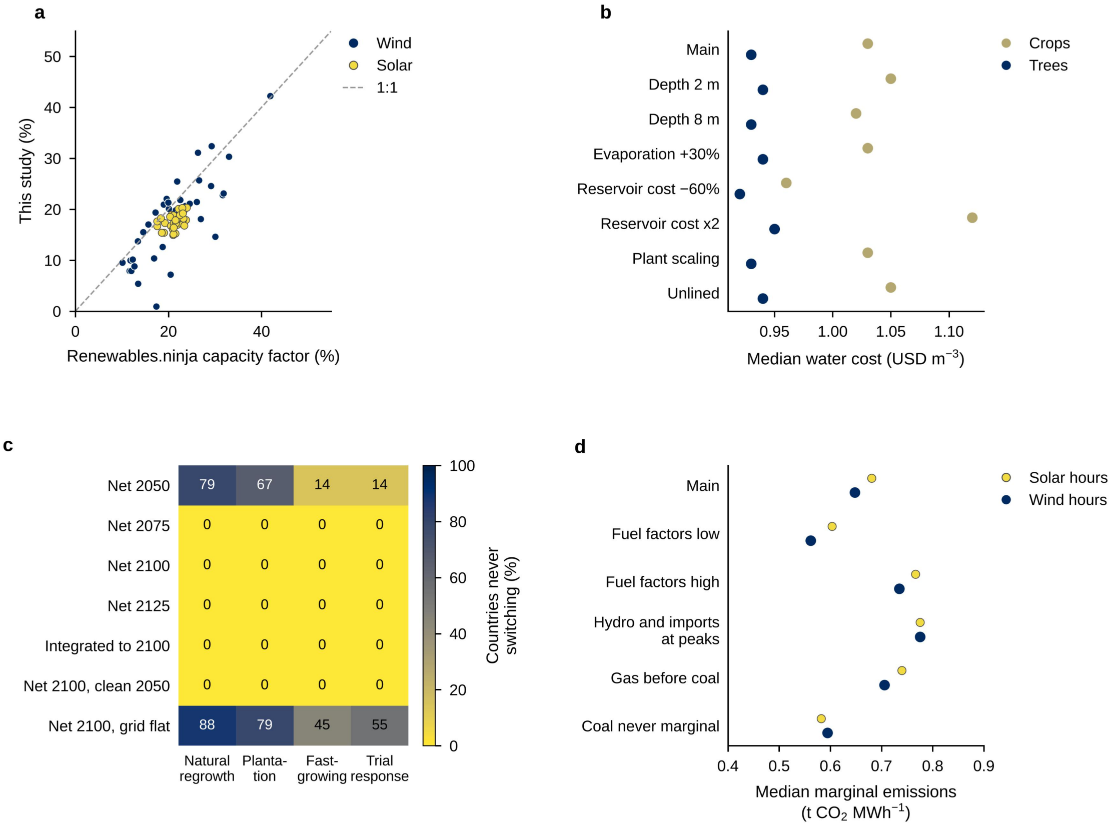


**Supplementary Figure 3 | Checks on electricity, water and timing.** **a**, National wind and solar capacity factors in this study against an independent set (refs 1 and 2). **b**, Median cost of delivered water under alternative reservoir assumptions. **c**, Share of 42 countries in which switching solar electricity from the grid to desalinated irrigation is never best, by climate objective and source of tree productivity. **d**, Median marginal emissions under alternative dispatch assumptions (ref. 3).

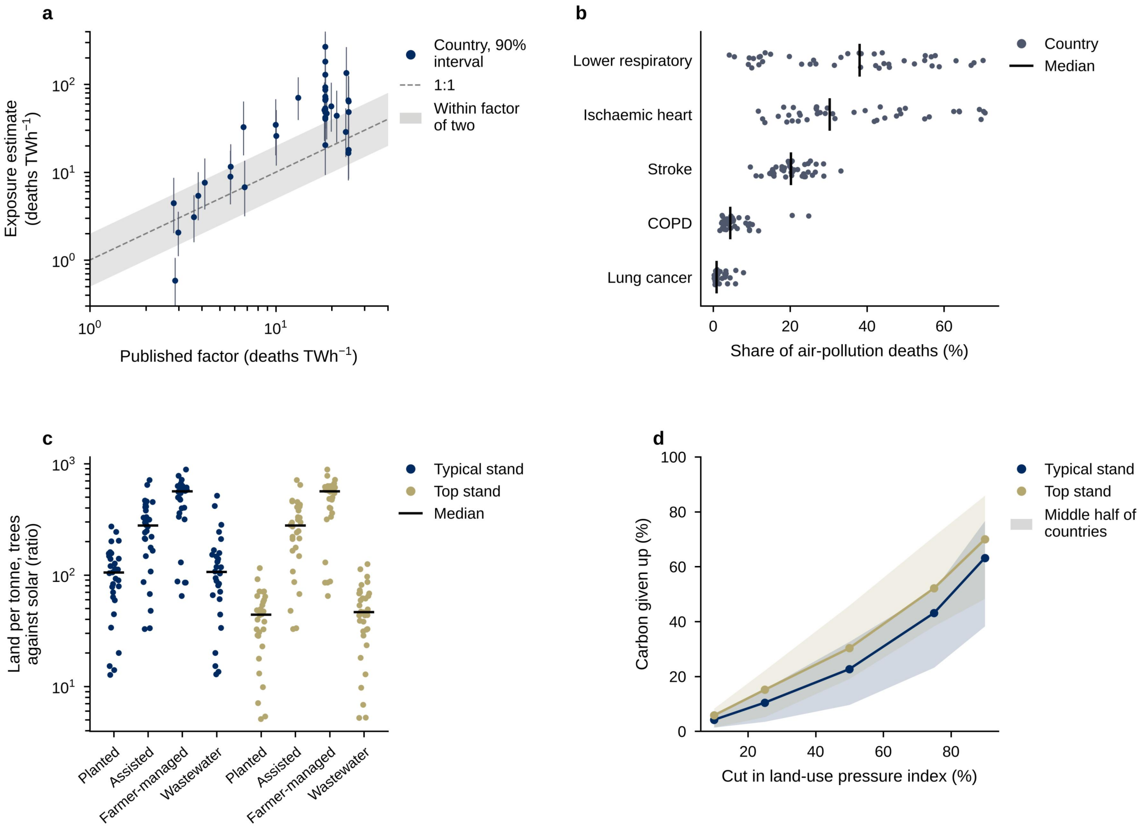


**Supplementary Figure 4 | Health and land. a**, Deaths per TWh of fossil power from our exposure estimate (90% interval) against published factors (ref. 4), 39 countries. **b**, Share of ambient air-pollution deaths by cause (ref. 5). **c**, Land needed per tonne of $CO_2$ relative to solar. **d**, Carbon given up to lower a national index of land-use pressure. The index reflects pressure and not measured biodiversity damage.

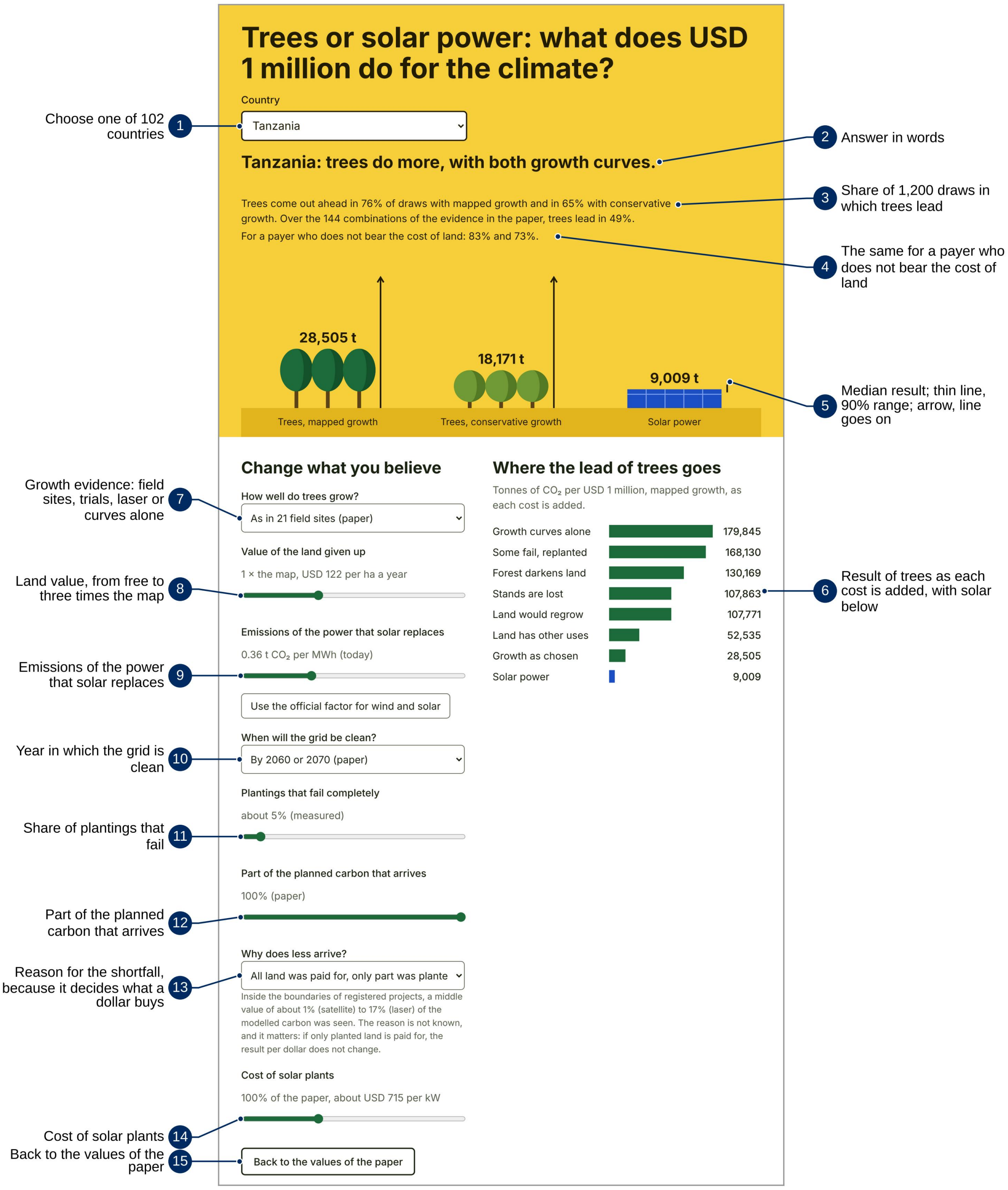



**Supplementary Figure 5 | The online tool, page for one country.** Screenshot for Tanzania with the starting values of the paper. 1, choice of country; 2, answer in words; 3, share of draws in which trees lead with each growth curve; 4, the same if the payer does not bear the cost of land; 5, median tonnes of $CO_2$ for USD 1 million over 30 years, with thin lines for the range that holds 90% of the draws and an arrow where the line goes on; 6, median result of trees with mapped growth as each cost is added, with solar below; 7 to 14, assumptions that the reader can change; 15, button that restores the values of the paper. The step chart starts from the growth curves alone and ends with the growth evidence chosen in 7. Medians differ slightly from the means in the main text.

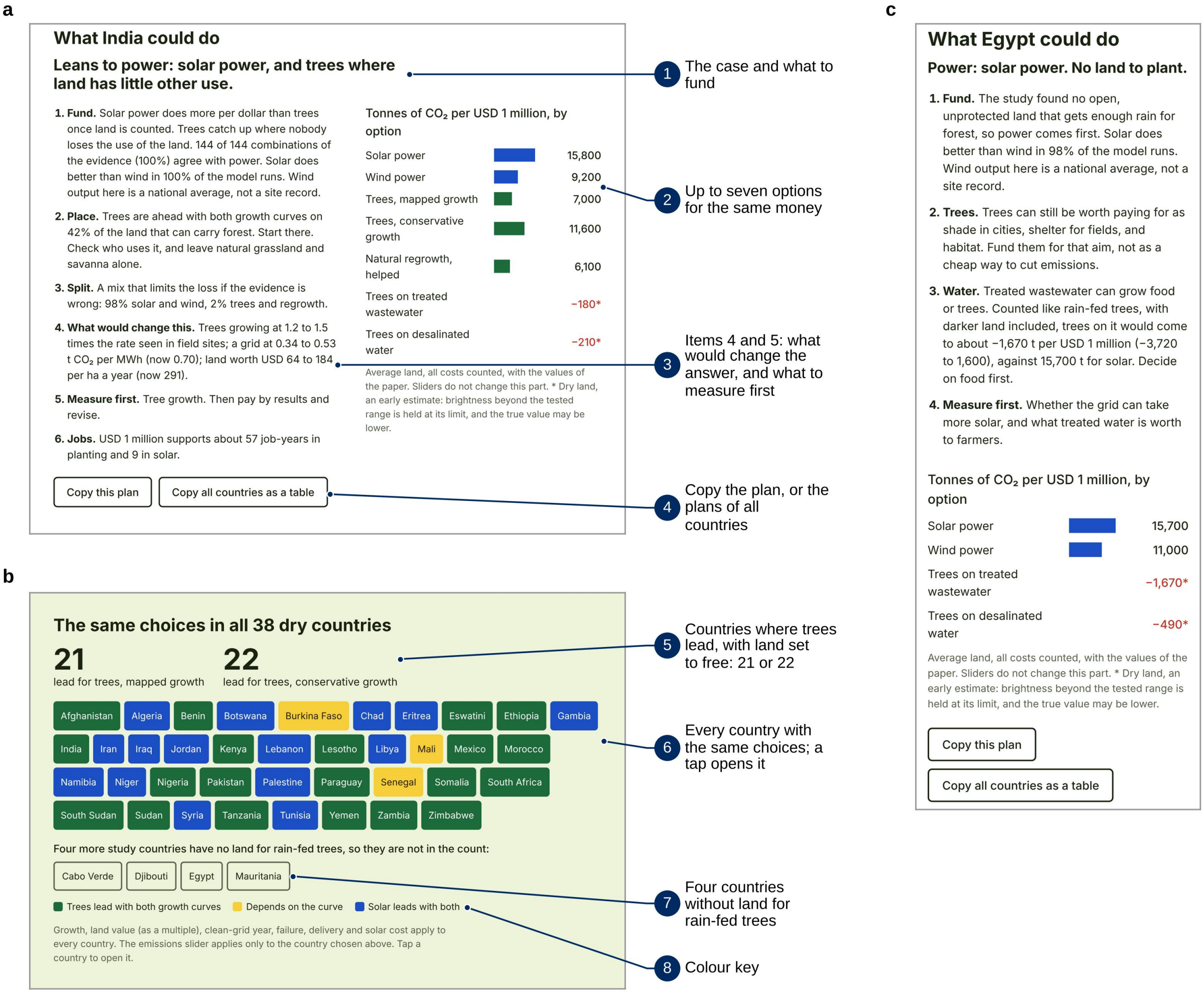



**Supplementary Figure 6 | The online tool, plans and all countries. a**, Plan for India: the case, what to fund, how many of the 144 combinations agree, how wind compares, where, which mix, what would change the answer, what to measure and the options compared. **b**, All countries after land has been set to free: planting leads in 21 or 22 of 38 countries. The four countries without eligible land are listed apart. **c**, Plan for Egypt on a phone, where no land is wet enough for rain-fed forest; trees on treated or desalinated water are counted like rain-fed trees. Every one of the 102 countries has such a page; for the 60 outside the main study the plan is shorter.

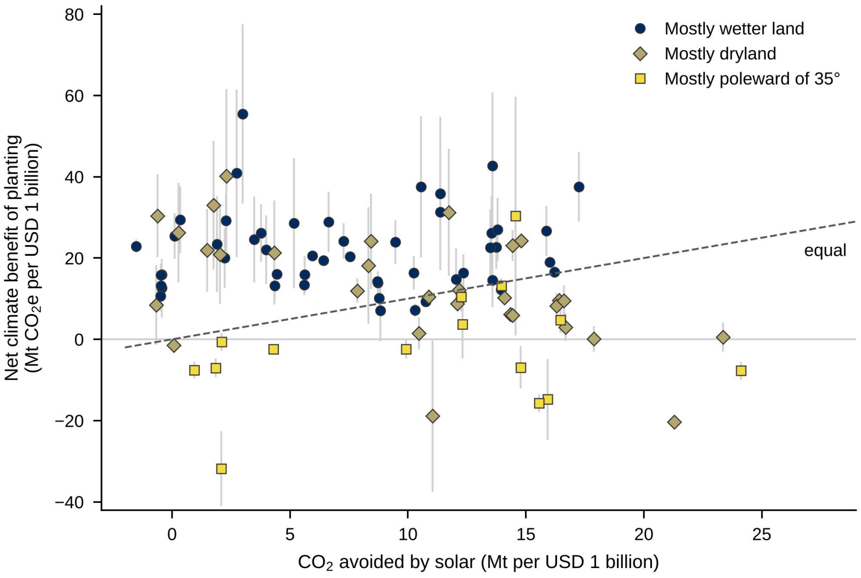


**Supplementary Figure 7 | Planting against solar in 95 low- and middle-income countries.** Net climate benefit of planting against $CO_2$ avoided by solar for the same USD 1 billion over 30 years, all forest-capable open land, medians. Points, countries, mean of the two sets of growth curves; grey lines, range between them; symbols, climate of most of the land; dashed line, equal results.

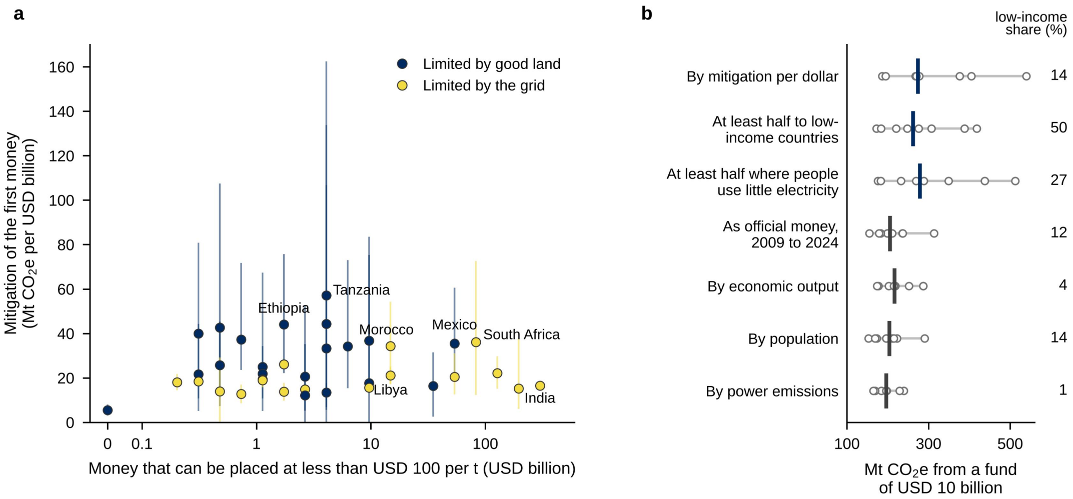


**Supplementary Figure 8 | The next money.** **a**, Mitigation of the first USD 100 million in each country against the money that can be placed at less than USD 100 per tonne; bars, 90% intervals; colour, what limits the room. **b**, Mitigation by a fund of USD 10 billion shared between countries in seven ways; points, eight versions of the evidence; lines, medians; numbers, share that goes to low-income countries.
